# Reconstructing and Augmenting Nanopore Traces

**DOI:** 10.64898/2026.12.17.774872

**Authors:** Dylan Charnock, Chalmers C. C. Chau, Paolo Actis, Christoph Wälti

## Abstract

Nanopore sensing produces large and complex ion-current time series, with their distinct components utilised across different scientific contexts. Supervised machine learning approaches require large and representative training datasets, as model performance depends strongly on the quantity and diversity of the available data. Acquiring such datasets experimentally is time-consuming, costly, and often challenging, while the adoption of megahertz sampling rates increases storage demands and the resulting recordings lack known component-level ground truth. To address these limitations, we develop a framework for reconstructing and augmenting complete nanopore traces through their constituent components. Across diverse experimental conditions, we demonstrate the operational invertibility of the composite fractional model through high-fidelity noise reconstructions, with independent stochastic realisations providing inherent augmentation, before using these reconstructions to isolate individual baseline contributions. We then show that event populations can be reconstructed using small numbers of representative shape vectors to the point of diminishing returns in reconstruction loss. Subsequent probabilistic modelling of scaling features enables realistic event augmentation, with the resulting populations preserving the characteristic event shapes and scaling-feature distributions of the original populations. Combining these components yields full-trace reconstructions and augmentations that exhibit high fidelity across multi-domain evaluations, while their compact representation reduces storage requirements by more than 99% in a conservative worst-case example. To facilitate adoption, we provide an open-source Python package implementing the generalised and validated pipeline. Overall, the complete framework enables the generation of realistic datasets derived from experimental traces, with known component-level ground truth and quantified fidelity to their source traces, directly supporting machine learning and signal processing applications.

## I. Introduction

Nanopore sensing has emerged as a powerful technology for the analysis of biomolecules with single-molecule sensitivity. While nanopores now enable routine nucleic acid sequencing using pocket-sized devices,^1^ their applications extend far beyond sequencing. The technology is increasingly being applied to protein analysis, identification, and sequencing,^2–6^ nanoparticle characterisation,^7–9^ DNA origami fingerprinting,^10,11^ glycan analysis,^12^ RNA modification detection,^13^ and the development of nanopore sensors for disease biomarkers and infectious agents.^14,15^

In a typical nanopore experiment, individual molecules translocate through a nanopore under the influence of an electric field, causing temporary modulations (events) in the ionic current. The magnitude and duration of these current modulations reflect the translocation dynamics of the analyte and are influenced by its physicochemical properties, including size, shape, and charge.^16,17^ Alongside advances in experimental protocols, there is growing interest in exploiting recent developments in data analytics to improve the detection, analysis, and classification of single-molecule events.^18,19^ For example, Misiunas et al. developed a convolutional neural network (CNN), QuipuNet, for the fully automated extraction and classification of events from nanopore time-series signals and demonstrated a fivefold increase in the number of useable events compared with the previous semi-automated method.^20^ Building on this work, Kipen and Jaldén improved the performance of QuipuNet by augmenting its training data using a stochastic interpolation method based on biased Brownian motion.^21^ In their approach, new positions for successive data points are generated by sampling shifts from a Gaussian distribution, simulating the influence of thermal noise on the translocation process and enabling the model to better capture experimental variability. However, this approach generates variations of existing event waveforms rather than explicitly modelling the distribution of event characteristics across a population. While effective for augmenting existing datasets, it does not directly provide a framework for independently generating event populations.

Another approach for improving model performance is transfer learning, in which a model is first trained on a related training dataset to establish meaningful parameterisation and feature representations before being fine-tuned on the target dataset. As with data augmentation, the effectiveness of transfer learning depends on the suitability of the source dataset, with transfer potentially improving or degrading model performance. Techniques such as Dynamic Time Warping (DTW) can be used to identify relevant source datasets by measuring time-series similarity through minimum-cost temporal alignment.^22,23^

Khan et al. presented a compelling application of transfer learning for nanopore sensing, achieving high classification accuracy when distinguishing between three classes of adeno-associated virus (AAV) vectors based on their genomic content.^24^ Their approach utilised three large-scale models pre-trained on the ImageNet dataset, with the final classification layers adapted for the target datasets. To facilitate training, nanopore current traces were transformed into images and used to train the modified layers. Despite the substantial differences between the source and target domains, this work demonstrated the effectiveness of transfer learning even with a relatively small dataset.

A related approach involves training models on simulated nanopore traces before applying them to experimental data. Dematties et al. achieved robust event detection by training their models exclusively on simulated nanopore traces designed to approximate experimental conditions.^25,26^ These simulations incorporated the solid-state nanopore noise model proposed by Wen et al., which describes physically motivated noise contributions under defined experimental conditions.^27^ However, the simulated datasets used by Dematties et al. rely on simplified representations of analyte translocation that may not fully capture the complex translocation dynamics and structural variability present in real datasets. Consequently, although these approaches are effective for event detection, the simulated datasets may be insufficient for classification tasks or applications requiring a more comprehensive representation of both noise characteristics and event structures.

Along similar lines, Ball et al. utilised a generative adversarial network (GAN) to simulate two-state ion channel data.^28^ Unlike Dematties et al., their approach does not rely on predefined system models or prior assumptions. Instead, a small set of manually annotated ion-channel recordings is used to train a network that progressively learns to generate realistic synthetic data. The network demonstrated strong performance in generating realistic data, as evidenced by statistical comparisons between real and simulated datasets, as well as similarities in their respective Uniform Manifold Approximation and Projection (UMAP) and t-distributed Stochastic Neighbour Embedding (t-SNE) representations. Furthermore, training a neural network using the GAN-generated data resulted in higher validation accuracy and lower validation loss. Nevertheless, this approach remains computationally demanding, requires manual annotation, and provides limited guidance regarding the amount of training necessary to achieve optimal performance. Moreover, despite generating realistic outputs, measurable differences between synthetic and experimental data persist. In nanopore sensing, where the principal noise contributions are well characterised,^29^ such discrepancies and the potential introduction of artefacts may reduce confidence in the generated datasets. Consequently, although deep-learning-based generative approaches have shown promise for relatively simple ion-channel data and nanopore sequencing signals,^30^ their applicability to more complex nanopore datasets remains uncertain.

Collectively, these studies demonstrate the widespread use of deep-learning methods for denoising, event detection, and classification in nanopore sensing.^18–20,25,26,31–34^ The performance of supervised approaches is strongly dependent on the size and diversity of the available training data,^35^ which are often difficult to obtain at the scales required for modern machine-learning applications. Although datasets can be augmented through transformations, the suitability of such transformations is highly data-dependent and requires assumptions regarding how signal properties may vary.^36^ Alternatively, transfer-learning approaches rely on the availability of training datasets, with performance limited by differences between the source and target domains.^22^

Here, we build upon our previously developed composite fractional model of nanopore noise^37^ to establish a framework for noise reconstruction and directly demonstrate the operational invertibility of the model. We then extend this generative framework to the probabilistic reconstruction and augmentation of nanopore events, modelling individual event populations while preserving both global and local event characteristics. We demonstrate that large collections of noisy event signals can be reduced to a compact, interpretable set of representative vectors while retaining the dominant structure of each population. Probabilistic scaling subsequently enables realistic event augmentation while preserving both event identity and stochastic variability. Finally, we demonstrate that complete nanopore ion-current traces can be synthesised by integrating the reconstructed noise and event components within an end-to-end framework, with the resulting reconstructions and augmentations validated across multiple complementary domains.

## II. Principles and Design

The nanopore traces analysed in this study comprise twelve previously described recordings collected under diverse experimental conditions and by multiple independent groups (SI Sec. I A).^37^ These conditions include variations in amplifier, pore type, electrolyte, analyte, and applied voltage (Table SI). All twelve traces are used for noise reconstruction, while the ten containing events are additionally used for event reconstruction, augmentation, and full-trace synthesis.

The framework (Fig. 1) begins with noise reconstruction, in which composite fractional models are fitted to a comprehensive set of events-removed traces and the resulting parameters are used to generate noise (Sec. III A). The composite fractional model describes nanopore noise as a superposition of fractional regimes, including fractional Gaussian noise (fGn) and fractional Brownian motion (fBm), as detailed in our previous work and the foundational literature.^37–39^ Noise reconstruction serves two complementary purposes. By assessing whether reconstructed noise profiles recover the statistical properties of the original traces, the procedure provides direct validation of the model and evaluates its operational invertibility. Beyond validation, reconstruction enables robust characterisation and synthesis, where each generated profile represents an independent stochastic realisation of the fitted model and therefore inherently provides noise augmentation. More broadly, these realisations necessarily provide the noise component required for full-trace reconstruction and augmentation.

**Fig. 1.**
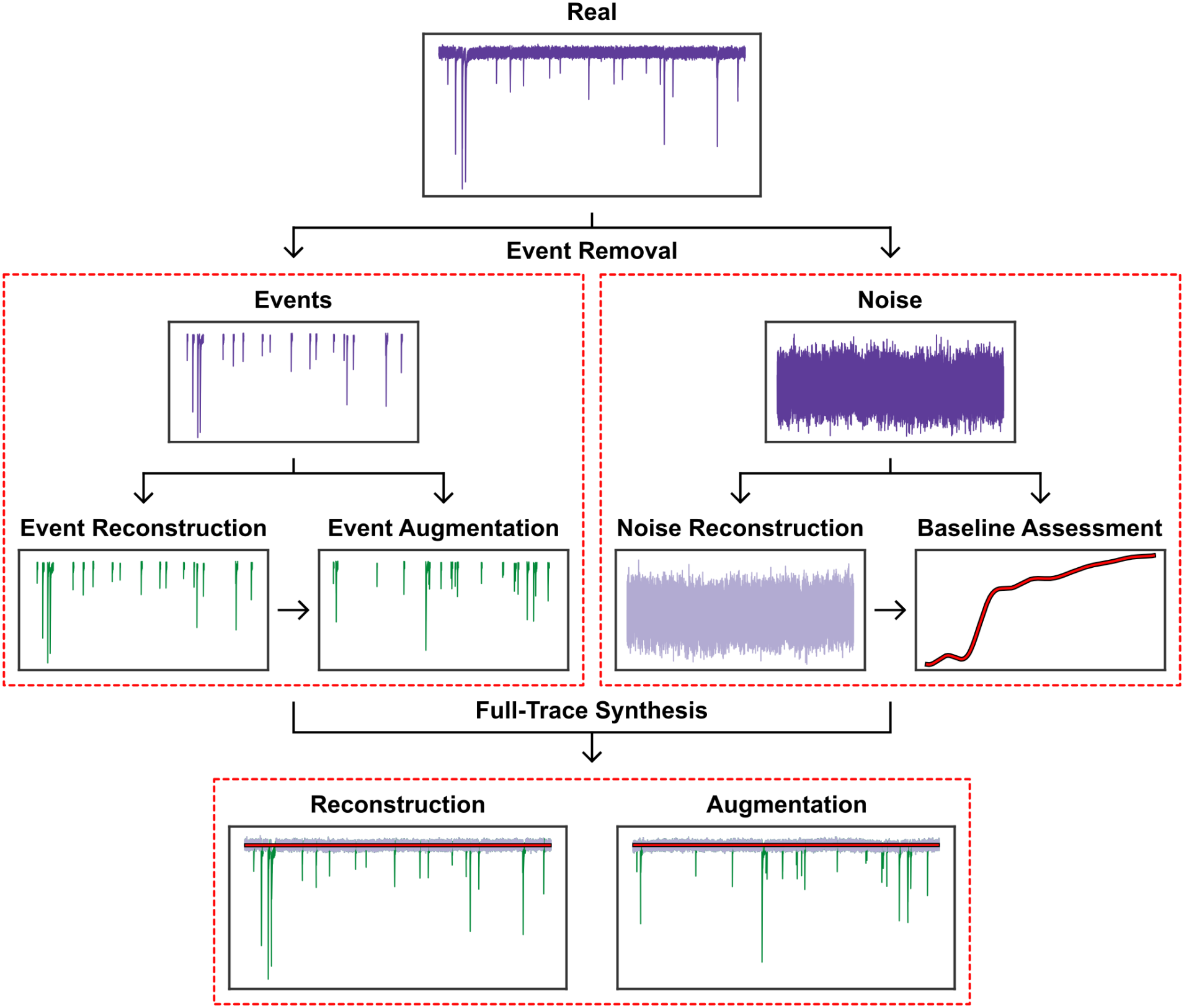
Overview of the reconstruction and augmentation pipeline. The red dashed boxes show the event reconstruction and augmentation, noise reconstruction and baseline assessment, and full-trace synthesis stages. The noise and baseline components are displayed using independently adjusted scales to illustrate their characteristic behaviour.

**Fig. 2.**
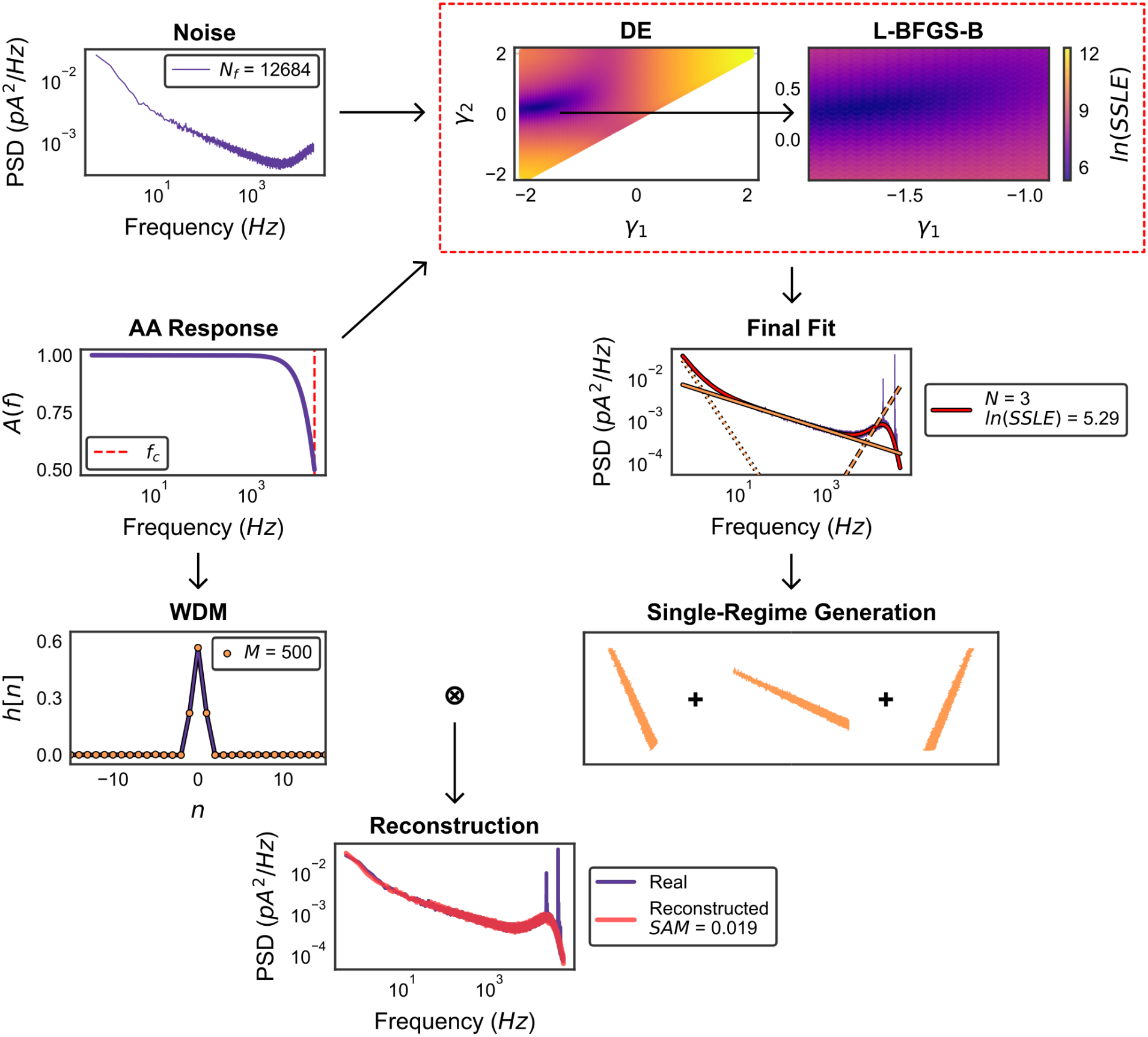
Overview of the noise reconstruction pipeline. The first panel shows the truncated noise power spectral density (PSD) after unique log-subsampling, with *N_f_* denoting the number of retained frequency components. The squared magnitude of the transfer function of the anti-aliasing (AA) filter and the resulting finite impulse response (FIR) filter approximation obtained using the window design method (WDM) are shown below, with *M* denoting the FIR filter order. The red dashed box illustrates the two-stage fitting procedure for two regimes, with the sum of squared logarithmic error (SSLE) loss landscapes shown with respect to the constrained spectral exponents for both Differential Evolution (DE) and limited-memory Broyden–Fletcher–Goldfarb–Shanno with bounds (L-BFGS-B). A representative final three-regime (*N* = 3) fit and subsequent single-regime generation of each fitted regime are shown below, with the red line corresponding to the optimised composite fit and the orange lines to the individual regimes. The final panel shows the reconstructed noise following summation of the generated regimes and convolution with the FIR filter, alongside the Spectral Angle Mapper (SAM) used to select the optimal regime count.

Following noise reconstruction, the residual baseline contributions are assessed using an iterative cubic spline fitting procedure, with the resulting estimates combined with the corresponding reconstructed noise profiles (Sec. III A 5; SI Sec. I D). In previous work, we noted that an equivalent 1 Hz detrending was adequate to restore the stochastic properties of each trace.^37^ Here, the baseline assessment determines whether explicit baseline modelling is necessary for full-trace reconstruction and augmentation.

To complete the full-trace reconstruction framework, event populations are reconstructed using a finite set of representative vectors obtained through shape-based latent-space clustering and reconstruction loss optimisation (Sec. III B). This approach is based on the hypothesis that event vector shape primarily reflects analyte identity, while variations in amplitude, area, and duration arise from stochasticity in transport and interaction. Under this hypothesis, a uniform analyte undergoing a single mode of translocation would produce a single dominant event shape, while alternative orientations, conformations, or pore interactions introduce additional shapes.^40,41^ Given finite experimental resolution and signal-to-noise ratio (SNR), we propose that these behaviours can be represented by a finite set of representative vectors. Reconstruction fidelity can therefore be used to determine the number of vectors required to capture the dominant structures of each event population. During reconstruction, the original event area and duration are used to scale the corresponding representative vectors, with these quantities defining the scaling features.

Building on event reconstruction, we extend the representative vector framework to event augmentation, providing the final component required for full-trace augmentation. This involves sampling the fitted latent-space model to determine representative vector assignments, alongside probabilistic modelling of the joint distributions of scaling features at both the population and cluster levels (Sec. III C). New scaling features are sampled from the fitted densities and applied to the representative vectors, enabling the generation of events that preserve both analyte identity and stochastic variability.

Finally, the individual components are combined to generate reconstructed and augmented nanopore traces (Sec. III D), establishing the complete generative framework. Noise reconstruction is evaluated across the same complementary statistical domains used to characterise nanopore noise and establish the composite fractional model in our previous work (SI Sec. I C).^37^ Event reconstruction and augmentation are each evaluated through assessments of their individual methodological components, together with combined measures of fidelity applied to the resulting event populations (SI Secs. I H and I J). Full-trace reconstruction and augmentation are then evaluated independently across multiple complementary domains (SI Sec. I K). This integrated assessment determines whether the resulting traces preserve the characteristic properties of the original traces, which cannot be demonstrated through individual component evaluations alone.

## III. Results and Discussion

### III A. Reconstructing Noise

We first establish a method for fitting composite fractional noise models with an optimised number of regimes, together with a procedure for generative synthesis.

#### III A 1. Single-Regime Generation

As a foundation for the multi-regime fitting approach, a method is established for generating single-regime noise profiles representing fractional Gaussian noise (fGn), fractional Brownian motion (fBm), and differentiated fractional Gaussian noise (dfGn). Although no overdifferenced regimes were identified in the previous analyses,^37^ generating dfGn (*α* ∈ [−0.5, 0)) is necessary due to the application of the anti-aliasing filter modifying the observed exponent.

Three candidates for single-regime generation were evaluated. The Davies-Harte method^42^ exhibited numerical instability at very long regime lengths, while Hosking’s method^43^ was both computationally and memory-intensive.^44^ Consequently, a spectral synthesis method was adopted due to its numerical stability, efficiency and compatibility with the multi-regime fitting approach.^45^

Each type of noise is generated based on the scaling exponent *α*, the spectral numerator *c*, and the desired regime length. Stationary fGn is first synthesised in the frequency domain and serves as the fundamental process from which both dfGn and fBm are derived via time-domain differentiation and integration, respectively.^38^ These transformations are necessary as direct spectral shaping does not yield the correct time-domain structure for fBm.^44^ Accordingly, the scaling exponent *α* is mapped to the corresponding fGn Hurst exponent *H*, from which the desired process is obtained through the appropriate time-domain transformation:

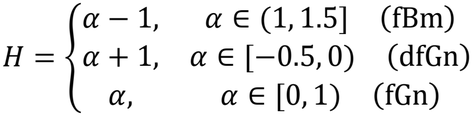

To improve computational efficiency and low-frequency accuracy, the generation length is extended to the next power of two and the discrete Fourier transform (DFT) frequency bins *f* are computed with spacing determined by the sampling rate. In the frequency domain, complex-valued white Gaussian noise is generated *Ŵ*(*f*) ∼ CN(0,2) and spectral shaping is applied to produce the target process *X̂*(*f*) via:

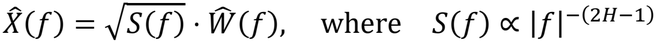

For dfGn and fBm, the time-domain signal is first obtained using the inverse fast Fourier transform (IFFT). The appropriate transformation is then applied to obtain the desired noise type, where dfGn is computed as the first difference:

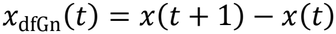

and fBm is computed as the cumulative sum:

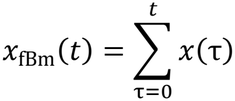

The resulting signal is subsequently transformed back into the frequency domain using the FFT.

The final noise variance is scaled in the frequency domain by comparing the numerically integrated power spectrum to its theoretical expectation. The resulting ratio determines a normalisation factor that ensures the synthesised noise regime has the correct total variance corresponding to the spectral numerator *c*. Finally, the IFFT (ℱ^−1^) is applied and the real component retained to obtain the synthesised noise regime:

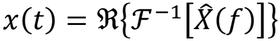

The regime is then truncated to the desired length. Figures illustrating the transformation between fGn and dfGn or fBm in both the frequency and time domains are provided in Figs. S3 and S4.

#### III A 2. Multi-Regime Fitting

The multi-regime fitting approach is a non-fixed parameter method for estimating *N* regimes. While previous work utilised Detrended Fluctuation Analysis (DFA)^46^ for low and mid-frequency analyses,^37^ it is computationally infeasible and prone to numerical errors when capturing small-scale structure. Consequently, PSD fitting was adopted due to the lower computational cost of PSD estimation.

First, events must be sliced out of the trace. Although the two-pass method is used here (SI Sec. I A), canonical extraction methods are feasible. Residual events are partially mitigated by event sparsity and Welch averaging, reducing the requirement for exact event removal. The PSD is calculated using Welch’s method,^47^ with 50% overlap and a Hann window function. Guided by the relationship between autocorrelation and spectral estimation,^48^ the window size is set at twice the lag at which the autocorrelation function (ACF) drops and remains below 0.1.

In parallel, the squared magnitude of the transfer function of the AA filter, *A*(*f*) = |*H*(*f*)|^2^, is approximated for use in the composite model and post-generation. The filter type, order, and cutoff frequency are determined by the acquisition system configuration and should therefore be available. Where these are unavailable, they can be estimated from the PSD. Incorporating the AA filter response into the composite model is necessary for reliable convergence of the fitting procedure, while applying it to the generated noise is essential for reproducing high-frequency structure which inherently impacts all event scales.

To improve large-scale fidelity, PSD components are transformed from linear to logarithmic frequency spacing using unique log-subsampling. This reduces the high-frequency density and computational cost, while improving low-frequency fitting through an approximately inverse-frequency weighting of the objective function, without over-biasing the large-scale regime. Similarly, frequencies above twice the AA filter cutoff or the Nyquist frequency, whichever is lower, are discarded. This retains high-frequency content for fitting the small-scale regimes whilst accounting for the AA filter and reducing computational cost.

In order to deal with the nonlinear parameterisation, all fitting parameters are constrained. Each individual regime consists of two parameters, the spectral numerator, *c_i_*, and the spectral exponent, γ*_i_*. The exponents are constrained to γ*_i_* ∈ [−2, 2], spanning α ∈ [−0.5, 1.5], from capacitive noise to Brownian motion. For each *c_i_*, the upper bound is set to the maximum observed spectral density multiplied by the lowest frequency raised to the most positive exponent; the lower bound is set to the minimum spectral density multiplied by the highest frequency raised to the most negative exponent. Both are then expanded by two orders of magnitude to allow sufficient exploration of the parameter space:

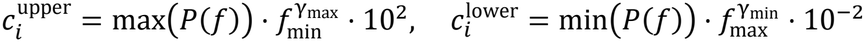

Due to the expected magnitude of the spectral numerator, the parameter and its bounds are log-transformed and fitting proceeds in log-space to ensure numerical stability, *θ_i_* = log(*c_i_*), with the parameter inverse transformed in the objective function.

The composite model for *N* noise regimes is parameterised by *c_i_* and *γ_i_* as:

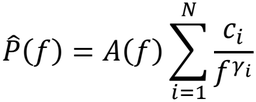

The SSLE loss function is then used to quantify agreement with the observed PSD:

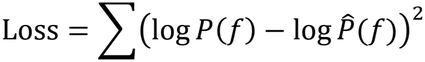

which is consistent with log density. This ensures fitting is balanced across the spectrum without overweighting the high-magnitude large-scale regime.

Fitting proceeds in two stages. DE (rand-to-best/1/bin)^49^ is first applied for global search, which effectively navigates the multimodal loss landscape with many local minima, as confirmed through preliminary grid-search fitting (Figs. S5 and S6). Parameters include a maximum of 2000 iterations, a population size of 50(2*N*)^2^, and a mutation range of (0.7, 1.2). The DE result is then refined locally using L-BFGS-B,^50^ under the same parameter constraints and a maximum of 10,000 iterations. This two-stage procedure enables robust exploration followed by precise convergence.

Although SSLE is used as the loss function, the optimal regime count *N* is selected post-generation using SAM.^51^ The optimised SSLE monotonically decreases with *N*, while post-generation SAM does not, ensuring retention of only the optimal regime count consistent with the noise profile.

#### III A 3. Multi-Regime Generation

Subsequent to multi-regime fitting, the spectral numerators are inverse log transformed and the spectral exponents converted to *α_i_* (*γ_i_* = 2*α_i_* − 1), before each regime is generated using the single-regime method (Sec. III A 1). The previously deduced AA transfer function, *H*(*f*), is accurately approximated as an FIR filter using the window design method. Given the relative computational simplicity, a high-order filter can be selected to precisely replicate the analogue filter’s magnitude response (Fig. S7). Finally, the regimes are summed together before the total summation is filtered using the deduced FIR filter with delay compensation to produce the reconstructed noise profile.

#### III A 4. Evaluation of Reconstructed Noise

Having established the fitting and generation procedure, we next evaluate whether the reconstructed noise profiles reproduce the distributional, dependence, fractality, and time-domain properties of the original trace set (SI Secs. I A and I C). Complete reconstruction fidelity results are provided in SI Sec. II D 1, while computational performance is detailed in SI Sec. II D 2.

Comparison of the noise PSDs with the overlaid fitting results showed close correspondence across all traces (Fig. S8). As expected, minor divergences were observed at very low frequencies in some cases due to the limited number of available components, baseline contributions, and disruption of large-scale structure from event removal. Additional fitting biases resulted from the presence of residual events, asymptotic event tails, and line-frequency interference. These effects were most prominent for the AAV9 trace, which demonstrated excellent mid-scale and small-scale agreement but misalignment of the large-scale regime, the Ribosome trace, which contained more than 4000 event-removal locations, and the No Analyte (PEG) trace. Importantly, fitting quality at and beyond the event scales showed minimal divergence, including the anti-aliasing filter portions of each PSD. Moreover, single-regime and multi-regime generation accurately reproduced the fitted spectra in all cases in terms of both power and shape (Fig. S9).

Overall, five traces required two regimes, four traces required three, and the remaining five required four (Fig. S15). In some of the two-regime cases, notably the 3 kbp and Ribosome traces, three regimes provided closer agreement at small scales. Despite this, the improved small-scale alignments were accompanied by increased biases in the large-scale regimes, as their relative influence at small scales was reduced, resulting in worse agreement across other comparative measures.

Across the dominant regimes identified over the analysed scales (Fig. 3(b)), seven traces displayed three regimes, while seven displayed two. Often, additional regimes were required to align reconstructed noise properties that had minimal impact on the spectral fit, which was particularly evident in the 7 kbp (Truncated) results (Fig. S8). Dominant large-scale exponents and associated crossovers were similar to those determined through DFA in our previous work.^37^ However, consistently higher exponents were required to reproduce the observed behaviour due to the influence of smaller-scale regimes, particularly at crossover regions. This is expected as the present decomposition estimates the exponents of the individual model components rather than the effective exponents observed across overlapping regimes. Notably, the β-Galactosidase, Nanostar, and No Analyte (PEG) traces required high-exponent fBm regimes, although these did not become dominant until frequencies below 1 Hz.

**Fig. 3.**
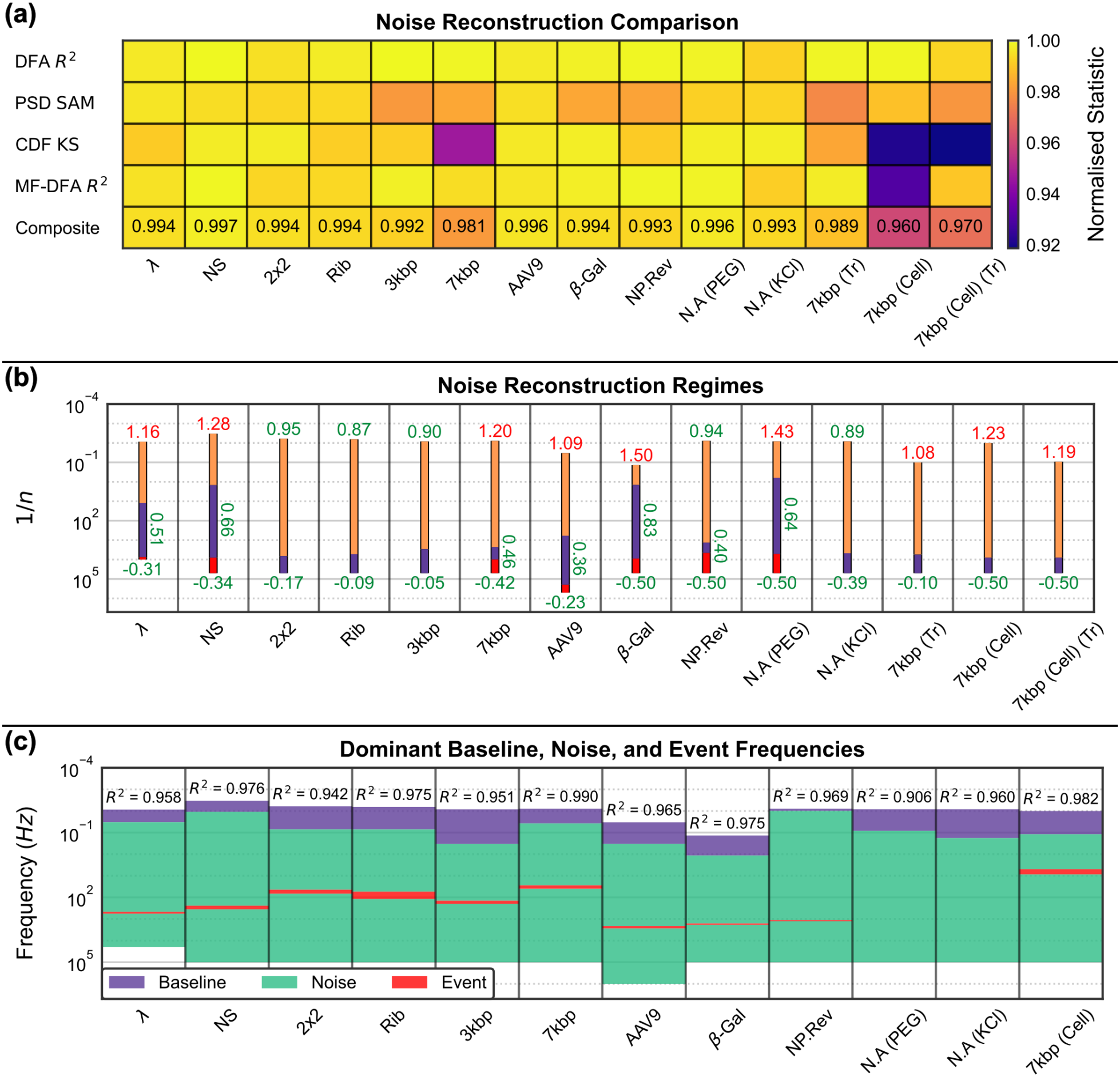
Summary of noise reconstruction performance. (a) Normalised reconstruction statistics for DFA, PSD, cumulative distribution function (CDF), and Multifractal Detrended Fluctuation Analysis (MF-DFA) comparisons between the real and reconstructed noise profiles, quantified using *R*^2^, SAM, Kolmogorov-Smirnov (KS) statistic, and *R*^2^, respectively. The composite statistic summarises agreement across the four measures. (b) Dominant frequency ranges of the fitted fractional noise regimes for each trace. Coloured bars indicate the frequency support over which each regime is dominant, with the corresponding DFA-equivalent *α* exponents annotated in green for stationary regimes and red for non-stationary regimes. (c) Dominant frequency support of the baseline, noise, and event components for each full-length trace. Baseline support was determined using the iterative baseline assessment, while event support was estimated from the extracted event-duration distribution. The *R*^2^ values indicate the maximal baseline optimisation agreement obtained for each trace. Abbreviations: Nanostar – NS; Ribosome – Rib; β-Galactosidase – β-Gal; 30 nm AgNP (Reverse) – NP.Rev; No Analyte (PEG) – N.A (PEG); No Analyte (KCl) – N.A (KCl); 7 kbp (Truncated) – 7kbp (Tr); 7 kbp (Cell) (Truncated) – 7kbp (Cell) (Tr).

Reflecting the influence of the AA filter, the dominant small-scale fitted exponents differed substantially from those identified previously, representing strongly anti-persistent behaviour often approaching capacitive or dielectric loss type scaling.^29^ Altogether, only the λ trace required an effectively uncorrelated regime (*α* = 0.51), while many others required moderately anti-persistent or persistent regimes to align the small- and large-scale crossover regions, including the aforementioned three-regime fits of both the Ribosome and 3 kbp traces.

CDF comparisons between the real and reconstructed noise profiles showed that 10/14 traces yielded low KS^52^ values (≤ 0.01) and Earth Mover’s Distance (EMD)^53^ (≤ 0.09 pA), with tight visual alignment between the empirical and reconstructed curves (Fig. 3(a); Fig. S10). The only notable divergences were the 7 kbp (0.054, 1.00 pA), its truncated variant (0.017, 0.23 pA), the 7 kbp (Cell) (0.079, 7.56 pA), and its truncated variant (0.081, 7.63 pA). These traces exhibited varying degrees of positive skew relative to the reconstruction, in line with previous findings on the distributional effects of conductive structural breaks.^37^ Interestingly, the lack of divergences associated with asymptotic event tails highlighted their separability through the close alignment observed over the evaluated amplitude supports.

Quantitative comparison of the real and reconstructed PSDs confirmed the high spectral fidelity indicated by the fitting and generation results, with all SAM values below 0.08. The only notable discrepancies were those previously mentioned, together with those associated with large-scale regime nonlinearities (Fig. S9). DFA supported these results at larger scales, extending to the lowest available frequencies not captured by the PSD analysis, with all *R*^2^ scores above 0.991 (Fig. S11).

MF-DFA^54^ provided analogous agreement, with all but the 7 kbp (Cell) and its truncated variant producing *R*^2^ scores above 0.991 (Fig. S12). Apparent departures from monofractal behaviour identified and investigated in our previous work^37^ were also evident in the reconstructions, which provided greater clarity regarding their origin. In particular, the *q*-order separation in the Ribosome trace was previously attributed to competing noise sources but exhibited a pattern similar to that of the 3 kbp trace here. This suggests that event-removal artefacts contributed to the separation, consistent with the large number of removal sites. The most notable behaviour was observed in the 7 kbp and 7 kbp (Cell) traces. For these traces, two effects had previously been identified: divergent negative *q*-orders at small scales and variable positive *q*-order separation across scales. The variable separation was attributed to structural breaks and was therefore not reproduced here. The divergent negative *q*-orders were shown to arise from near-perfect local polynomial fits due to transient dominance of highly correlated regions at the large- and small-scale regime crossover. Reconstruction of this effect corroborated those earlier findings, although its time dependence was not reproduced. This indicated that the reconstructions required an overestimation of the average large-scale regime dominance to reproduce this effect, explaining the qualitative time-series misalignments and the improved alignment of the truncated variants in which these effects were absent.

Qualitative comparison of the real and reconstructed time series was necessarily limited by the absence of the baseline component from the reconstructed noise profiles (Fig. S13). Despite this, the reconstructed profiles demonstrated close agreement in their overall stochastic structure across traces, with the principal large-scale misalignments corresponding to those identified above. At representative event scales, where baseline contributions were controlled for, comparisons showed no substantial divergences other than minor misalignments associated with traces exhibiting nonlinear large-scale regimes (Fig. S14).

As discussed, the only substantive intrinsic noise feature not captured by the model was the presence of large-scale regime nonlinearities, previously identified by Knowles et al.^55^ and in our previous empirical analysis.^37^ While our earlier analysis highlighted the prominence of this nonlinearity in the No Analyte (KCl) trace, the β-Galactosidase and 7 kbp (Cell) (Truncated) traces revealed less pronounced cases that could not be reproduced even under ideal preprocessing and fitting conditions (Fig. S9). Further analysis of the affected traces revealed no discernible change in time-domain roughness or scaling exponent across the impacted scales, but rather localised differences in variance between real and reconstructed segments (Fig. S14). The reproduction of the MF-DFA separation in these reconstructions, alongside our prior analysis, further supports the interpretation of scale-localised variance enhancements rather than modifications to the underlying correlative structures.

In terms of quasi-deterministic components, structural breaks introduced clear bias in reconstruction. Despite high fitting accuracies, both the 7 kbp and 7 kbp (Cell) reconstructions exhibited excessive temporal correlation in their large-scale structure, whereas both truncated variants showed improved alignment (Figs. S13 and S14). These improvements were reflected across all measures in the 7 kbp case (Fig. 3(a)), directly corroborating our previous findings that these structural breaks are not intrinsic to the noise^37^ and indicating that statistical descriptors derived from the truncated variant more accurately represented the underlying noise behaviour. However, quantitative improvements were only demonstrated in MF-DFA for the 7 kbp (Cell) trace, with other metrics remaining similar. We previously highlighted the correlative time dependence of this trace, as well as the nonideal truncation conditions.^37^ This suggests that accurate reconstruction of its large-scale behaviour may require either incorporating regime evolution or relying on truncated segments with low sample sizes.

Overall, these results validate our previous findings by demonstrating that the composite fractional model is not only descriptive but operationally invertible and generative, such that the statistical descriptors established in ref 37 correspond directly to interpretable model parameters. The presented method accurately reconstructed noise profiles across diverse experimental conditions without assuming fixed regime counts, scaling exponents, or variances, as demonstrated across multiple evaluation domains. The remaining divergences primarily resulted from large-scale regime nonlinearities, line-frequency interference, residual events, and structural breaks. Of these, only the regime nonlinearities represent an intrinsic limitation of the model form, while the remaining effects arise from non-stochastic trace features, experimental artefacts, or preprocessing artefacts. For practical considerations and future improvements relating to these limitations, see SI Sec. II D 3. Importantly, these findings corroborate Gaussianity, monofractality, and the separability of quasi-deterministic and artefactual structure from underlying noise profiles. Taken together, these results demonstrate that the monofractal scaling structure of nanopore noise can be compactly parameterised and subsequently generated through a small number of fractional components.

#### III A 5. Baseline Assessment

Building on the evaluation of reconstructed noise, we next apply an iterative cubic spline fitting procedure to assess residual trends, thereby quantifying the baseline contribution for each full-length trace (SI Sec. I D). The characteristic behaviour of the optimisation response and its interpretation are detailed in SI Sec. I E and Fig. S2.

In 11/12 cases, the procedure yielded optimisation curves in line with the expectation, with varying levels of baseline expression, and reductions in the slope of the monotonic region when compared with the identical reference (Figs. S16 and S17). However, in the 7 kbp, Nanostar, and λ cases, the initial region of increase was much less pronounced compared to the reference and to other traces in the set. The only optimisation that failed to identify a clear optimum was the 30 nm AgNP (Reverse) trace, which exhibited a substantial break from the monotonic decline. Although a similar break was present in the λ optimisation, this was attributable to the previously identified line-frequency divergence, and its spectral support did not impede the low-frequency optimisation.

Across the trace set, 11/12 traces produced optima below 0.3 Hz, with the β-Galactosidase trace extending to 1.15 Hz. Importantly, these results demonstrated baseline presence far from the principal event scales, even when intermittent optimisation instability following the optima was included as residual baseline expression (Fig. 3(c)). In most cases, negligible change in the full-support PSD was observed following the addition of the optimised baseline (Fig. S18). An even smaller effect was present in the corresponding evaluation PSDs, with SAM values unchanged from the corresponding baseline-free reconstruction to four decimal places across the entire set (Fig. S19).

Despite minimal quantitative improvements, the impact on the overall time-series was substantial, improving similarity in all cases and aiding interpretability (Fig. S20). These comparisons supported the separability of the baseline from the stochastic environment and were consistent with previously identified overestimation of the large-scale regime exponents in the 7 kbp and 7 kbp (Cell) reconstructions. Other than these two cases, no notable visual discrepancies were present.

These results indicate that the baseline has negligible analytical relevance beyond these extremely low frequencies, corroborating our previous analysis.^37^ Subtractive detrending is beneficial for restoring the stochastic environment and should be performed prior to downstream analysis. However, the separability of the baseline from the stochastic environment and principal event support suggests that further modelling is not critical for full-trace reconstruction and augmentation use cases considered here. Accordingly, the baseline fits were retained for qualitative interpretability, while the baseline itself was not modelled further.

### III B. Reconstructing Events

Following noise reconstruction and baseline assessment (Sec. III A), we present a generalised method for reconstructing event populations using a finite set of representative vectors established through shape-based latent-space clustering and reconstruction loss optimisation. Preliminary design considerations and component evaluations are provided in SI Secs. III A 1 and III A 2, respectively.

#### III B 1. Establishing *k* Representative Vectors

Beginning with an extracted event population, the event reconstruction procedure (Fig. 4) first transforms the entire event population to be strictly monophasic to mitigate artefacts during subsequent shape-based clustering. The population is then normalised to reduce discrete feature variation bias, with each event vector cubic spline interpolated to the maximum event duration (Spline Duration) before being normalised by its l_2_ norm (Matrix). The dimensionality of the normalised vectors is subsequently reduced using UMAP^56^ to mitigate high-dimensional sparsity given the comparatively small event populations, configured with ten components, cosine distance, a spread of one, a minimum distance of zero, and a neighbourhood size of five.

**Fig. 4.**
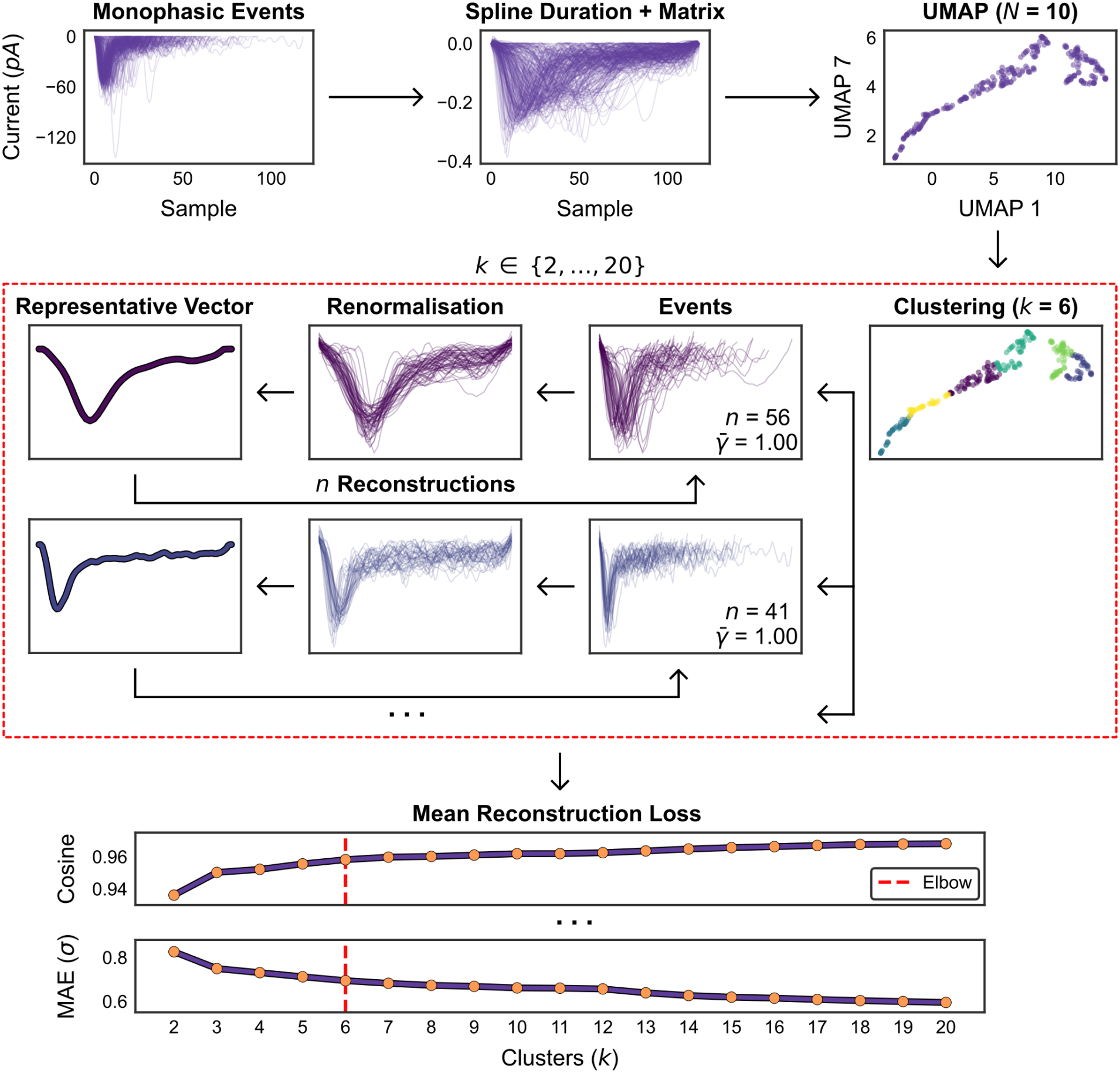
Overview of the event reconstruction pipeline. The first row of panels shows the event vectors after strict monophasic transformation, followed by Spline Duration and Matrix normalisation and Uniform Manifold Approximation and Projection (UMAP) dimensionality reduction. Here, the two UMAP dimensions with the greatest variance are displayed, with *N* denoting the number of embedding components. The red dashed box shows the latent-space clustering procedure for *k* = 6. Two of the representative vector calculations are shown alongside their associated event counts (*n*) and mean assignment probabilities (*γ̄*). The return paths denote the corresponding *n* event reconstructions. The bottom two panels show the mean reconstruction loss curves across *k*, alongside metric-specific elbows used to select the optimal *k*.

The resulting UMAP latent space is clustered over a candidate range *k* ∈ {2, … ,20}, where *k* represents the number of shape-based clusters and the upper bound can be adjusted according to the complexity of the analyte population. For each *k*, the latent space is clustered using a Gaussian Mixture Model (GMM)^57^ with full component covariance matrices, k-means initialisation, and up to 100 Expectation-Maximisation (EM)^58^ iterations. For each cluster, the original vectors assigned to the cluster are renormalised locally, again using cubic spline interpolation and the l_2_ norm, to reduce the interpolation domain prior to representative vector calculation. A representative vector is computed for each cluster by taking the featurewise weighted mean of these renormalised vectors, where weights are given by the corresponding GMM cluster assignment probabilities. During local renormalisation, the strict monophasic constraint is relaxed at the event boundaries to enable smoother transitions in the resulting representative vectors. The representative vectors are subsequently transformed to be strictly monophasic.

Once representative vectors are computed for each cluster, each original event is reconstructed using the representative vector corresponding to its assigned cluster. The representative vector is effectively inverse normalised through cubic spline interpolation to the event duration, followed by scaling to its area. Reconstruction losses are computed between the original and reconstructed vectors at their maximum cross-correlative alignment and only over the overlapping region, improving optimisation stability. The losses include Pearson correlation coefficient, cosine similarity, mean absolute error expressed in units of noise *σ* (MAE (*σ*)), and amplitude relative error between peak amplitudes (AmpRE). The noise standard deviation *σ* can be estimated from the associated event-free trace to express MAE in interpretable noise units but is not required for optimisation.

Upon completion of all candidate *k* values, the mean value of each reconstruction loss metric is calculated across events for each *k*, producing four reconstruction loss curves. The geometric elbow of each curve is identified as the point with the maximum perpendicular distance from the straight line connecting its endpoints. The final *k* is determined as the rounded-up mean of the four metric-specific elbows, and the representative vectors corresponding to this *k* are retained as the shape bases for the event population.

#### III B 2. Evaluation of Reconstructed Events

With the event reconstruction procedure defined, we next evaluate whether the resulting representative vectors accurately reconstruct the original event populations across the ten traces containing events, as assessed through reconstruction and distributional loss metrics (SI Secs. I A, I F, and I H). Complete reconstruction fidelity results are provided in SI Sec. III B.

Across the ten event populations, the event reconstruction method achieved high reconstruction fidelity across all four reconstruction loss metrics (Fig. 5(a); Fig. S23). Pearson correlation coefficients and cosine similarities were close to one for most traces and individual clusters, reflecting strong preservation of event shape. Reduced agreement for these metrics primarily occurred in populations with low event-scale SNR together with strongly correlated noise over the relevant event durations. This behaviour was most evident for the Nanostar, AAV9, and 7 kbp (Cell) traces (Fig. S29). AmpRE was also low in most cases, although its relative sensitivity increased for lower-amplitude event populations as residual noise represented a larger proportion of the peak amplitudes. For MAE (*σ*), median values typically approached the Gaussian noise-only expectation of 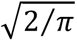, suggesting that the remaining reconstruction error was often comparable to the underlying noise level. Notably, the Nanostar clusters remained close to this expectation, consistent with an effect of noise correlation structure rather than excess residual amplitude relative to the underlying noise. For this metric, asymptotic event tails produced higher losses, particularly in the 3 kbp and 7 kbp traces. Specifically, baseline mixing introduces endpoint ambiguity, resulting in variable tail extents between similarly shaped events and therefore greater pointwise error.^37^

**Fig. 5.**
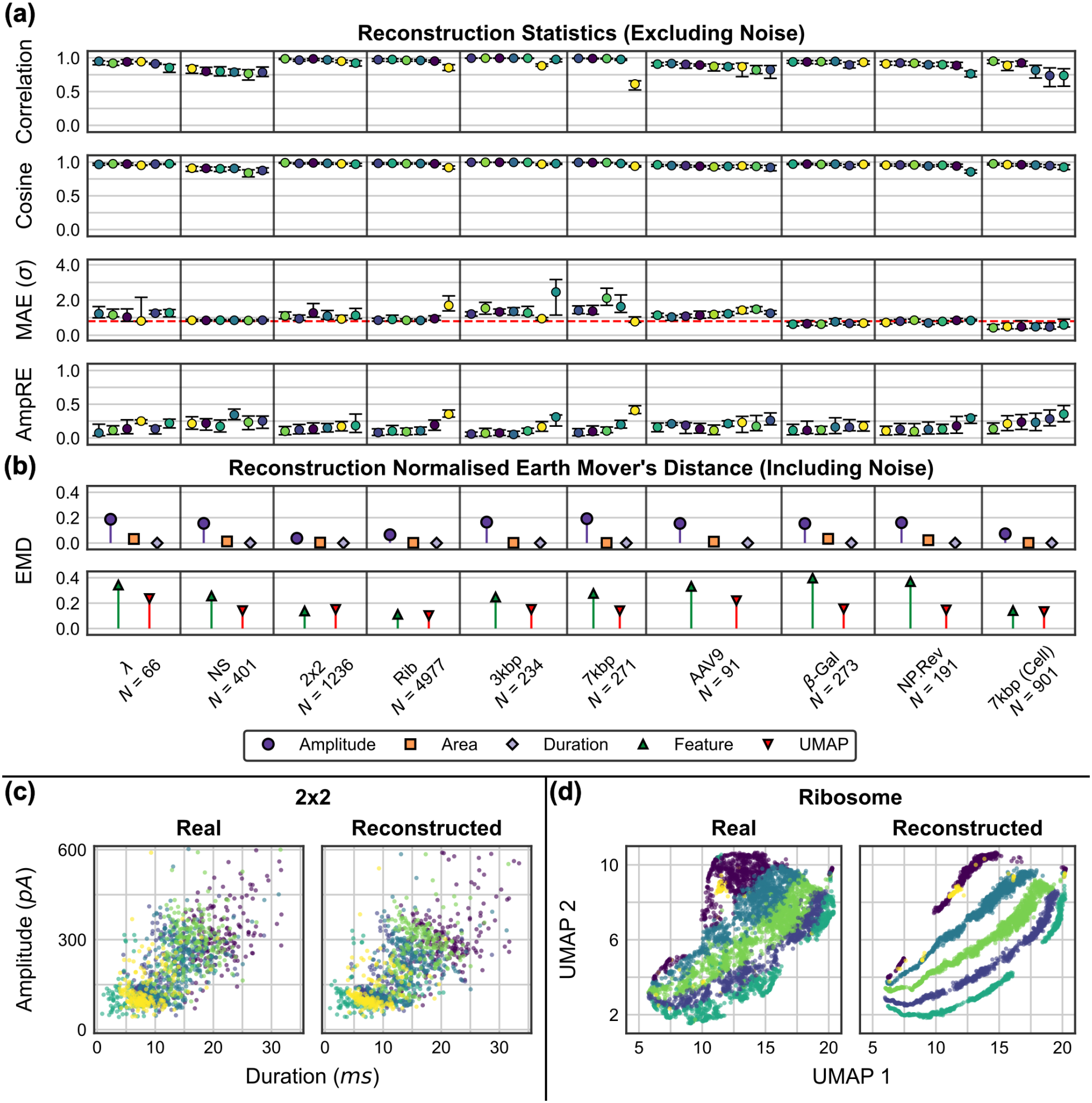
Summary of event reconstruction performance. (a) Reconstruction losses between real and reconstructed event populations. For each trace and metric combination, the median per-cluster loss is shown alongside the interquartile range. Cluster colours are consistent with those used in the other event reconstruction figures. For mean absolute error (MAE (*σ*)), the expected noise-only error is displayed as a red dashed line. (b) Distributional losses between real and reconstructed event populations, calculated with reconstructed noise included. The first panel shows the one-dimensional Earth Mover’s Distance (EMD) values for each of the discrete event features, while the second panel shows the combined three-dimensional discrete-feature EMDs alongside the two-dimensional UMAP EMDs. The number of events (*N*) is displayed beneath each trace label. (c) Example amplitude-duration distributions for the real and reconstructed 2×2 events. (d) Example two-dimensional UMAP projections for the real and reconstructed Ribosome events. Abbreviations follow Fig. 3.

Event-specific resolution provided more insight into cluster behaviour (Fig. S23). Overall, five of the ten traces formed clusters containing events that did not correspond to any dominant shape in the population or primarily contained noise excursions (Fig. S29). These clusters were relatively small and exhibited lower reconstruction fidelity. However, cluster size alone did not appear to determine performance, with clusters containing fewer than ten events producing comparable reconstruction losses in numerous cases. The poor performance of the outlier clusters largely reflected their atypical or noise-dominated event structure, preventing the representative vectors from capturing a common event shape. In practice, these clusters could therefore be removed prior to further analysis or augmentation. More broadly, their presence suggests that the method may serve as an outlier detection and removal strategy, consistent with the vector-shape and analyte-identity hypothesis. An advantage of this approach over purely statistical methods is its direct visual interpretability. Individual events with low or distributed assignment probabilities may similarly represent ambiguous cluster membership and could serve as an additional criterion for exclusion from subsequent analysis.

Examination of the cluster optimisation results showed generally stable and monotonic convergence towards diminishing reconstruction gains with increasing *k* (Fig. S24). Metric-specific geometric elbows produced unanimous agreement in 5/10 cases, majority agreement in 4/10 cases, and split agreement for the remaining case. In all but one case, independent elbows differed by at most one from the final selected *k*, supporting their combined use for selecting a compact set of representative vectors. The only major departure from monotonicity occurred for the 3 kbp trace, where a local disruption was observed before the optimisation returned to the overall convergence trend. Despite substantial differences in event population size and structure, the selected *k* remained between five and nine in all cases, with *k* = 6 selected for six of the traces. Thus, while the selection criterion serves the reconstruction objective herein, direct separation and interpretation of distinct event shapes may require qualitative assessment of larger *k* values that yield little additional reconstruction gain.

The resulting latent spaces exhibited consistent cluster structure across traces, with a mean Silhouette score^59^ of 0.56, ranging from 0.45 to 0.77 (Fig. S25), showing that events were generally closer to their assigned shape population than neighbouring clusters. This interpretation was further reinforced by the GMM assignment probabilities, with all cluster-level mean probabilities greater than or equal to 0.99 (Fig. S28), corresponding to highly confident assignment in the full embedded space. Together, these results demonstrated well-defined statistical separation of the identified shape populations, despite related shapes potentially occupying neighbouring regions of the latent space.

Distributional loss comparisons of the three discrete features (amplitude, duration, and area), which included the addition of reconstructed noise segments, further reinforced prior conclusions (Fig. 5(b); Fig. S26). As expected, area and duration EMDs remained essentially zero, given that the effective inverse normalisation procedure scales representative vectors by these quantities during reconstruction. For amplitude, all EMDs were below 0.2, while the 2×2, Ribosome, and 7 kbp (Cell) traces were below 0.1. Specifically, across the full distributions, corresponding quantiles differed on average by less than 0.2 standardised amplitude units. This is equivalent to less than one-fifth of a standard deviation on the independently normalised scales. Extending this comparison across all three features, joint three-dimensional EMDs ranged from 0.1 to 0.4 (*μ* = 0.26), further indicating close preservation of the combined discrete-feature space. Qualitatively, the feature distributions retained comparable structure and variance despite the additional variation introduced by reconstructed noise (Fig. 5(c); Fig. S26), with its influence proportionally greater for low-SNR events. Reduced amplitude recovery was confined mainly to extreme events in the upper distribution tails and was therefore of limited relevance to population-level analysis. Beyond these effects, the most notable increases in amplitude variation were observed for the 3 kbp and 7 kbp traces, consistent with the asymptotic tail effects identified from reconstruction losses. Here, variability in tail extent alters the total event area relative to the main peak, with this variation propagating through the area-based inverse scaling and contributing to peak-amplitude variability.

Considering two-dimensional embedded-space structure, which again included reconstructed noise, EMDs ranged from 0.1 to 0.24, with a mean of 0.16 (Fig. 5(b); Fig. S27). Reconstructed populations remained within the support of the corresponding real embeddings. However, in many cases, complete overlap was not achieved, with reconstructed events forming constrained paths corresponding to the underlying representative vectors and associated clusters (Fig. 5(d)). These aggregated paths result from the limited variation that inverse normalisation can provide to representative vectors. Consequently, while these populations did not span every region occupied by the original events, they provided a compact representation of their dominant shape structure. In these cases, complete coverage may therefore require additional representative vectors, and future applications could incorporate distributional loss among the optimisation criteria when the preservation of the complete population structure is required.

Consistent with the outlier cluster behaviour above, qualitative assessment of the cluster-wise renormalisation procedure and resulting representative vectors showed that events containing multiple translocations were either grouped according to their dominant event shape or formed separate atypical clusters (Fig. S28). When assigned to an established cluster, their limited occurrence had little influence on the resulting representative vector despite their lower individual reconstruction fidelity. For the 3 kbp trace, differing asymptotic tail extents separated otherwise similar events into multiple clusters, improving reconstruction fidelity but yielding representative vectors encoding the same dominant shape. This separation was not apparent for the 7 kbp trace, consistent with the larger discrepancies observed for this population. In several cases, representative vectors also resolved small-scale shape features that were difficult to distinguish within the original noisy populations. This resolution depended partly on cluster population, with smaller clusters preserving finer features while larger clusters more strongly emphasised the dominant common structure.

For very small clusters, however, some residual noise remained as fewer vectors contributed to the representative average. This effect was particularly evident in the AAV9 case, which contained many clusters with fewer than ten events and showed small but systematic increases in MAE (*σ*). Since reconstructed noise is subsequently added independently, this residual component can increase the final noise variance. For approximately independent, similarly weighted events, the residual component in clusters containing at least 20 events would increase the final noise standard deviation by less than 2.5%. In more extreme cases, however, predictive filtering prior to event reconstruction could provide a means of suppressing this residual contribution. Overall, although small clusters retained comparable reconstruction fidelity, these results indicate a trade-off between shape specificity and noise suppression as cluster population decreases.

Final qualitative assessment of randomly selected events from each cluster and their reconstructed counterparts, including the addition of reconstructed noise, demonstrated close visual agreement between the reconstructions and their originals within their stochastic context (Fig. S29). Even in clusters with fewer than ten events, such as those in the AAV9 trace, noise-level discrepancies were not visually apparent. Qualitative comparison was less distinct for the 7 kbp (Cell) population due to the highly non-stationary environment, while minor amplitude discrepancies remained in some clusters for the asymptotically tailed 3 kbp and 7 kbp traces. Despite this, the characteristic shapes of each cluster were retained alongside comparable event scaling overall, and these qualitative observations were consistent with the high reconstruction fidelity demonstrated quantitatively.

In summary, these results support the hypothesis that analyte identity is expressed predominantly through event shape, while discrete scaling features, namely amplitude, area, and duration, reflect stochastic variability in transport and interaction. The present method identified compact sets of shape bases through latent-space clustering and stable reconstruction loss optimisation. Using these bases, reconstructed populations exhibited high reconstruction and distributional fidelity, with MAEs close to the Gaussian noise-only expectation. Remaining divergences primarily resulted from asymptotic tail variability, outlier events, and the incomplete embedded-space coverage associated with a compact representation. Importantly, the latter reflects the selection of representative vectors according to diminishing reconstruction gains rather than complete population coverage, which could instead be incorporated as an additional optimisation criterion where required. Taken together, these results demonstrate that finite sets of representative vectors can capture the principal shapes within large sets of noisy individual signals. These shape bases can subsequently be used to reconstruct the original populations without loss of their dominant structures, thereby directly supporting the separation of analyte-linked event shape from stochastic scaling variability. Accordingly, the presented method provides a generalised, self-optimising approach to representative vector extraction and event reconstruction without prior physical assumptions, while the results validate its applicability across varying population sizes and diverse experimental conditions.

### III C. Augmenting Events

Extending the event reconstruction framework (Sec. III B), we present a generalised method for estimating and sampling from scaling-feature densities associated with representative vectors to generate augmented events. Component evaluations are provided in SI Sec. IV A 1.

#### III C 1. Estimating Scaling-Feature Densities and Generating Events

The event augmentation procedure (Fig. 6) takes the original event population, representative vectors, and clustered UMAP latent space established during event reconstruction as inputs (Sec. III B 1). First, the scaling features of duration and absolute signed area are obtained from the original event population and log-transformed to reduce their dynamic range, facilitate density estimation, and ensure that subsequently inverse-transformed samples remain positive. A global density estimate of the resulting bivariate distribution is then computed using a DP-GMM^60^ configured with a Dirichlet process prior concentration of 0.01, full component covariance matrices, k-means++ initialisation, and up to 500 Expectation-Maximisation (EM) iterations. The same procedure is repeated within each of the *k* clusters to obtain cluster-specific density estimates.

**Fig. 6.**
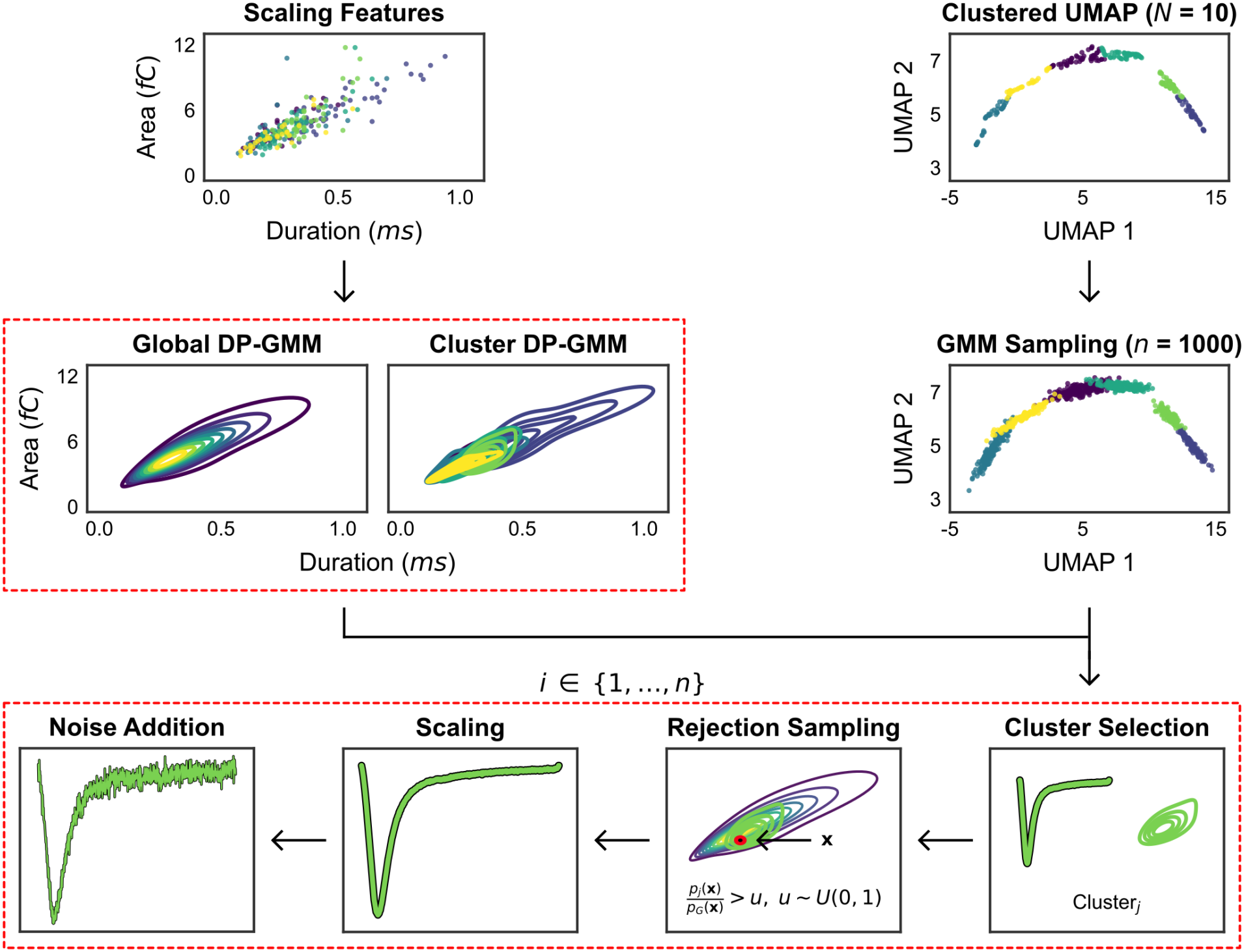
Overview of the event augmentation pipeline. The first panel shows the scaling-feature distribution of the original event population, with points coloured according to assigned cluster, and the corresponding global and cluster-specific Dirichlet Process Gaussian Mixture Model (DP-GMM) density estimates shown below. The parallel branch shows the first two components of the *N*-dimensional clustered Uniform Manifold Approximation and Projection (UMAP) latent space established during event reconstruction, together with *n* samples drawn from the fitted Gaussian Mixture Model (GMM). The final red dashed box shows the augmentation procedure for a single event, where the corresponding GMM sample determines the representative vector and associated cluster-specific density estimate. The final panels illustrate rejection sampling using the global and cluster-specific density estimates, scaling of the representative vector using the accepted scaling-feature sample (x), and the addition of reconstructed noise.

To generate *n* augmented events, *n* samples are drawn from the GMM fitted to the UMAP latent space, such that the sampling reflects the distribution of event shapes within the original event population. Accordingly, each sample identifies a cluster *j*, together with its corresponding representative vector and cluster-specific DP-GMM. For each sample, scaling-feature candidates are repeatedly drawn from the global DP-GMM until the cluster-to-global log-likelihood ratio for the candidate exceeds the logarithm of a uniform random draw between zero and one. A maximum of 100 attempts is made per sample, with fallback to a candidate drawn from the cluster-specific DP-GMM if all are rejected. The accepted candidate is subsequently inverse log-transformed to recover the corresponding scaling features. This rejection sampling procedure enables candidates to be drawn from the more precisely estimated global density while constraining them according to the cluster-specific density. It also reduces direct dependence on potentially sparse cluster-specific density estimates.

Repeating this procedure for all *n* samples yields *n* representative vector, duration, and area tuples, where the representative vector encodes event shape and the sampled scaling features define a plausible scaling at which that shape may occur. Consistent with event reconstruction, each representative vector is effectively inverse normalised by cubic spline interpolation to the sampled duration, followed by direct area scaling to the sampled area. If the resulting augmented population is intended for full-trace augmentation, the procedure terminates at this stage, with the augmented events subsequently summed with reconstructed noise (Sec. III D). Otherwise, randomly selected segments of reconstructed noise are added to each augmented event. If reconstructed noise is unavailable, equivalent segments can instead be obtained from event-free regions of the original trace.

#### III C 2. Evaluation of Augmented Events

Applying the event augmentation procedure to the representative vectors obtained during event reconstruction, we next evaluate whether the resulting augmented event populations remain faithful to the original event populations using scaling-feature sampling fidelity and distributional loss metrics (SI Secs. I A, I F, and I J). Since the fidelity of the representative vectors necessarily carries over to augmentation, the method is evaluated relative to the corresponding event reconstruction results (Sec. III B 2), with complete evaluation results provided in SI Sec. IV B.

Across the ten event populations, relative density dispersion and condition indicated high scaling-feature sampling fidelity (Fig. 7(a)). For dispersion, unity corresponds to an identical product of the variances along the two principal axes for real and sampled features, while for condition, unity corresponds to an identical ratio of these two variances. In this context, a global dispersion slightly below one together with a condition close to one is desirable, as it is consistent with reduced influence of extreme outliers, which can disproportionately affect variance. However, at the cluster level, the interpretation is less trivial, as changes in dispersion or anisotropy may correspond to interpolation within sparse regions, limited extrapolation beyond the cluster extent, or reduced influence of outliers.

**Fig. 7.**
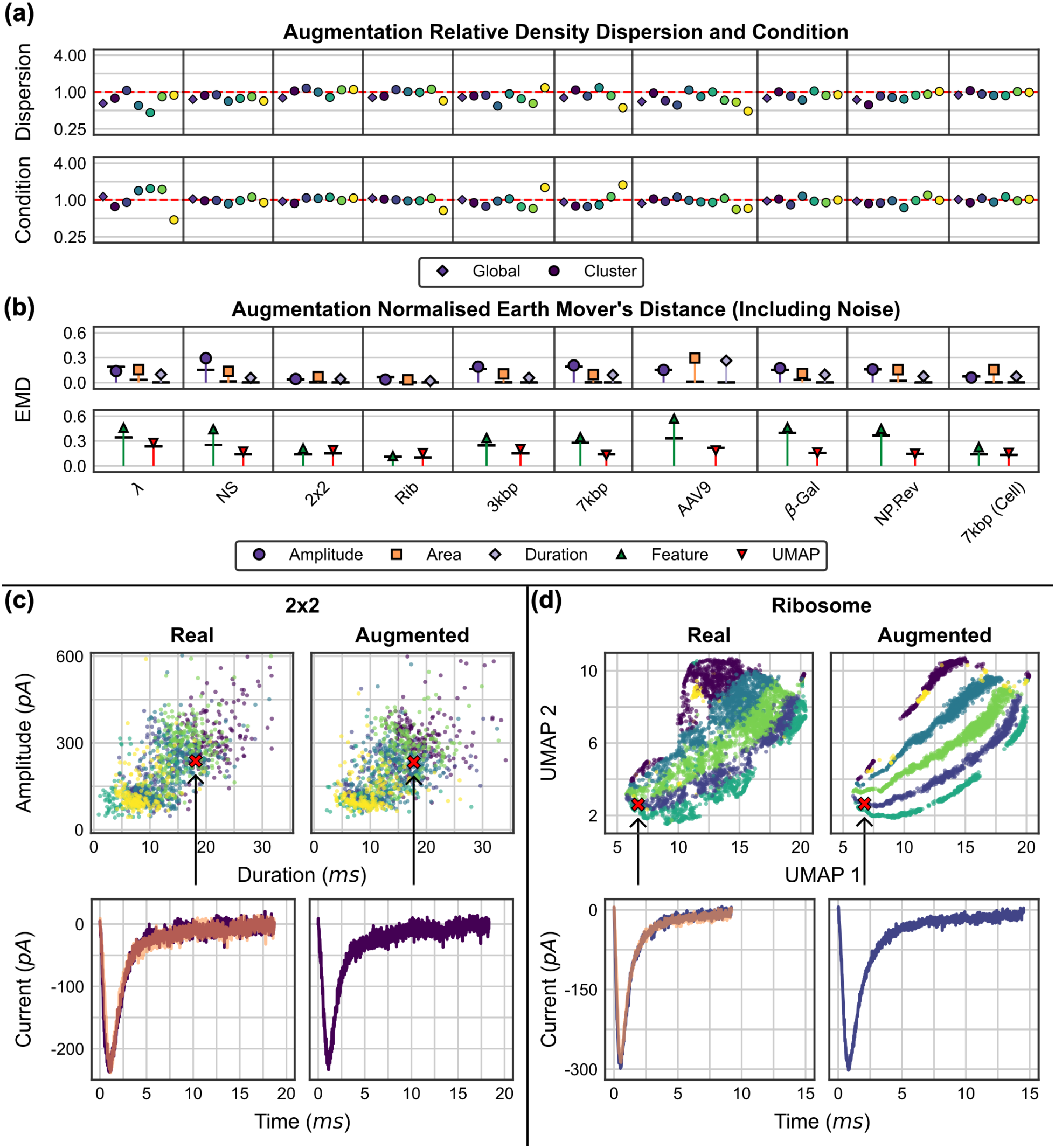
Summary of event augmentation performance. (a) Relative density dispersion and condition between the real and sampled scaling-feature distributions. (b) Distributional losses between real and augmented event populations, mirroring those shown in Fig. 5(b). Black reference markers indicate the corresponding Earth Mover’s Distance (EMD) values obtained during event reconstruction. (c) Example amplitude-duration distributions for the real and augmented 2×2 events, with a selected real event and closest same-cluster augmented event in feature space indicated by red crosses and shown below. The orange overlay in the real event panel corresponds to the duration- and area-matched augmented event. (d) Example two-dimensional UMAP projections for the real and augmented Ribosome events, with events shown below as in (c). Abbreviations follow Fig. 3.

Considering global comparisons, dispersions ranged from approximately 0.7 to 0.9 (*μ* = 0.8), while conditions spanned approximately 0.9 to 1.1 (*μ* = 1.0). Consistent with these values, the global density probability contours indicated that relatively low probability was assigned to extreme outliers (Fig. S31). These global results further supported the fidelity of the latent-space GMM sampling, which determines the cluster used to constrain rejection sampling and therefore the relative contribution of each cluster to the global sampled distribution (Fig. S32). As expected, within-cluster dispersion results exhibited more variability around unity (*μ* = 0.9), while condition results generally remained close to unity (*μ* = 1.0). Here, the majority of larger deviations corresponded to either previously identified atypical event clusters or low sample-size clusters, for which reduced influence of outliers had a disproportionately large effect on these ratios (Figs. S28 and S31). The only notable divergence from these trends was the λ trace, which contains the smallest original population of 66 events. Despite this, probability contours indicated interpolation across sparsely sampled regions alongside reduced influence of isolated outliers.

Distributional agreement across the three discrete features (amplitude, area, duration) provided an integrated assessment of augmentation performance (Fig. 7(b); Fig. S33(a)). Specifically, distributional fidelity reflects the combined influence of scaling-feature sampling fidelity, the ability of representative vectors to capture dominant event shapes, and reconstructed noise accuracy. Across one-dimensional comparisons, all augmented populations exhibited EMDs corresponding to average quantile differences of less than a third of a standard deviation, with a mean EMD of less than one eighth of a standard deviation. Relative to reconstruction, mean amplitude EMD remained similar (0.15 vs. 0.13), with the small increase mainly attributable to the Nanostar augmentation (0.29 vs. 0.16). Conversely, mean area and duration EMDs increased by 0.12 and 0.09, with the AAV9 trace yielding the largest discrepancies (0.29 and 0.26). These patterns were expected, given that area and duration become sampled quantities during augmentation, whereas amplitude recovery remains comparable to reconstruction given the high scaling-feature sampling fidelity. Joint three-dimensional comparisons further demonstrated close preservation of the combined discrete-feature space, with all EMDs below 0.58 and the mean EMD increasing by approximately 0.1 relative to reconstruction. Qualitatively, all distributions represented valid augmentations and the Nanostar and AAV9 populations did not appear divergent (Fig. 7(c); Fig. S33(a)), while the 3 kbp and 7 kbp amplitude discrepancies remained comparable to reconstruction (Fig. S26).

Two-dimensional embedded-space alignments demonstrated analogous results, with both the maximum EMD (0.28 vs. 0.24) and mean EMD (0.18 vs. 0.16) remaining close to reconstruction (Fig. 7(d); Fig. S34). Similarly, augmented populations predominantly remained within the support and preserved the dominant structures of the real embeddings. However, complete coverage was again not achieved, reflecting the limited variation that scaling features can introduce to representative vectors. As discussed, complete coverage may therefore require additional representative vectors, either by incorporating distributional loss among the optimisation criteria or by selectively subdividing poorly represented clusters in a tree-like configuration. However, increasing the number of representative vectors improves shape coverage while reducing the population support available to each basis and, by extension, the reliability of both representative vector estimation and cluster-specific density estimation.

Overall, distributional loss results demonstrated that augmentation performance was strongly linked to reconstruction fidelity, while modest increases in loss are expected under the augmentation objective. Specifically, EMD increases are expected from finite-sample effects together with the same set of valid augmentation effects that also impacted cluster-specific scaling-feature sampling fidelity metrics. Accordingly, close adherence to reconstruction values indicated high augmentation fidelity while corroborating prior sampling interpretations, particularly for sparse populations and clusters. This was most evident for the λ trace, where distributional comparisons confirmed that the previously observed sampling discrepancies remained consistent with valid augmentation.

Final qualitative assessment of randomly selected real and augmented events from each cluster, including the addition of reconstructed noise, showed consistent preservation of the characteristic event shapes despite independent variation in scaling features (Fig. S35). Consistent with reconstruction, no systematic qualitative features distinguished real and augmented events despite the absence of event-wise correspondence, aside from infrequent differences in small-scale event structure. This agreement further extended to small clusters, where noise-level discrepancies were not apparent.

A particularly informative event comparison is shown in Fig. S33(b), which corroborates our previous findings. Here, an atypical double-translocation 2×2 event is shown alongside the closest same-cluster augmented event in feature space. This directly demonstrates how an atypical event can be assigned according to its dominant shape without distorting the resulting representative vector. Accordingly, the augmented event reproduces the dominant morphology without reproducing the secondary translocation. The orange overlay, which represents the scale-matched augmented event, shows how both components of the atypical event can be distinguished. Here, the smaller event protrudes from either side due to the resistive and conductive components of a typical translocation into a polyethylene glycol (PEG) bath.^8^ Together, this result supports the interpretation that representative vectors are shape bases, that clustering is robust to atypical compound structure, and that the event reconstruction procedure can uncover these bases.

Overall, these results further support the hypothesis that event shape predominantly expresses analyte identity, whereas scaling features capture stochastic variability. Using the representative vectors derived during event reconstruction, the presented method combined latent-space sampling, global and cluster-specific density estimation, and rejection sampling to generate augmented event populations. These populations achieved high scaling-feature sampling and distributional fidelity, while performance remained close to event reconstruction and augmented events were difficult to distinguish from real events by qualitative assessment alone. The principal divergences reflected limitations inherited from event reconstruction, including the incomplete embedded-space coverage associated with a compact representation. Despite this, greater population coverage could be obtained through additional representative vectors, provided sufficient population support remains available for each basis and its associated density estimate. Importantly, these results demonstrate that finite sets of representative vectors can act as generative shape bases from which valid augmented populations can be generated through probabilistic rescaling. The resulting populations preserve the dominant structures encoded by the representative vectors, while probabilistic rescaling introduces independent scaling variation consistent with the original scaling-feature distributions. This combined preservation further supports the separation of analyte-linked event shape from stochastic scaling variability. Thus, the presented method extends the event reconstruction framework to provide a generalised approach to event augmentation, while the comprehensive evaluations validate its applicability across diverse experimental conditions, including sparse populations and clusters.

### III D. Full-Trace Reconstruction and Augmentation

Having developed and independently evaluated noise reconstruction (Sec. III A), event reconstruction (Sec. III B), and event augmentation (Sec. III C), we combine these components to generate complete nanopore traces. Reconstructed noise is combined with either reconstructed events at their original sample locations or augmented events positioned stochastically throughout the trace (SI Sec. I K), with optimised baseline estimates included for qualitative interpretability (Sec. III A 5).

#### III D 1. Evaluation of Reconstructed and Augmented Traces

With the components combined, we next evaluate the fidelity of full-trace reconstruction and augmentation independently across the ten traces containing events, using multi-domain evaluations extending those applied to noise reconstruction (Sec. III A; SI Secs. I A and I K). Complete fidelity results are provided in SI Sec. V A 1, with representation efficiency detailed in SI Sec. V A 2.

Starting with reconstruction, all power spectral density (PSD) Spectral Angle Mapper (SAM) values were below 0.06 (Fig. 8(a); Fig. S36). Relative to noise reconstruction, SAM values decreased by 0.0004 (0.013% of the metric range) on average, with a mean absolute difference of 0.0011 (0.035%) (Fig. S9). Similarly, augmentation SAM values remained below 0.07, with an average increase of 0.0012 (0.038%) and a mean absolute difference of 0.0015 (0.048%) (Fig. S37). Compared to reconstruction, augmentation SAM differences were of the same order, with only marginal qualitative differences between the corresponding PSDs in all but the Ribosome case, which exhibited a marginal decrease in event-associated power. Together, these results indicated no systematic increase in spectral divergence and suggest that further improvements in spectral fidelity are limited by noise reconstruction. Accordingly, the remaining divergences in both power and shape predominantly reflected unmodelled phenomena and fitting biases identified during noise reconstruction.

**Fig. 8.**
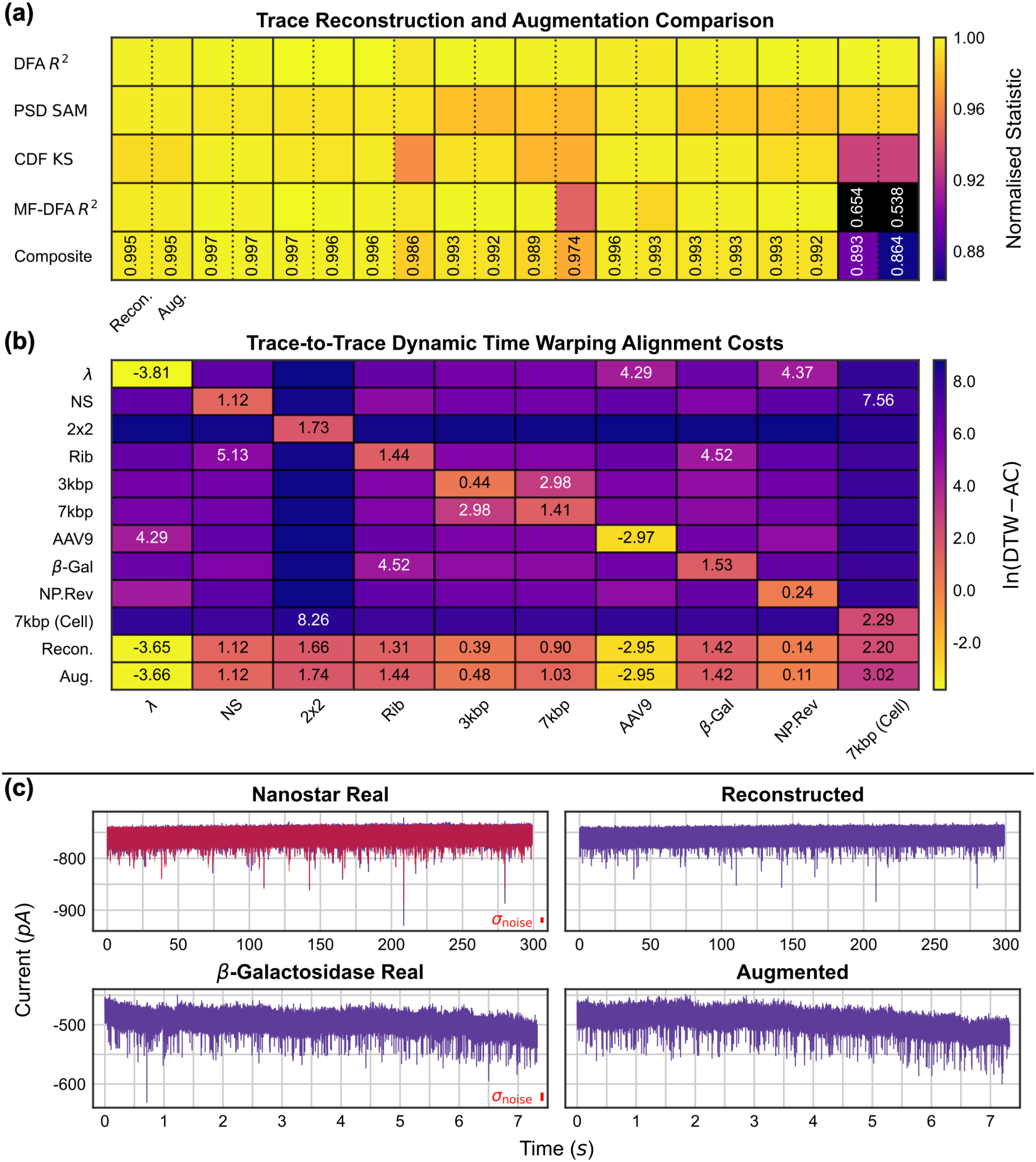
Summary of full-trace reconstruction and augmentation performance. (a) The same comparison framework as Fig. 3(a), shown for both full-trace reconstruction and augmentation. For each trace, reconstruction results occupy the left position, and augmentation results occupy the right position. For the 7 kbp (Cell), values below the displayed colour range are annotated directly and excluded from the colour scaling. (b) Dynamic Time Warping alignment costs (DTW-AC) between each real trace and its corresponding reconstruction and augmentation, every other real trace, and itself. For each trace, the within-trace reference, reconstruction, and augmentation costs are displayed as black text, while the nearest other real trace cost is displayed as white text. (c) Time series examples of the Nanostar reconstruction and the β-Galactosidase augmentation. For the Nanostar, the reconstructed trace is overlaid in red on the real trace, while red text and associated lines indicate the noise standard deviation (*σ*_noise_) for each real trace. Abbreviations follow Fig. 3.

The complete traces provided further insight into the origin and extent of these divergences. In the AAV9 case, the previously identified large-scale misalignment was directly attributable to residual event power biasing the fit, such that adjustment of the corresponding exponent would likely produce alignments comparable to the other traces. Most importantly, the effects of asymptotic tails became substantially clearer. For the 3 kbp and 7 kbp cases, power mismatches between real and generated traces demonstrated that the event-tail frequency supports extended beyond those shown in Fig. 3(c), reaching the optimised baseline supports. Despite this, real and generated PSDs remained closely aligned outside these regions. These results corroborated our previous findings by directly demonstrating that event-associated power overlaps with baseline power.^37^ This overlap is problematic for canonical event extraction algorithms based on baseline subtraction, while the extended tails can also produce event-overlap effects by altering subsequent event signatures, particularly under high translocation rates.

Cumulative distribution function (CDF) comparisons similarly showed close agreement (Figs. S38 and S39), where Kolmogorov-Smirnov (KS) values deviated by at most 0.032 (3.2%) relative to noise reconstruction with an average reduction of 0.003 (0.3%) (Fig. S10), while reconstruction and augmentation values differed by the same maximum. For Earth Mover’s Distance (EMD), noise-relative differences were limited to 0.82 pA in all but the 7 kbp (Cell) case, which exhibited increases of approximately 4 pA despite corresponding decreases in KS. Excluding this case, EMD increased on average by only 0.08 pA, compared with 0.45 pA across the complete set, while reconstruction and augmentation differed by at most 0.65 pA. Qualitatively, noise-associated CDF regions showed no notable additional divergence, event-associated CDF regions exhibited excellent alignment, and structural-break discrepancies remained localised.

Detrended Fluctuation Analysis (DFA) comparisons supported the prior second-order results down to the lowest available effective frequencies, with consistently close agreement between noise reconstruction, full-trace reconstruction, and full-trace augmentation (Figs. S11, S40, and S41). As expected, very large-scale alignment was more favourable for generated traces than for noise reconstruction, as event removal no longer disrupted large-scale structure and baseline effects were accounted for. This was particularly evident in the 2×2 and Ribosome reconstructions, which demonstrated near-perfect overlap along the previously divergent scales.

Together, second-order comparisons demonstrated increased fidelity relative to noise reconstruction while confirming the major sources of fitting bias. These results suggest that noise reconstruction could be improved under incomplete event extraction by explicitly accounting for event-associated spectral power during fitting. Specifically, given accurate estimation of this power, it could be incorporated alongside the noise model, and the combined model fitted directly to the raw-trace PSD. This would yield a lower expected sum of squared logarithmic error (SSLE) for any partially captured event contribution, with the benefit increasing with the event-to-noise power ratio. Importantly, this approach would mitigate fitting biases arising from residual event power and asymptotic tails while avoiding structural disruption bias introduced by event removal.

Fluctuation dynamics quantified through Multifractal Detrended Fluctuation Analysis (MF-DFA) comparisons provided a higher-order assessment in the presence of events. For reconstruction, *R*^2^ scores remained within 0.007 (0.7%) of the corresponding noise reconstruction values for all traces except for the 7 kbp (Cell) trace, with a mean increase of 0.0016 (0.16%) (Figs. S12 and S42). In this case, the small-scale negative *q*-order divergence extended further towards larger scales than in the real trace. For all other traces, close overall alignments were evident across *q*-orders, including pertinent event scales, with only minor localised deviations beyond those previously identified. For augmentation, noise-relative scores remained similarly bounded for all traces except for the 7 kbp and 7 kbp (Cell) traces, with a mean decrease of only 0.0002 (0.02%) (Figs. S12 and S43). In both cases, these divergences resulted from random event placement impacting segment composition, while in the latter case, this behaviour was compounded by the reconstruction divergence. More precisely, random placement modifies the number of event-free segments and thus the likelihood of obtaining near-perfect polynomial fits. An analogous pattern was apparent when comparing the small-scale negative *q*-order behaviour of the events-removed and raw versions of these traces, further supporting direct raw-trace fitting as a means of improving noise reconstruction fidelity. Qualitatively, diminished positive *q*-order fluctuations were observed for the Nanostar, 30 nm AgNP (Reverse), and AAV9 traces in both reconstruction and augmentation, although this effect was substantially greater under augmentation. As with the prior results, these additional discrepancies are consistent with reduced segment-to-segment variability in event content arising from the stochastic event placement inherent to augmentation. Together, MF-DFA comparisons demonstrated high fidelity, while these observations may suggest that applications requiring full-trace augmentation would benefit from modelling the time dependence of events.

The final quantitative assessment consisted of DTW-AC comparisons between each real trace and its corresponding reconstruction and augmentation, every other real trace, and itself. In every case, reconstructed and augmented traces yielded lower costs than any other real trace (Fig. 8(b)). Relative to the within-trace reference, lower costs were obtained for reconstructions in 8/10 cases and augmentations in 4/10, while generated and within-trace values remained comparable throughout. Using the higher of the two generated-trace costs, DTW-AC was lower by at least a factor of seven relative to the nearest other real trace, more than an order of magnitude lower in all but a single case, and most often multiple orders of magnitude lower than for the remaining real traces. While DTW-based similarity has been used to select source datasets for transfer learning applications,^22^ its applicability is reduced in the sparse and stochastic context. However, the demonstrated success of transfer learning and domain adaptation in nanopore sensing^24–26^ provides a relevant application context in which DTW-AC could serve as a selection criterion. Importantly, these results support the similarity of the generated and corresponding real traces under these time-domain comparisons.

Qualitative time series comparisons provided an interpretable assessment of overall fidelity. Accounting for large-scale noise structure and stochastic extreme-value effects, only two notable classes of divergence remained beyond the event-free comparison (Fig. 8(c); Figs. S20, S44, and S45). First, previously identified event-amplitude discrepancies were evident in some cases and disproportionately affected extreme-amplitude events. This was expected for reconstructions as such events are atypical, and in augmentations due to the deliberate preference for sub-unity global density dispersion during component selection (SI Sec. IV A 1). Even in the most prominent cases, the Ribosome reconstruction and Nanostar augmentation, discrepancies were confined to approximately 1% of events at the highest amplitudes. Interestingly, both generated 3 kbp traces retained comparable amplitude fidelity despite previously noted amplitude variation, likely reflecting the increased representative vector count (*k*) linked to asymptotic tail effects. In contrast, the generated 7 kbp traces exhibited the expected overrepresentation of high-amplitude events, even in the presence of non-stationary noise and structural breaks, consistent with the absence of this increase in *k*.

Second, as discussed above, the lack of event time-dependence modelling was clear in some augmentations, particularly for the 7 kbp (Cell) trace, which is characterised by both noise and event evolution. In the corresponding reconstruction, the broad event evolution was captured, with the largest errors confined to extreme-amplitude events towards the end of the trace, consistent with the high fidelity observed in previous distributional evaluations (Fig. 5(b)). Accordingly, reproducing event evolution in full-trace augmentation would require explicit modelling, extending the considerations identified for noise reconstruction (SI Sec. II D 3). Aside from these specific considerations, all generated time series demonstrated a high degree of similarity to the real traces, while augmentations appeared consistent with distinct recordings or temporal segments acquired under the same experimental conditions.

This qualitative agreement extended to randomly selected real events and their corresponding reconstructions within the full traces (Fig. S46), remaining consistent with the preceding event-scale evaluations (Fig. S29). Within their respective stochastic contexts, some amplitude discrepancies were present, while small-scale structure was not always reproduced. However, in the majority of cases, reconstructed events integrated well into their stochastic environments and were difficult to distinguish from real events.

Overall, the combined results demonstrate that independently reconstructed noise and event components can be recombined to generate complete nanopore traces with high fidelity across multi-domain evaluations. Reconstruction preserved the properties of the original traces, while augmentation introduced stochastic event variation without substantially altering their characteristic structure. Altogether, comparable or improved fidelity was achieved relative to noise reconstruction alone across the shared metrics, further supporting the excellent event-level performance established in prior evaluations. Importantly, this was achieved using a compact representation, reducing storage requirements by more than 99% under the conservative worst-case example considered in SI Table SII, with variation across these conditions shown in Fig. S49. Remaining divergences primarily reflected those identified within the individual components, with noise reconstruction representing the principal limitation across these metrics. In addition, asymptotic tail frequency support was shown to extend into the optimised baseline support in certain cases, directly corroborating our previous findings and reiterating the problems associated with asymptotically tailed events.^37^ Accordingly, raw-trace fitting provides a route to improving noise reconstruction fidelity, while noise and event time dependence, alongside large-scale regime nonlinearities, represent the most important directions for future improvement (SI Sec. II D 3).

## IV. Conclusions

This manuscript validates our previous findings by demonstrating that the composite fractional model for nanopore noise is not only descriptive but operationally invertible and generative. The presented method achieved accurate reconstruction across multiple model-targeted evaluation domains and a comprehensive set of noise profiles, showing that the statistical descriptors established in ref 37 correspond directly to interpretable model parameters. This high reconstruction fidelity was obtained without assuming fixed regime counts, scaling exponents, or variances, supporting the idea that nanopore noise can be represented compactly and subsequently generated through a small number of fractional components. This work also corroborates the separability of non-intrinsic quasi-deterministic structures from the underlying stochastic environments, while baseline contributions were shown to be separable from the principal event-associated frequency supports. Although baseline removal is already a well-established signal-processing step,^61^ our analysis shows that the baseline has negligible analytical relevance beyond extremely low frequencies and is therefore not critical to the reconstruction and augmentation use cases considered here.

Beyond noise reconstruction, the event reconstruction and augmentation frameworks together support the hypothesis that analyte identity is predominantly expressed through event shape, while discrete scaling features, namely amplitude, area, and duration, reflect stochastic variability in transport and interaction. Using a generalised, self-optimising routine without prior physical assumptions, we demonstrate that finite sets of representative vectors can be extracted from large sets of noisy individual signals to capture these principal shapes. These compact shape bases can subsequently be used to reconstruct the original populations without loss of their dominant structures, with high reconstruction fidelity achieved across varying population sizes and diverse experimental conditions. Using these representative vectors as generative bases, we show how they can be probabilistically rescaled to generate augmented populations that remain faithful to the originals, as evidenced by high scaling-feature sampling and distributional fidelity. Within these populations, the representative vectors preserve the dominant structures, while probabilistic rescaling introduces independent scaling variation consistent with the original scaling-feature distributions. This combined preservation further supports the separation of analyte-linked event shape from stochastic scaling variability.

Finally, the full-trace evaluations demonstrate that independently generated noise and reconstructed or augmented events can be recombined to synthesise complete nanopore traces with high fidelity across a broad range of experimental conditions. Importantly, these evaluations revealed that asymptotic tail frequency support extended into the optimised baseline support in certain cases, directly corroborating our previous findings and reiterating the problems associated with asymptotically tailed events.^37^ Full reconstructions and augmentations exhibited comparable or improved fidelity relative to noise reconstruction alone, while reconstruction preserved original trace properties and augmentation introduced stochastic variation without substantially altering characteristic structure. In both cases, the compact full-trace representation retained sufficient trace-specific structure to distinguish the evaluated experimental conditions from one another, while yielding a conservative worst-case storage reduction of more than 99%. These results support realistic nanopore trace generation from statistical and shape-based descriptors rather than from purely black-box generative models. More broadly, they establish nanopore traces as structured signals comprising separable stochastic noise, baseline, and event components. This separability allows each component to be isolated and independently examined, evaluated, reconstructed, or augmented, after which the components can be recombined to produce complete traces that remain faithful to the originals. The resulting representation is therefore both interpretable and extensible, allowing additional physical processes to be incorporated as distinct model components when required.

Practically, the noise reconstruction framework enables realistic noise generation under statistically controlled conditions. This directly supports performance-evaluation data generation, predictive modelling, and experimental design optimisation, while also providing an additional tool for use in mechanistic noise studies. Moreover, this work reinforces that algorithms developed for nanopore data should target the descriptors of the composite fractional model,^37^ while providing a means to evaluate such algorithms precisely under realistic conditions. Beyond their generative role, the event frameworks provide a basis for analyte-linked shape analysis and event-morphology-based outlier detection and classification. Taken together, the complete reconstruction-augmentation pipeline enables realistic training and evaluation data generation. Critically, these generated traces are derived directly from real nanopore traces, with their similarity to the source data quantitatively characterised across the evaluation domains established here. This provides a principled basis for controlled data studies, ground-truth performance evaluation, domain adaptation, and transfer learning using data that are both experimentally grounded and quantitatively comparable to their source traces. To facilitate wider application, the presented reconstruction-augmentation pipeline is implemented within an open-source Python package (Sec. VII).

## VI. Acknowledgements

The authors would like to thank Dr James Yates (ITQB NOVA, Lisbon, PT) for kindly sharing the λ-DNA dataset and Dr Michelangelo Paci and Dr Alessandro Porro (Elements srl) for sharing the AAV9 datasets. C.C.C.C., C.W., and P.A. acknowledge funding from the Engineering and Physical Sciences Research Council (EPSRC) under grant EP/W004933/1, and C.C.C.C. and P.A. acknowledge funding from the Biotechnology and Biological Sciences Research Council (BBSRC) under grant BB/X003086/1. D.C. acknowledges funding from the EPSRC under grant EP/W524372/1 and the Bragg Centre for Materials Research.

## VII. Data Availability

Data supporting this work are freely available through the University of Leeds Research Data Repository (https://doi.org/10.5518/1940). The open-source Python package implementing the presented framework is publicly available on GitHub (https://github.com/EL20DLGC/notnormal).

