## Supporting Information for "Reconstructing and Augmenting Nanopore Traces"

### for

*Corresponding authors: c.walti@leeds.ac.uk; p.actis@leeds.ac.uk

- **I. Methods** ... **3**
  - *I A. Data Collection and Preprocessing* ... *3*
  - *I B. Cumulative Distribution Function* ... *4*
  - *I C. Evaluation of Reconstructed Noise* ... *4*
  - *I D. Baseline Assessment* ... *5*
  - *I E. Baseline Assessment Interpretation* ... *5*
  - *I F. Reconstruction Loss and Distributional Loss* ... *6*
  - *I G. Event Reconstruction Component Evaluation* ... *7*
  - *I H. Evaluation of Reconstructed Events* ... *8*
  - *I I. Event Augmentation Component Evaluation* ... *9*
  - *I J. Evaluation of Augmented Events* ... *10*
  - *I K. Evaluation of Reconstructed and Augmented Traces* ... *10*
- **II. Reconstructing Noise** ... **12**
  - *II A. Single-Regime Generation* ... *12*
  - *II B. Multi-Regime Fitting* ... *14*
  - *II C. Multi-Regime Generation* ... *16*
  - *II D. Evaluation of Reconstructed Noise* ... *17*
    - II D 1. Reconstruction Fidelity ... 17
    - II D 2. Computational Performance ... 24
    - II D 3. Practical Considerations and Future Improvements ... 24
  - *II E. Baseline Assessment* ... *25*
- **III. Reconstructing Events** ... **30**
  - *III A. Establishing k Representative Vectors* ... *30*
    - III A 1. Preliminary Design Considerations ... 30
    - III A 2. Component Selection and Evaluation ... 30
  - *III B. Evaluation of Reconstructed Events* ... *34*
- **IV. Augmenting Events** ... **41**
  - *IV A. Estimating Scaling-Feature Densities and Generating Events* ... *41*
    - IV A 1. Component Selection and Evaluation ... 41
  - *IV B. Evaluation of Augmented Events* ... *44*
- **V. Full-Trace Reconstruction and Augmentation** ... **49**
  - *V A. Evaluation of Reconstructed and Augmented Traces* ... *49*
    - V A 1. Reconstruction and Augmentation Fidelity ... 49
    - V A 2. Representation Efficiency ... 61
- **VI. References** ... **63**

### I. Methods

#### *I A. Data Collection and Preprocessing*

The nanopore traces analysed in this study are identical to those described in ref 1, comprising twelve recordings collected under diverse experimental conditions and by multiple independent groups (Table SI). These conditions include variations in amplifier, pore type, electrolyte, analyte, and applied voltage. For the present work, the events-removed versions of these traces, including truncated variants of the 7 kbp and 7 kbp (Cell) recordings, were used as the basis for noise reconstruction. Briefly, event removal followed a two-pass extraction procedure combining the iterative baseline algorithm[2] with statistical thresholding, followed by a secondary windowed pass. Each detected event was screened and manually validated prior to removal, and event bounding followed the canonical baseline crossing criteria.

The second part of this study utilised events extracted from the ten raw traces containing events, excluding the two traces without events, for the purposes of event reconstruction and augmentation. A new round of extraction was performed using a single-pass procedure representative of routine application, in contrast to the two-pass procedure used to prepare the events-removed traces for noise reconstruction. Prior to extraction, each trace was independently low-pass filtered to the event-scale, generating a copy of the trace solely for event bounding. Event detection was then performed using an identical application of the iterative baseline algorithm, with canonical bounding criteria defined with respect to the filtered version. Unlike the first procedure, no secondary windowed pass was applied, and no manual verification of extracted events was performed. For biphasic events, only the larger conductive signatures were retained, as resistive events often lay below the detection threshold.

| Trace | Analyte | Concentration | Buffer | Bath | Pore | Voltage | Amplifier | Direction | Reference |
|---|---|---|---|---|---|---|---|---|---|
| λ | λ dsDNA | 0.13nM | 1M KCl + 10mM Tris + 0.1mM EDTA (pH 8.0) | 1M KCl | SiN (CDB) | (+)300mV | Elements e1b (20 kHz) | Cis-trans | doi:10.5518/1795 |
| 2x2 | 170nm^2 2x2 Origami Nanostructure | 0.5nM | 100mM KCl + 0.01% Triton-X + 10mM Tris + 1mM EDTA (pH 8.0) | 100mM KCl + 50% (w/v) PEG 35kDa | Pipette | (-)300mV | Molecular Devices MultiClamp 700B (100 kHz) | Cis-trans | doi:10.5518/1198 |
| 3kbp | 3kbp dsDNA | 1nM | 100mM KCl | 100mM KCl + 50% (w/v) PEG 35kDa | Pipette | (-)500mV | Molecular Devices MultiClamp 700B (100 kHz) | Cis-trans | doi:10.5518/1795 |
| 7kbp | 7kbp dsDNA | 1nM | 100mM KCl | 100mM KCl + 50% (w/v) PEG 35kDa | Pipette | (-)500mV | Molecular Devices MultiClamp 700B (100 kHz) | Cis-trans | doi:10.5518/1795 |
| AAV9 | AAV9 | 1.1pM | 2M LiCl | 2M LiCl | SiNx | (-)100mV | Elements Nanopore Reader 10 MHz (1 MHz) | Cis-trans | doi:10.5518/1795 |
| Nanostar | 12nm AuNS | 0.01079nM | 50mM KCl + 0.01% Triton-X + 10mM Tris + 1mM EDTA (pH 8.0) | 10mM KCl + 50% (w/v) PEG 35kDa | Pipette | (-)700mV | Molecular Devices MultiClamp 700B (100 kHz) | Cis-trans | doi:10.5518/1335 |
| Ribosome | Ribosome | 10nM | 100mM KCl + 10mM EDTA | 100mM KCl + 50% (w/v) PEG 35kDa | Pipette | (-)500mV | Molecular Devices MultiClamp 700B (100 kHz) | Cis-trans | doi:10.5518/1795 |
| 7kbp (Cell) | 7kbp dsDNA | 0.5nM | 137.9mM NaCl + 2.67mM KCl + 1.4mM K2PO4 + 8.09mM Na2HPO4 | Intracellular environment (undefined) | Pipette | (-)500mV | Molecular Devices MultiClamp 700B (100 kHz) | Cis-trans | doi:10.5518/1512 |
| β-galactosidase | β-galactosidase | 1μM | 10mM KCl + 14mM Octyltetraglycol + 100mM Ammonium acetate + 0.4mM K2PO4 + 30mM NaCl + 10mM Na2HPO4 (pH 8.0) | 100mM KCl + 50% (w/v) PEG 35kDa | Pipette | (-)700mV | Molecular Devices MultiClamp 700B (100 kHz) | Cis-trans | doi:10.5518/1795 |
| No Analyte (PEG) | - | - | 100mM KCl | 100mM KCl + 50% (w/v) PEG 35kDa | Pipette | (-)500mV | Molecular Devices MultiClamp 700B (100 kHz) | N/A | doi:10.5518/1251 |
| No Analyte (KCl) | - | - | 100mM KCl | 100mM KCl | Pipette | (-)500mV | Molecular Devices MultiClamp 700B (100 kHz) | N/A | doi:10.5518/1251 |
| 30nm AgNP (Reverse) | 30nm AgNP | 0.2237nM | 20mM KCl + 25% (w/v) PEG 35kDa | 20mM KCl + 2mM sodium citrate solution | Pipette | (+)200mV | Molecular Devices MultiClamp 700B (100 kHz) | Trans-cis | doi:10.1039/D4FD00143E |

**Table SI. Experimental details of the twelve traces used in this work.**

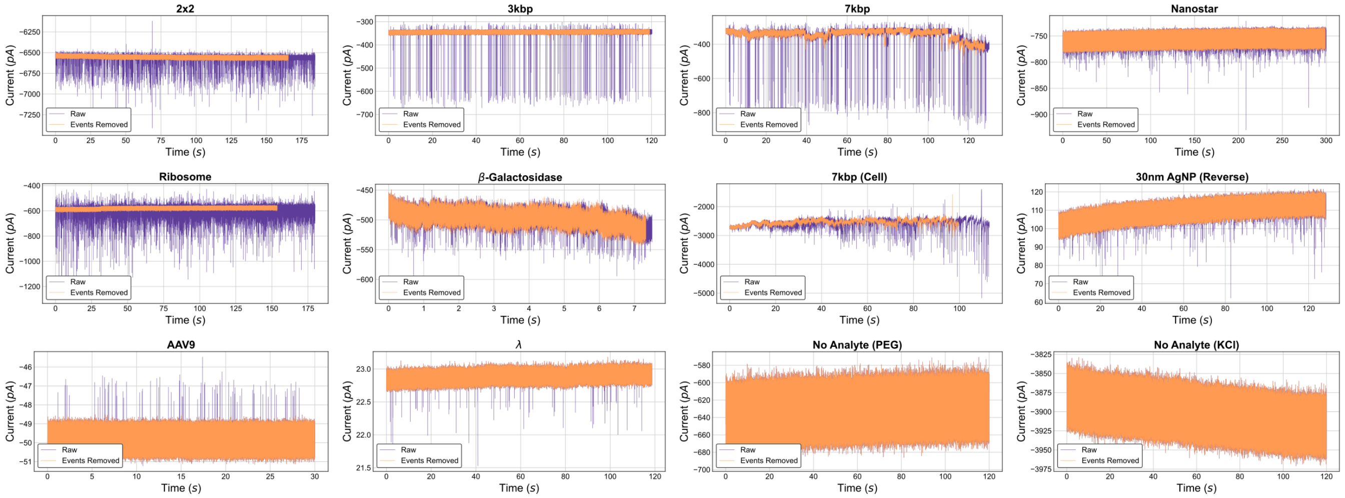


**Fig. S1. The twelve traces before and after event removal.**

#### *I B. Cumulative Distribution Function*

The cumulative distribution function (CDF) was computed to assess deviations in distribution between the generated noise (with and without generated events) and the real trace (with and without real events). This analysis was repeated independently for each trace and for noise generated using the composite noise model with two, three, and four regimes.

Nonlinear detrending was applied to both the real and generated traces using the method described in ref 1. To ensure fair comparison and account for removal artefacts and alignment differences, only the values within the generated amplitude range were evaluated.

CDFs were computed for both the generated and real distributions. The real CDF was linearly interpolated over the amplitude support for the generated CDF to enable pointwise comparison. The similarity between the distributions was assessed using the Kolmogorov-Smirnov (KS) statistic,[3] Earth Mover’s Distance (EMD) via the Wasserstein metric,[4] and the pointwise error between the CDFs.

#### *I C. Evaluation of Reconstructed Noise*

The reconstructed noise evaluation assessed the similarity between each events-removed trace, including truncated variants, and its reconstructed counterpart. This analysis was repeated across all composite noise models generated using two, three, and four regimes.

Evaluation was performed independently for each trace and each regime count, mirroring the distributional, structural, and qualitative analyses established in ref 1, including:

(i) Power spectral density (PSD) fit comparisons to evaluate the accuracy of the optimised composite fit, with the individual regimes and sum of squared logarithmic error (SSLE) loss additionally reported;

(ii) PSD comparisons to assess spectral agreement, using the Spectral Angle Mapper (SAM)[5] as a similarity metric;

(iii) CDF comparisons to evaluate distributional similarity, using the KS statistic and EMD (SI Sec. I B);

(iv) Detrended Fluctuation Analysis (DFA)[6] and Multifractal Detrended Fluctuation Analysis (MF-DFA)[7] to assess scaling and dependence, quantified using the $R^2$ score;

(v) Time-series comparisons to qualitatively assess overall similarity;

(vi) Zoomed, mean-subtracted time-series views at representative event scales to inspect local fidelity across important scales.

Comparative performance between regime counts was evaluated using DFA $R^2$, PSD SAM, CDF KS, and MF-DFA $R^2$. Each statistic was normalised to a common similarity scale with higher values indicating greater similarity. A composite statistic was then calculated as the mean of the normalised statistics and used to determine the best-performing regime count independently for each trace. For the optimal regime count, the corresponding $\alpha$ values and dominant frequency ranges were additionally compared across regimes, with dominance at each frequency defined as the regime contributing the greatest spectral power.

#### *I D. Baseline Assessment*

An iterative baseline fitting procedure was conducted to quantify the baseline contribution for each full-length trace in the presence of broadband spectral deviations, thereby supporting accurate reconstruction. This analysis was repeated for noise generated using the composite noise model with two, three, and four regimes, and for each real trace against itself to provide a reference comparison (SI Sec. I E).

The PSD of the events-removed trace was computed using the method detailed in ref 1, with the window size set to the full trace length, providing spectral support from the minimum non-zero frequency to the Nyquist limit. This full-support PSD was used as the reference. To estimate the frequency support of events, the single-pass extraction procedure used for event reconstruction and augmentation was applied to the raw trace (SI Sec. I A). The 2.5th percentile of event durations defined the maximum frequency at which events could contribute. This limit was used to generate 100 logarithmically spaced segment sizes between the minimum spectral resolution and the maximum frequency associated with event contributions. The traces recorded without an analyte were assessed up to a segment size corresponding to a frequency of 100 Hz. For each segment size, a cubic spline was fitted to the real trace and added to the generated noise, after which the PSD of the reconstruction was computed over the same support as the reference.

To reduce estimator variance, both reference and reconstructed PSDs were aggregated into logarithmically spaced frequency bins with five bins per decade. Agreement was quantified using the $R^2$ score between the log-transformed band powers, consistent with conventional PSD interpretation. The optimisation was repeated over multiple independent realisations, with the number of runs increasing until the half-width of the normal-approximation 95% confidence interval for the mean $R^2$ at the best-performing segment size fell below 0.01. The segment size that maximised this mean score across runs was selected as the optimal baseline estimate.

#### *I E. Baseline Assessment Interpretation*

In the reference case (real vs. real), the baseline fitting procedure produces an initial stable period followed by a sharp monotonic decline in $R^2$ (Fig. S2), reflecting overshoot introduced by bandlimited addition of identical realisation noise and baseline up to each frequency. For identical realisation noise without the trend, an increase of $R^2$ occurs up until the support of the trend is surpassed, followed by an identical gradient decline. The decline has a larger y offset, reflecting the reduced overshoot. When a different realisation is compared, as with our experiments, only the gradient of the decline is distinct, as less additional overshoot is introduced. When comparing different realisation noise of varying variance, scaling exponent, or bandlimited divergences, similar modifications to the slope and offset of the monotonic region are present. In all cases where the comparison lacks the trend, the initial increase is present and correctly identifies the trend support.

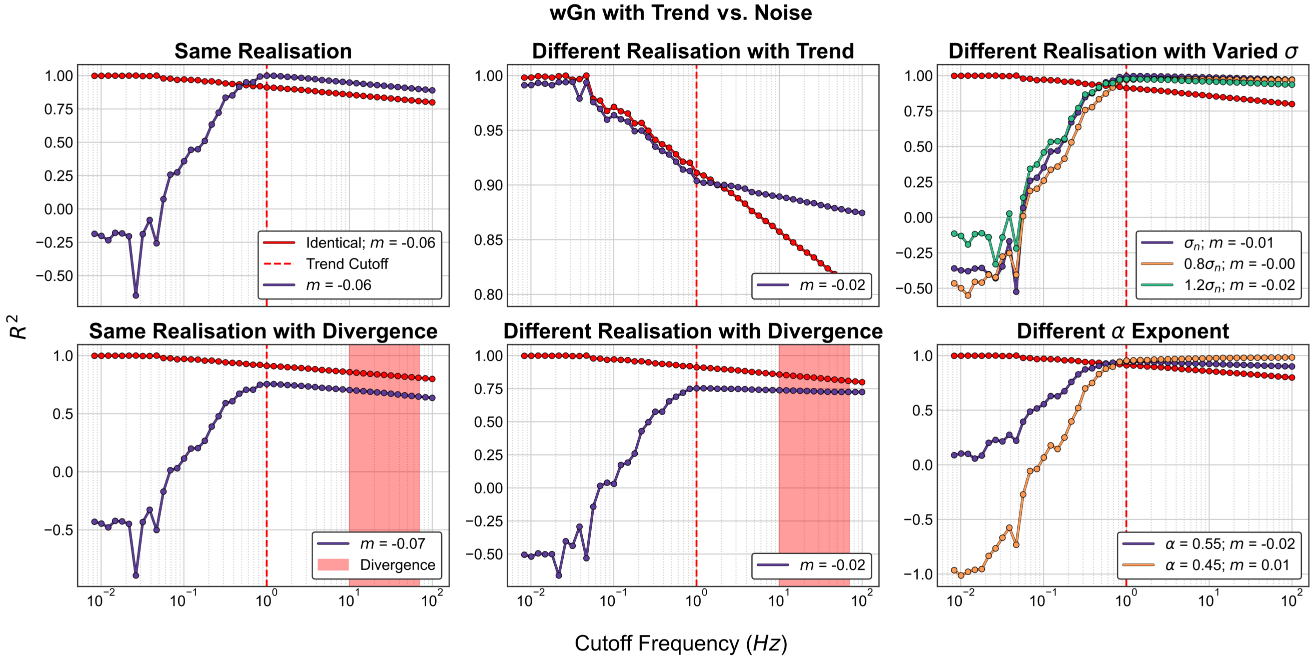


**Fig. S2. The baseline fitting procedure applied to different comparison conditions where each condition is optimised against white Gaussian noise (wGn) with a 1 Hz trend. In each panel, the red circles provide the real vs. real reference case, the red dashed line shows the trend frequency, while red shading indicates a bandlimited divergence. The title of each panel denotes the comparison condition, with coloured circles showing the resulting optimisation. Here, $m$ denotes the gradient of the monotonic region, $\alpha$ the scaling exponent, and $\sigma$ the noise standard deviation.**

#### *I F. Reconstruction Loss and Distributional Loss*

To evaluate event reconstruction and augmentation, a complementary set of reconstruction and distributional loss metrics was established. These metrics guided methodological selection and validated algorithmic performance, while the reconstruction loss metrics served as the principal criteria for selecting the number of representative vectors ($k$).

Reconstruction loss was quantified using four metrics: (i) Pearson correlation coefficient, (ii) cosine similarity, (iii) mean absolute error expressed in units of noise $\sigma$ (MAE ($\sigma$)), and (iv) amplitude relative error between peak amplitudes (AmpRE). During representative vector optimisation (Main Text Sec. III B 1), metric values were computed between each real and reconstructed event at their maximum cross-correlative alignment (SI Sec. III A 1).

Distributional loss was assessed across three discrete event features: amplitude, area, and duration, as well as two-dimensional Uniform Manifold Approximation and Projection (UMAP)[8] embeddings of real and generated event populations. In all cases, distributional loss was computed with the addition of reconstructed noise segments to each generated event (Main Text Sec. III A). One-dimensional discrete-feature EMDs were computed via the Wasserstein metric, while joint three-dimensional discrete-feature and two-dimensional UMAP EMDs were computed using optimal transport with Euclidean distance as the ground metric.[4] All distributions were independently z-score normalised prior to EMD calculation to enable direct comparison across metrics.

#### *I G. Event Reconstruction Component Evaluation*

Component evaluation was conducted on the ten traces containing events to identify a generalised combination of event vector normalisation and dimensionality reduction for event reconstruction. As these components operate sequentially, candidate configurations were evaluated through the complete reconstruction procedure as described in Main Text Sec. III B 1.

Event vector normalisation was performed to mitigate scale-induced bias throughout the reconstruction procedure, including dimensionality reduction and representative vector calculation. For each trace, one duration and one area-related normalisation method were applied to every event per experimental configuration. All combinations were trialled, with both application orderings evaluated where applicable.

Duration normalisation methods:

- (i) Zero padding to the maximum event duration (Pad Duration);
- (ii) Linear interpolation to the maximum event duration (Linear Duration);
- (iii) Cubic spline interpolation to the maximum event duration (Spline Duration).

The maximum event duration was used to avoid truncation artefacts and ensure complete event representation. Preliminary evaluation ruled out Pad Duration normalisation due to substantially lower reconstruction fidelity.

Area-related normalisation methods:

- (i) Amplitude scaling to the maximum event amplitude (Scale Amplitude);
- (ii) Area scaling to the maximum event area (Scale Area);
- (iii) Amplitude normalisation using the absolute maximum amplitude (Amplitude);
- (iv) Area normalisation using the Simpson’s rule integral of the absolute vector (Area);
- (v) Frequency-domain normalisation using the maximum spectral component (Fourier);
- (vi) Energy normalisation using the sum of squared amplitudes (Energy);
- (vii) Min-max normalisation to $[0, 1]$ or $[-1, 0]$ depending on event polarity (Min-Max);
- (viii) Matrix normalisation using the $\ell_2$ norm (Matrix);
- (ix) Z-score normalisation (Z);
- (x) Iterative template normalisation where vectors were iteratively projected onto an evolving featurewise mean template over ten iterations (Iterative Template);
- (xi) Iterative correlation normalisation where vectors were iteratively aligned and projected based on cross-correlation with an evolving featurewise mean template over ten iterations (Iterative Correlation).

Area-related normalisations requiring a reference value were performed with respect to the corresponding population maximum, while the iterative methods were applied only following duration normalisation.

Preliminary evaluation also ruled out Z normalisation due to artefacts introduced during effective inverse normalisation.

Dimensionality reduction was applied to enhance clustering performance by mitigating the effect of the high-dimensional feature space given the comparatively low sample sizes. For each of the 36 normalisation configurations, the population of normalised event vectors was processed using either Principal Component Analysis (PCA) or UMAP. PCA was implemented with an increasing number of components until a 95% explained variance threshold was reached. Preliminary comparisons revealed negligible additional gain from increasing this threshold. UMAP was configured as detailed in Main Text Sec. III B 1, with the parameters determined through multi-stage hyperparameter tuning.

The resulting 72 candidate configurations were evaluated by aggregating event-specific reconstruction losses across all traces using the metrics described in SI Sec. I F. The four metric distributions were transformed to a common scale with higher values indicating better reconstruction performance and combined into a composite distribution. Configurations were subsequently ordered according to the median of the composite distribution. Trace-specific best-performing configurations were determined using the same procedure independently for PCA and UMAP. Comparative performance was then assessed across traces using both reconstruction and distributional loss metrics for the overall and trace-specific best-performing configurations.

#### *I H. Evaluation of Reconstructed Events*

The reconstructed events evaluation assessed the similarity between each extracted event population and its reconstructed counterpart generated using the event reconstruction procedure (Main Text Sec. III B 1).

This analysis was performed independently for each of the ten traces containing events using the reconstruction and distributional loss metrics described in SI Sec. I F, together with structural and qualitative analyses of the reconstruction procedure and resulting populations. Distributional loss comparisons were performed after reconstructed noise segments were added to each reconstructed event (Main Text Sec. III A). The following approaches were used:

(i) Event-specific reconstruction losses, stratified by assigned cluster, to assess event- and cluster-specific fidelity;

(ii) Aggregated reconstruction loss curves across cluster number ($k$) to assess optimisation stability and diminishing returns, with geometric elbows identified for each metric;

(iii) Latent-space projections in the two dimensions with the largest variance, stratified by assigned cluster, to assess cluster structure and separation, with separation quantified using the Silhouette score;[9]

(iv) Amplitude, area, and duration distributions of real and reconstructed populations, stratified by assigned cluster, to assess discrete-feature distributional fidelity, with differences quantified using EMD;

(v) UMAP projections of real and reconstructed populations to assess preservation of multivariate event structure, with distributional differences quantified using EMD;

(vi) Cluster-stratified event vectors throughout the cluster-wise renormalisation procedure, together with the resulting representative vectors, to qualitatively assess cluster-specific shape coherence and representative vector fidelity, with cluster population sizes and mean assignment probabilities reported;

(vii) Randomly selected events and their reconstructed counterparts, including the addition of reconstructed noise, assessed separately for each assigned cluster, to qualitatively assess event-scale reconstruction fidelity in the presence of noise.

#### *I I. Event Augmentation Component Evaluation*

Component evaluation across the ten traces containing events was used to establish a generalised combination of scaling-feature density estimation and rejection sampling for event augmentation. Given that these components both contribute to the fidelity of the sampled scaling-feature distributions, candidate configurations were evaluated through the complete augmentation procedure described in Main Text Sec. III C 1.

Scaling-feature density estimation was performed to enable probabilistic sampling of event durations and areas, thereby supporting augmentation through effective inverse normalisation of representative vectors (Main Text Sec. III B 1). For each trace, density estimates were fitted independently to the original bivariate distributions of absolute area and duration after log transformation, both globally and within each of the $k$ clusters. Three approaches were evaluated: Gaussian Mixture Models (GMMs),[10] Dirichlet Process GMMs (DP-GMMs),[11] and Kernel Density Estimates (KDEs).[12] GMMs were configured with full component covariance matrices, k-means++ initialisation, and up to 500 Expectation-Maximisation (EM)[13] iterations. The number of components was selected via the Bayesian Information Criterion (BIC),[14] constrained to 50 components or the available sample size. DP-GMMs employed a Dirichlet process prior (concentration = 0.01), while maintaining the same covariance structure, initialisation, and maximum EM iterations. KDEs were applied using Gaussian kernels with bandwidth selected using Scott’s Rule.[15]

Rejection sampling was employed to enable probabilistic sampling that balanced the accuracy of the global density estimates and the specificity of the cluster-specific density estimates. For each of the density estimation methods, three rejection sampling methods were evaluated, differing in their relative use of cluster-specific and global models. In Normal sampling, candidates were drawn from the global model and accepted according to the cluster-to-global log-likelihood ratio and a threshold derived from a uniform random variable. In Reverse sampling, candidates were drawn from the cluster-specific model and accepted according to the global-to-cluster log-likelihood ratio, tempered by a factor of 0.5. This favoured globally consistent candidates while retaining greater influence from the cluster-specific model. In Blended sampling, candidates were drawn from the global model as in Normal sampling, with acceptance governed by a weighted difference between the cluster-specific and global log-likelihoods. The weighting factor was dynamically adjusted based on cluster size, assigning more weight to the global model when the cluster was small, and more weight to the cluster-specific model when the cluster was large.

Each of the nine candidate configurations was evaluated first by drawing 10,000 samples from the latent-space GMM per trace, with the resulting cluster assignments used across configurations to generate the corresponding bivariate scaling-feature samples. Relative density dispersion and condition were calculated both globally and for each cluster. Real and sampled features were standardised using the corresponding real population or cluster, with covariance matrices estimated directly from the standardised real and sampled feature distributions. Relative density dispersion was defined as the square root of the ratio between the determinants of the sampled and real covariance matrices, while relative density condition was defined as the square root of the corresponding ratio of covariance matrix condition numbers. Global and cluster-specific values were subsequently aggregated across all traces. Augmented populations were then generated for each trace and configuration, with each population equal to the larger of the original population size and 1000 events. Distributional losses were then aggregated across all traces using the metrics described in SI Sec. I F.

#### *I J. Evaluation of Augmented Events*

The augmented events evaluation assessed the agreement between each extracted event population and the corresponding augmented population generated using the event augmentation procedure (Main Text Sec. III C 1).

This evaluation was performed independently for each of the ten traces containing events using scaling-feature sampling and distributional loss metrics, together with structural and qualitative analyses of the augmentation procedure and resulting populations. Scaling-feature sampling fidelity was evaluated using 10,000 samples generated from the latent-space GMM cluster assignments (SI Sec. I I), while augmented event populations contained the larger of 1000 events and the corresponding original population size. Distributional loss comparisons, as defined in SI Sec. I F, were performed after reconstructed noise segments were added to each augmented event (Main Text Sec. III A). The following approaches were used:

(i) Relative density dispersion and condition between the real and sampled scaling-feature distributions, evaluated globally and within each assigned cluster, to assess sampling fidelity;

(ii) Global and cluster-specific DP-GMM density estimates of the scaling-feature distributions, compared with the corresponding real distributions, to qualitatively assess scaling-feature density estimation, with global estimates shown using cumulative probability contours at levels from 0.1 to 0.9 and cluster-specific estimates shown using five contour levels;

(iii) Samples drawn from the latent-space GMM in the first two dimensions, stratified by assigned cluster and compared with the original latent space, to qualitatively assess preservation of the sampled shape distribution;

(iv) Amplitude, area, and duration distributions of real and augmented populations, stratified by assigned cluster, to assess discrete-feature distributional fidelity, with differences quantified using EMD;

(v) UMAP projections of real and augmented populations to assess preservation of multivariate event structure, with distributional differences quantified using EMD;

(vi) Randomly selected real and augmented events, including the addition of reconstructed noise, assessed separately for each assigned cluster, to qualitatively assess event-scale augmentation fidelity in the presence of noise.

#### *I K. Evaluation of Reconstructed and Augmented Traces*

The final evaluation assessed the similarity between each raw trace and its reconstructed and augmented counterparts. Complete traces were generated by combining reconstructed noise (Main Text Sec. III A) with either reconstructed (Main Text Sec. III B 1) or noiseless augmented (Main Text Sec. III C 1) events.

This procedure was conducted independently for each of the ten traces containing events and repeated for reconstructed noise generated using composite models containing two, three, and four regimes. To aid qualitative interpretability, a cubic spline was fitted to each events-removed trace using its previously optimised cutoff frequency and added to each reconstructed noise profile prior to summation (SI Sec. I D).

In the reconstruction condition, events were inserted at their original sample locations. In the augmentation condition, events were randomly positioned within the reconstructed noise without replacement. Where subsampling was required, Hare-Niemeyer apportionment[16] was used to preserve the original distribution of representative vector assignments in the augmented population subject to integer allocation.

Evaluation was performed independently for each trace and its six corresponding generated traces using the same distributional, structural, and qualitative evaluations described in SI Sec. I C items (ii)-(v). For the reconstruction evaluations, time-series views of three randomly selected events were additionally used to inspect event-scale fidelity. Comparative performance between regime counts was assessed as described in SI Sec. I C, with the best-performing regime count determined from the reconstruction evaluations.

In addition, Dynamic Time Warping (DTW)[17] was used to quantify structural alignment of each real trace with the reconstructed and augmented traces generated using the best-performing regime count, every other real trace, and itself. To ensure comparability across sampling rates and trace lengths, all traces were resampled to 100 kHz, truncated to the shortest common duration, and divided into five equal non-overlapping windows. For within-trace comparisons, each window was compared with the window offset by two positions with circular wrapping to provide a non-zero within-trace variability reference. DTW was implemented using the FastDTW algorithm,[18] with a radius of one and absolute distance as the local cost metric. For each window comparison, the DTW alignment cost (DTW-AC) was normalised by the corresponding warping path length, with the median across the five windows used for evaluation.

### II. Reconstructing Noise

#### *II A. Single-Regime Generation*

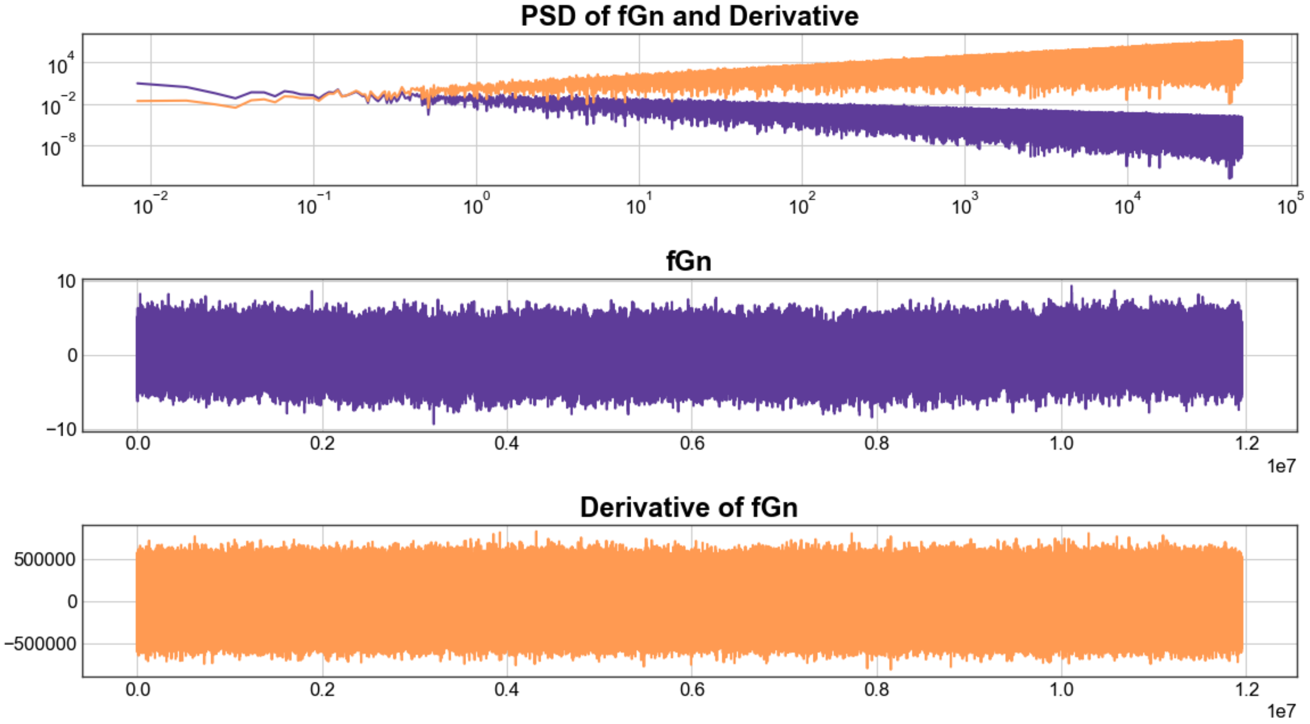


**Fig. S3. Fractional Gaussian noise (fGn) generated using the single-regime method and its derivative corresponding to differentiated fractional Gaussian noise (dfGn). The corresponding power spectral densities (PSDs) are shown above.**

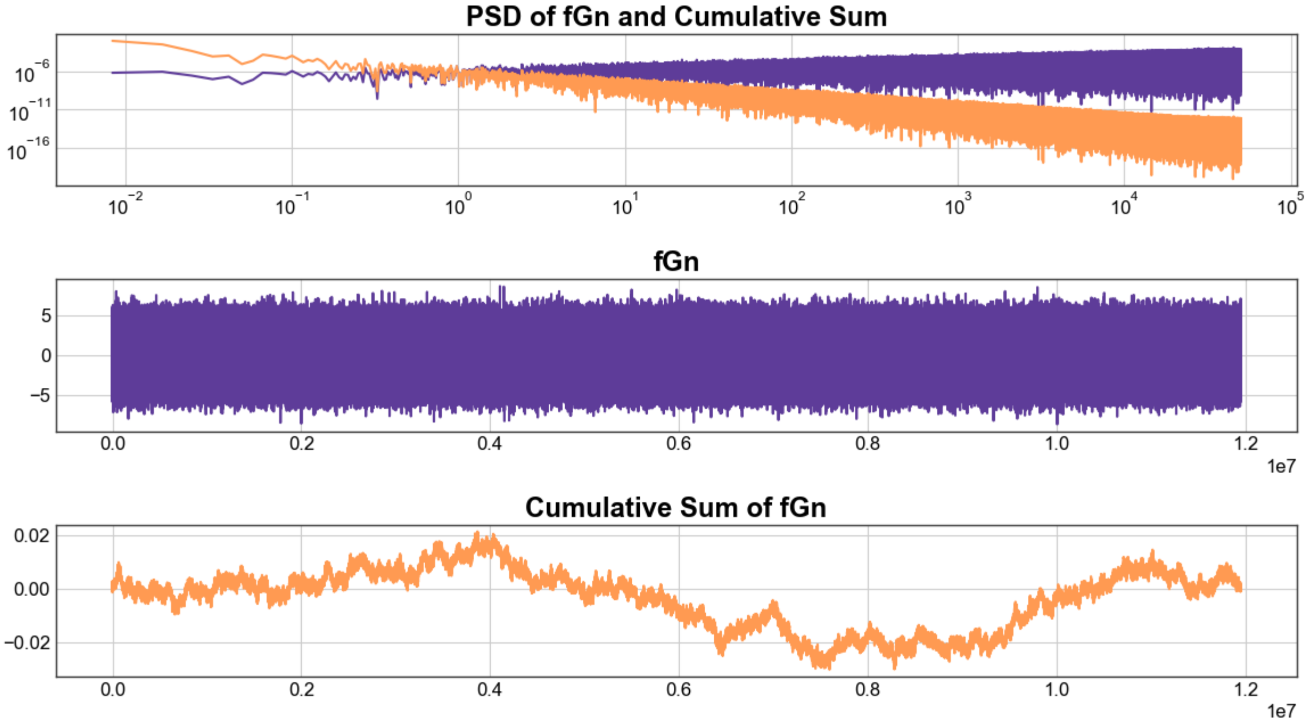


**Fig. S4. fGn generated using the single-regime method and its cumulative sum corresponding to fractional Brownian motion (fBm). The corresponding PSDs are shown above.**

### *II B. Multi-Regime Fitting*

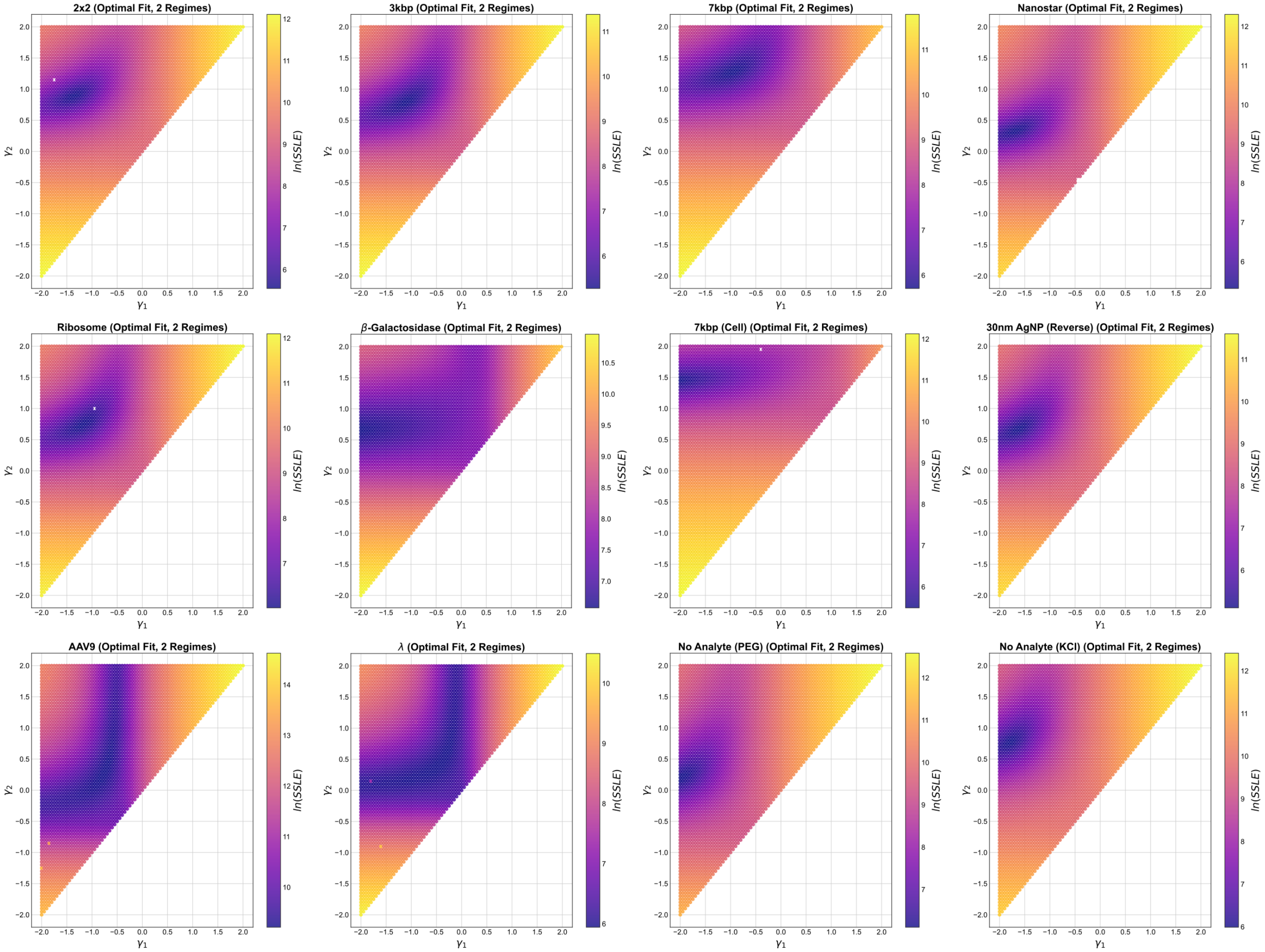


**Fig. S5. The loss landscape for the preliminary multi-regime fitting optimisation using grid search for two regimes. Colour indicates the natural logarithm of the sum of squared logarithmic error (SSLE).**

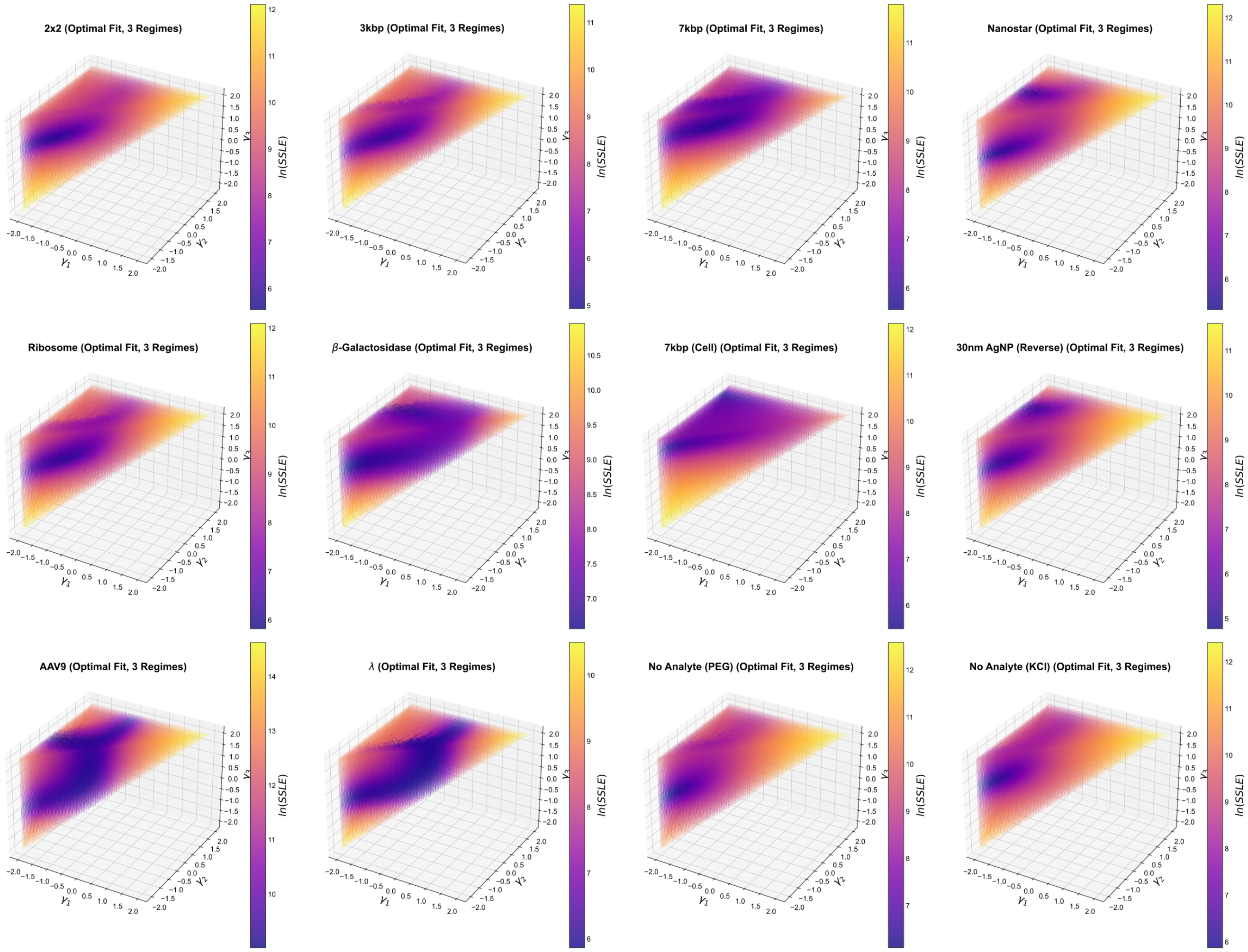


**Fig. S6. The loss landscape for the preliminary multi-regime fitting optimisation using grid search for three regimes. Colour indicates the natural logarithm of the SSLE.**

### *II C. Multi-Regime Generation*

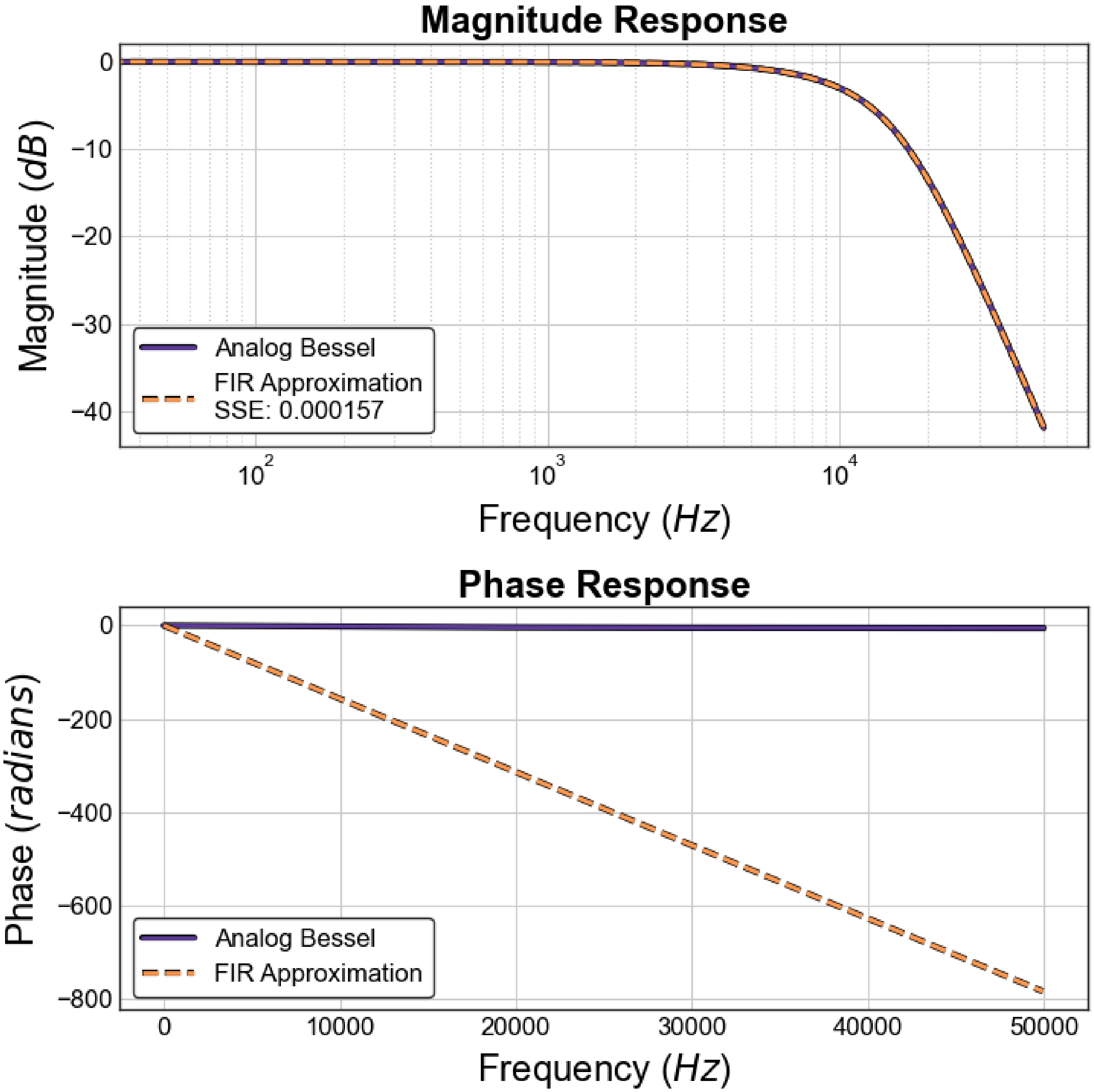



**Fig. S7. Bessel filter approximation using the window design method. Magnitude and phase responses are shown for the analogue Bessel filter and finite impulse response (FIR) approximation. The sum of squared error (SSE) between the magnitude responses is also reported.**

### *II D. Evaluation of Reconstructed Noise*

#### II D 1. Reconstruction Fidelity

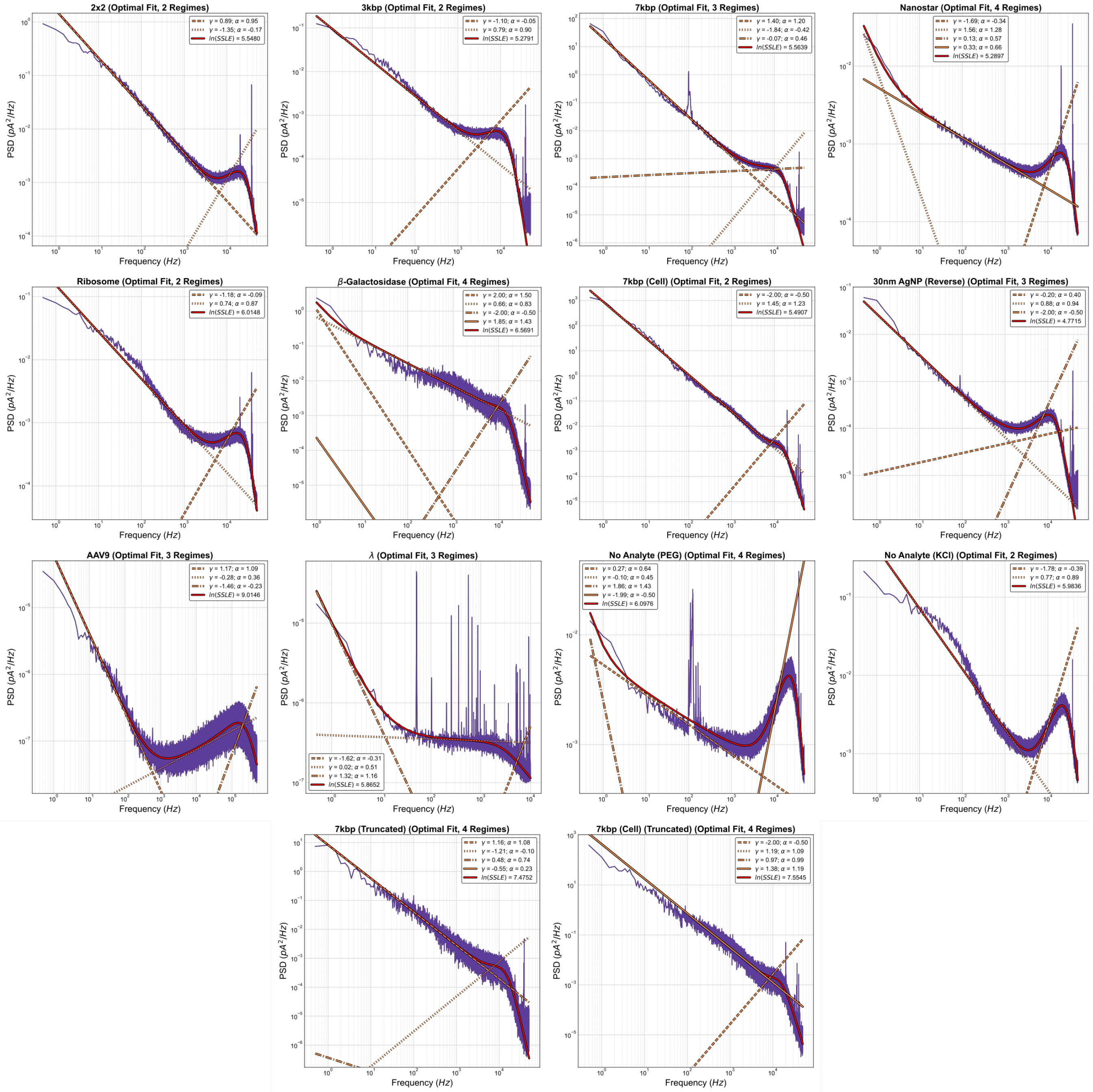


**Fig. S8. PSD for each trace with overlaid noise fitting results. In each panel, the red line corresponds to the optimised composite fit and the orange lines to the individual regimes. Methodology is provided in the Methods section of the supporting information.**

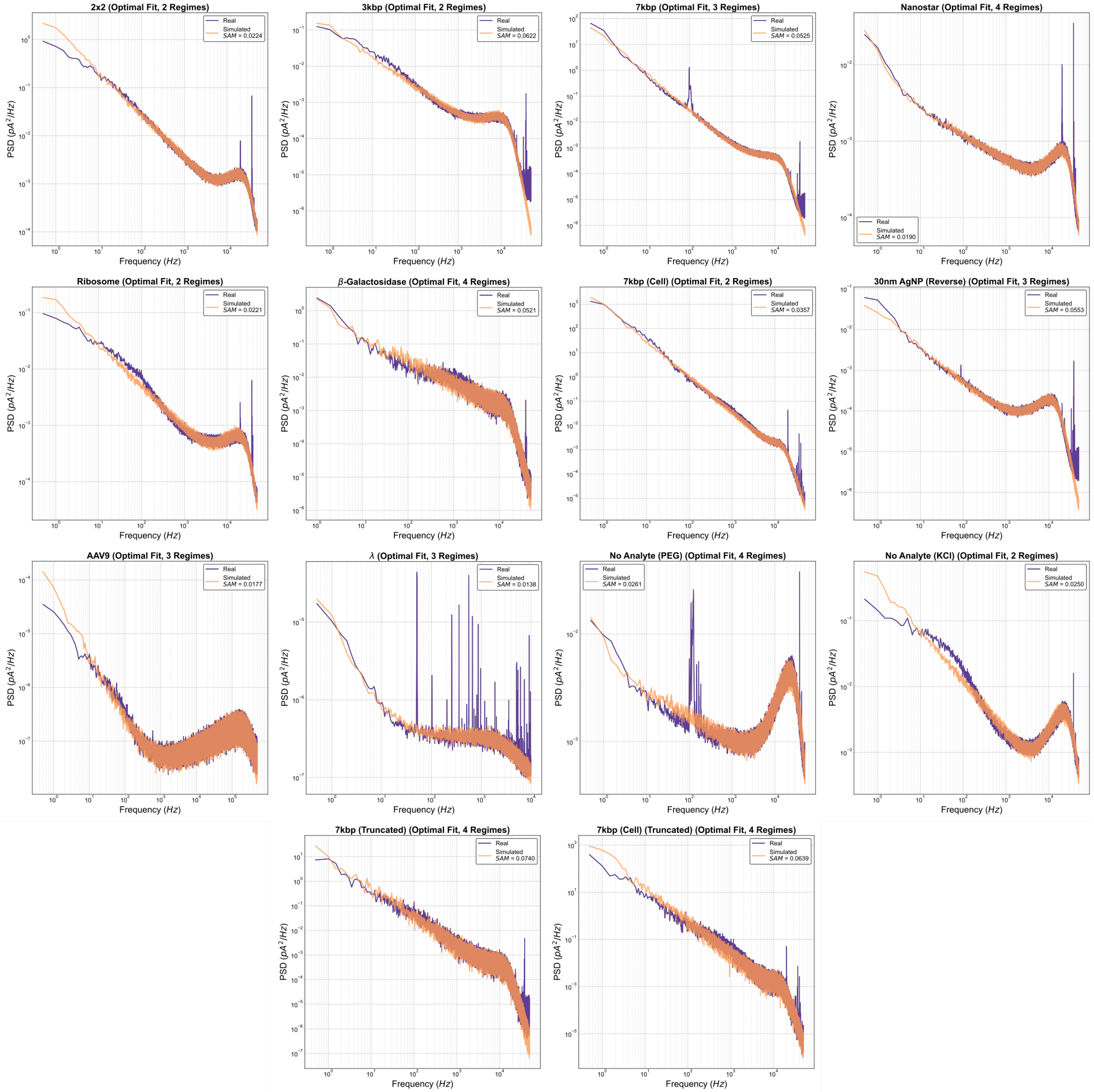



**Fig. S9. PSD for each trace with overlaid noise reconstruction results. Methodology is provided in the Methods section of the supporting information.**

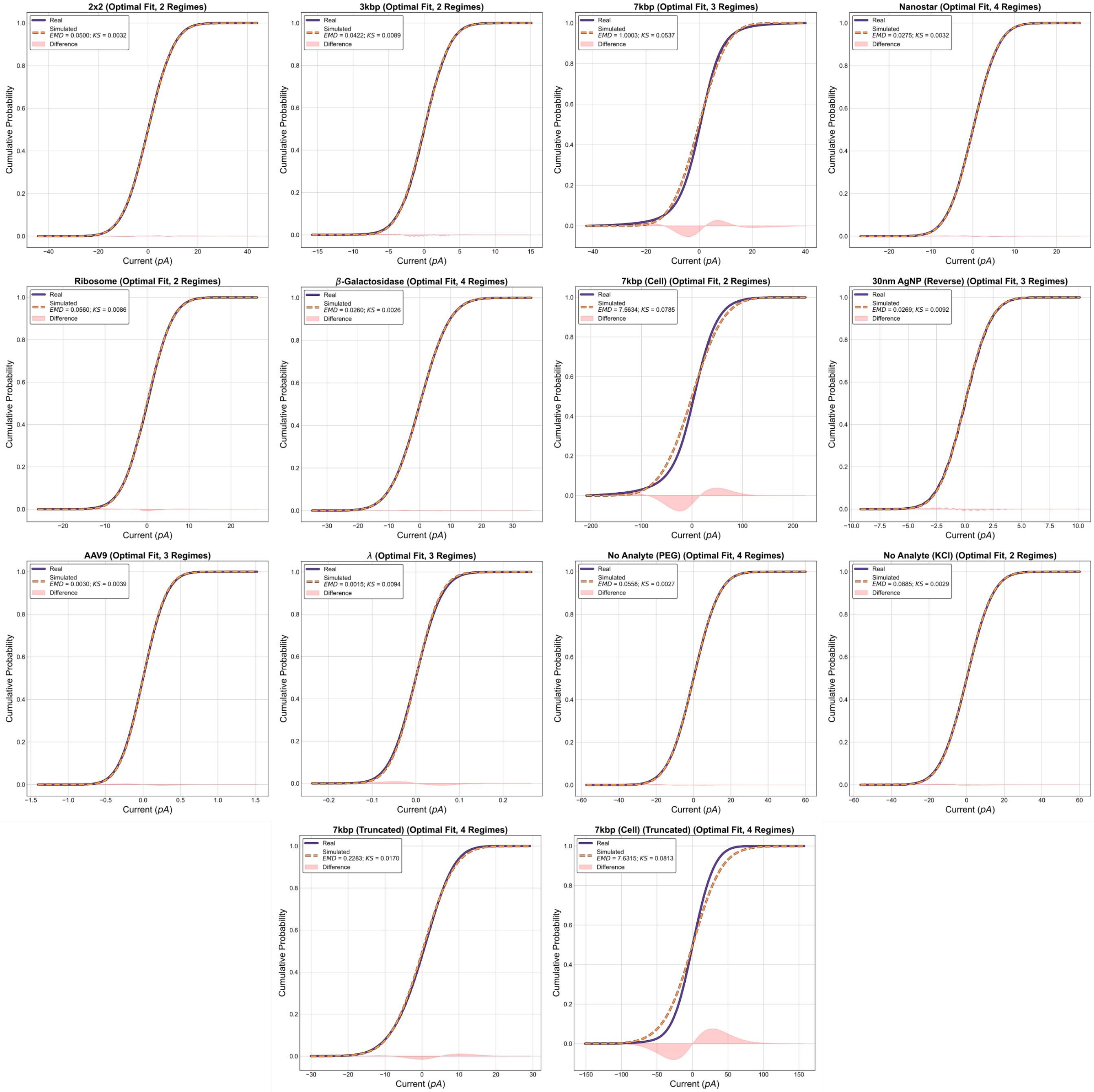


**Fig. S10. Cumulative distribution function (CDF) for each trace with overlaid noise reconstruction results. Methodology is provided in the Methods section of the supporting information.**

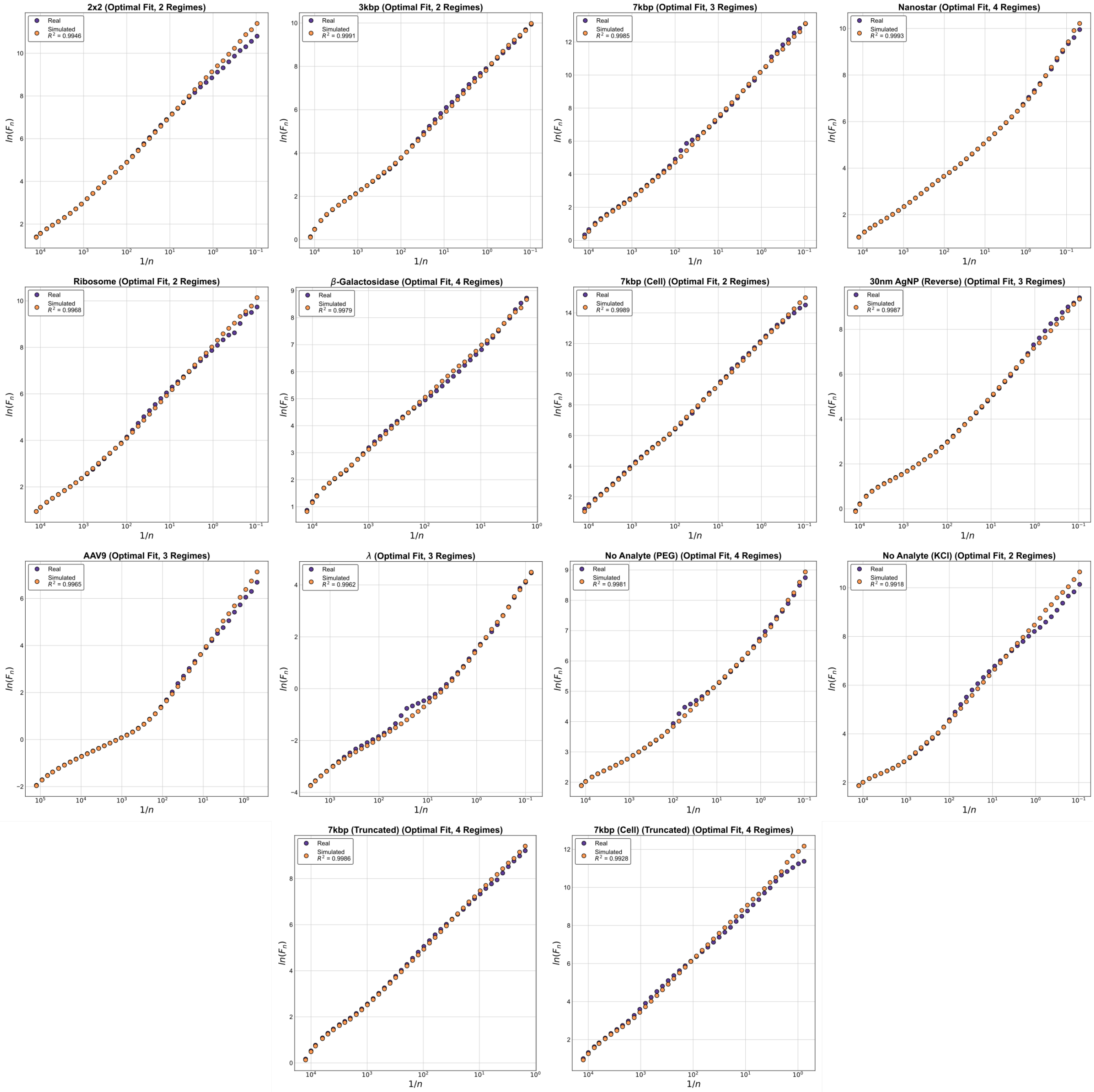



**Fig. S11. Detrended Fluctuation Analysis (DFA) for each trace with overlaid noise reconstruction results. Methodology is provided in the Methods section of the supporting information.**

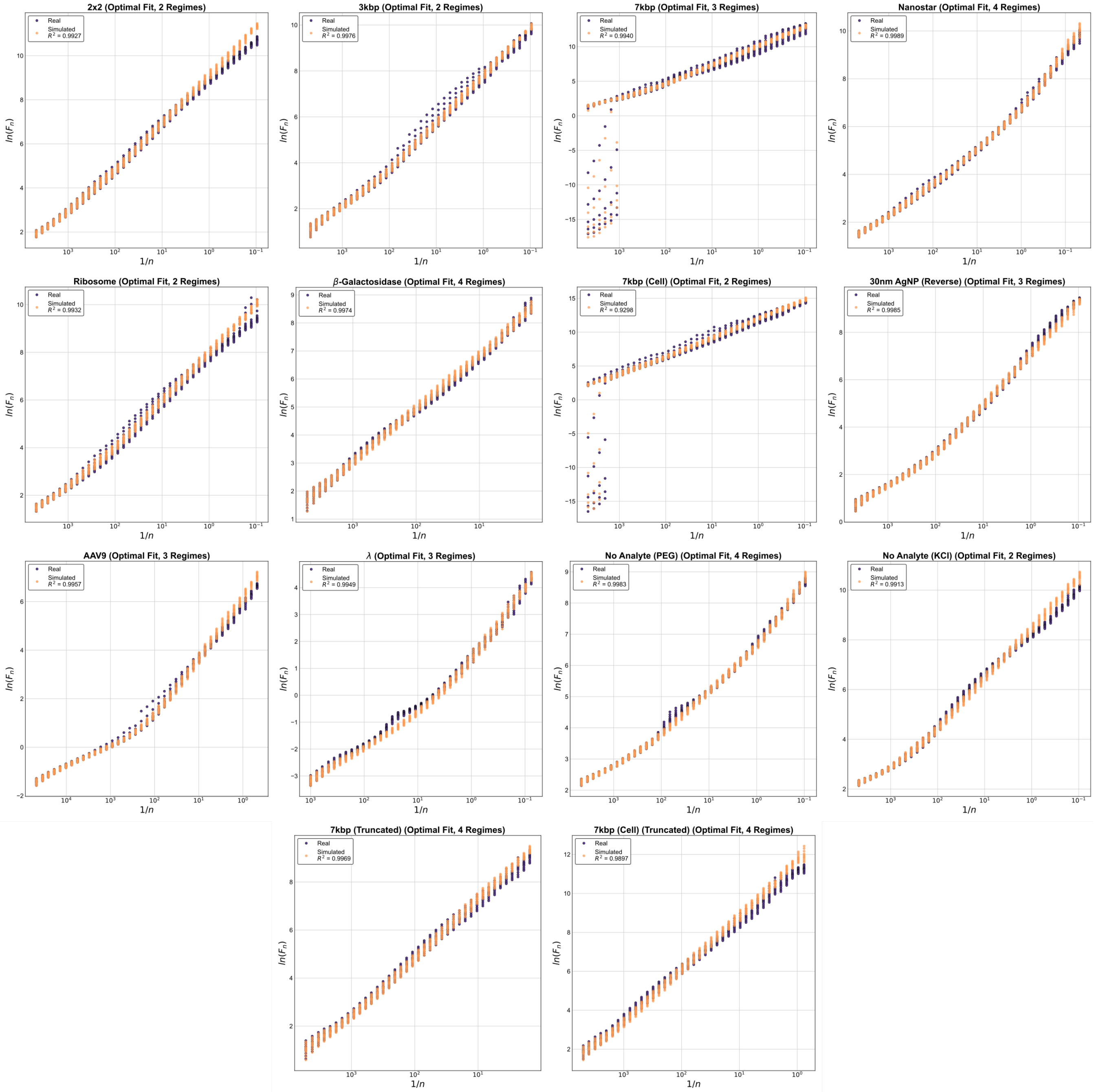


**Fig. S12. Multifractal Detrended Fluctuation Analysis (MF-DFA) for each trace with overlaid noise reconstruction results. Methodology is provided in the Methods section of the supporting information.**

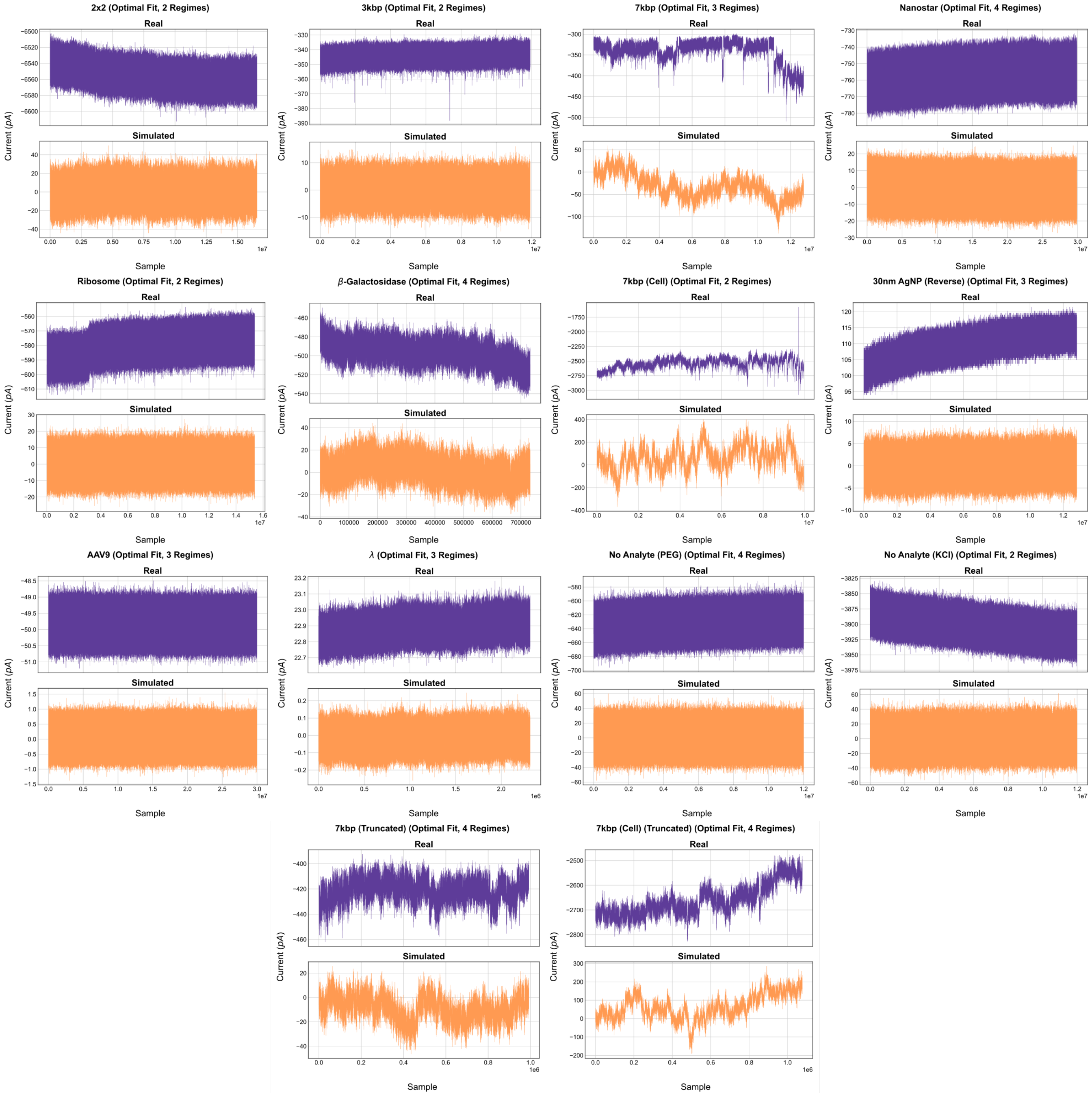


**Fig. S13. Time series for each trace and corresponding noise reconstruction results. Methodology is provided in the Methods section of the supporting information.**

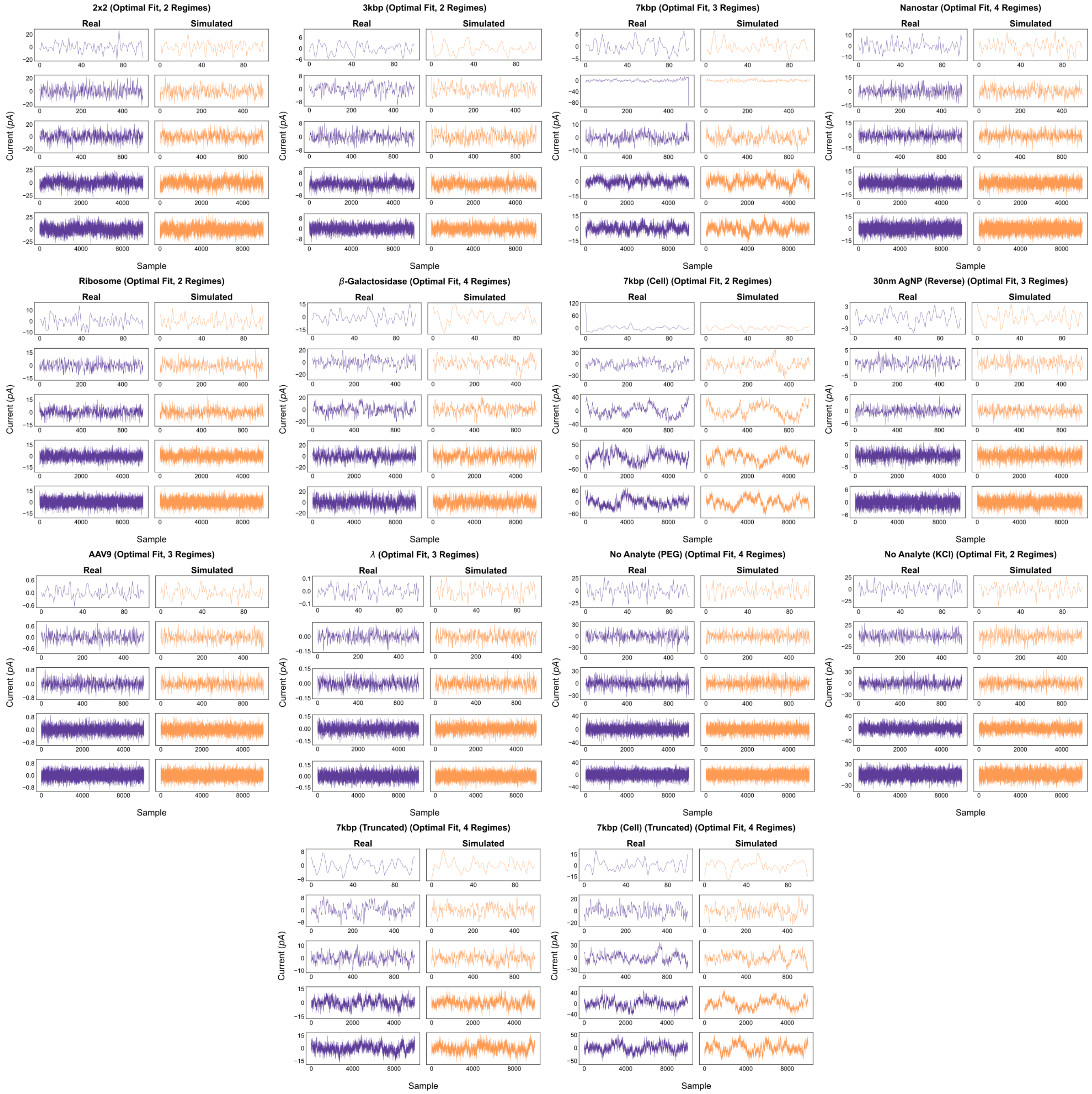


**Fig. S14. Time series for each trace and corresponding noise reconstruction results at representative event scales. Methodology is provided in the Methods section of the supporting information.**

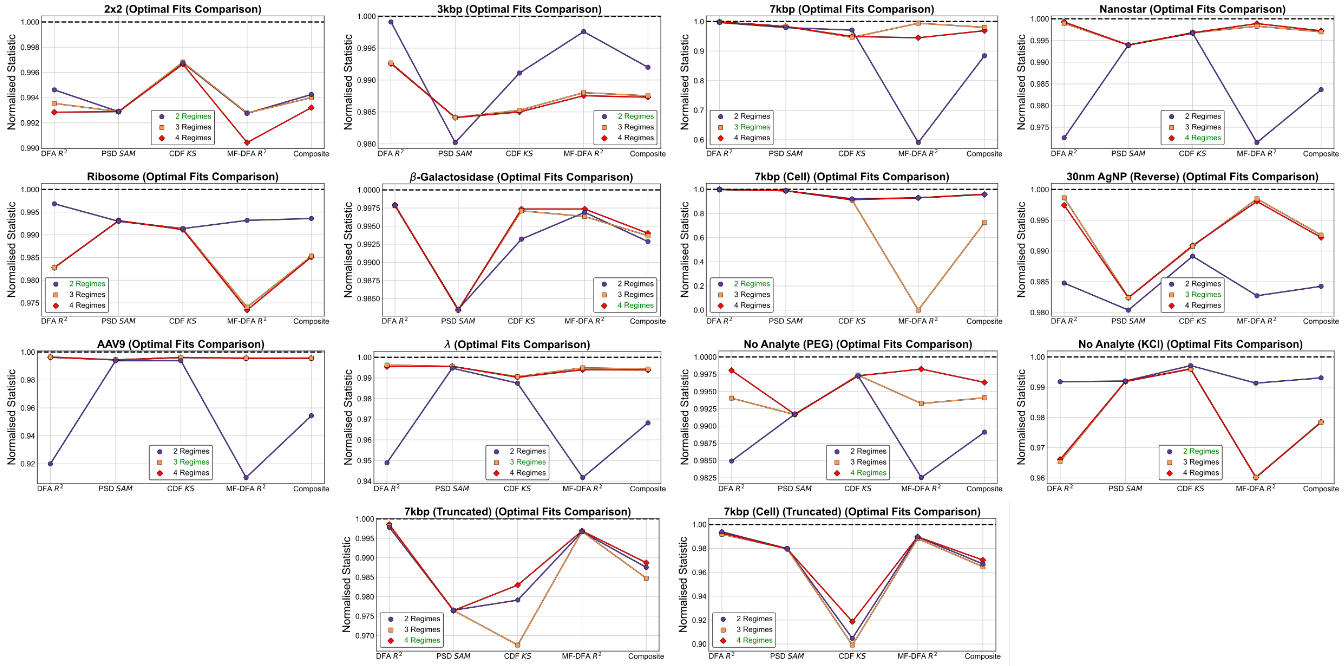



**Fig. S15. Normalised noise reconstruction statistics for the two, three, and four regime models for each trace. Methodology is provided in the Methods section of the supporting information.**

##### II D 2. Computational Performance

The composite model fitting and generation procedure demonstrated practical computational efficiency across traces using an AMD Ryzen 7 7800X3D processor. Two-regime fits completed in an average of 23.37 seconds with an average of 185 iterations, three-regime fits in 134.14 seconds with 536 iterations, and four-regime fits in 540.1 seconds and 1171 iterations. Generation took an average of 6.61 s, 9.06 s, and 11.89 s for two, three, and four regimes. Only three cases of four-regime fits reached the maximum number of iterations, two of which were optimally fit with fewer regimes, while the No Analyte (PEG) trace failed to reach the tolerance in the presence of severe line-frequency interference. In the AAV9 case, fitting took considerably longer due to the 1 MHz sampling rate, although this can be avoided with more aggressive subsampling.

##### II D 3. Practical Considerations and Future Improvements

The combination of computational efficiency and fitting accuracy results suggests several practical considerations. First, the importance of the autocorrelation function (ACF) criterion for the window size when using Welch’s method is limited, contingent on enough of the large-scale regime being captured. This is a benefit of the nonlinear parameterisation, where the crossover relationship between regimes aids in resolving the large-scale parameters, which is not the case for piecewise fitting. This may help reduce large-scale fitting bias, with masking of localised spectral artefacts following similar reasoning. Second, improvements could be made by utilising more aggressive high-frequency subsampling, given that the small-scale regimes were almost always accurately fitted. In practice, a higher-resolution PSD could be computed to increase the low-frequency resolution while limiting the higher frequencies to log spacing.

As discussed in our previous work, a limitation of this approach is its time invariance, whereas individual regime parameters can fluctuate over time in real nanopore data.[1] To enable such an extension to the model, these fluctuations would first need to be characterised to obtain distributional estimates of the regime parameters. While integrating these estimates into individual regimes would require extensions to the routines used here, this would enable the generation of noise profiles that sample from these parameter distributions, supporting augmentation scenarios. Separately, regime nonlinearities represent the most substantial limitation of the model. Reproducing these effects would require an extension of the regime model itself, including an explicit parameterisation of the nonlinear scaling behaviour. Given the presented results, spectral masking of the affected regions could be used to fit the composite fractional model, followed by a secondary correction step to reproduce the nonlinear scaling.

#### *II E. Baseline Assessment*

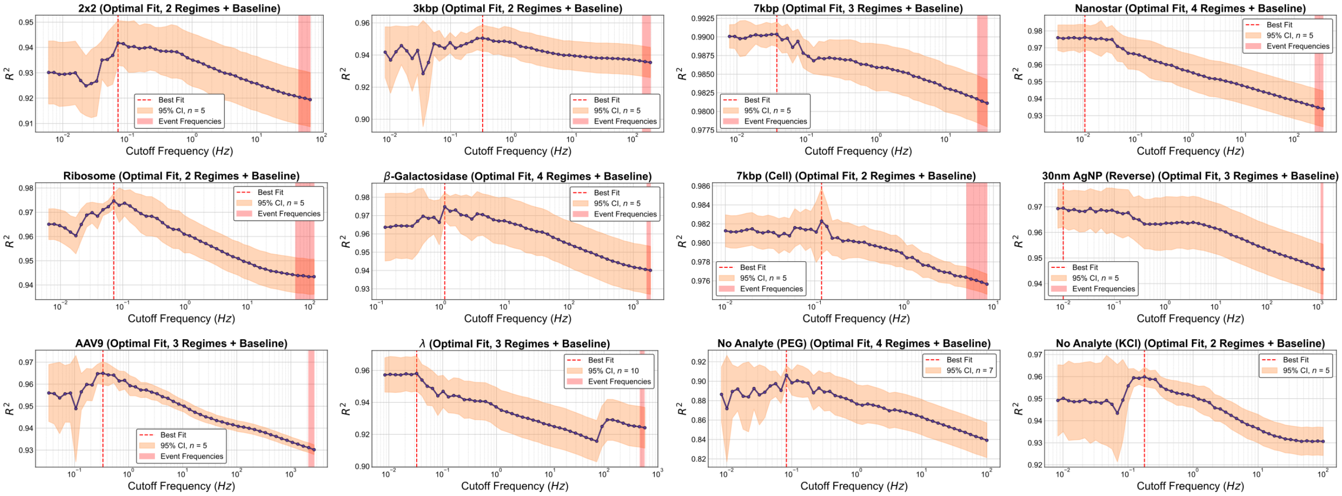


**Fig. S16. Baseline optimisation for each reconstructed noise profile against the corresponding trace. Here, *n* denotes the number of optimisation runs. Methodology is provided in the Methods section of the supporting information.**

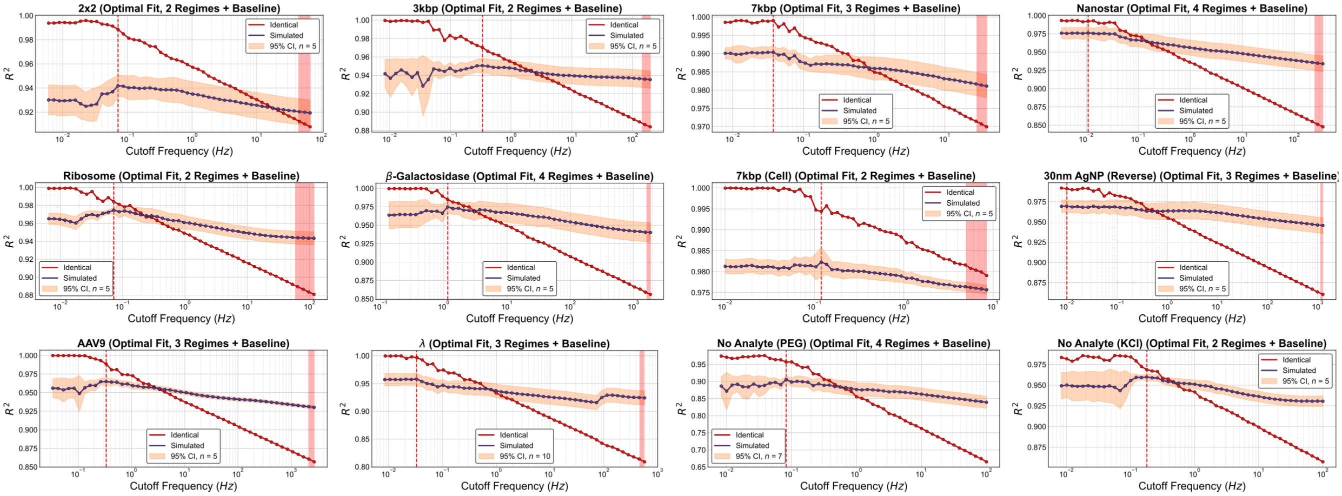


**Fig. S17. Baseline optimisation results corresponding to Fig. S16, with the real vs. real reference results additionally shown. Methodology is provided in the Methods section of the supporting information.**

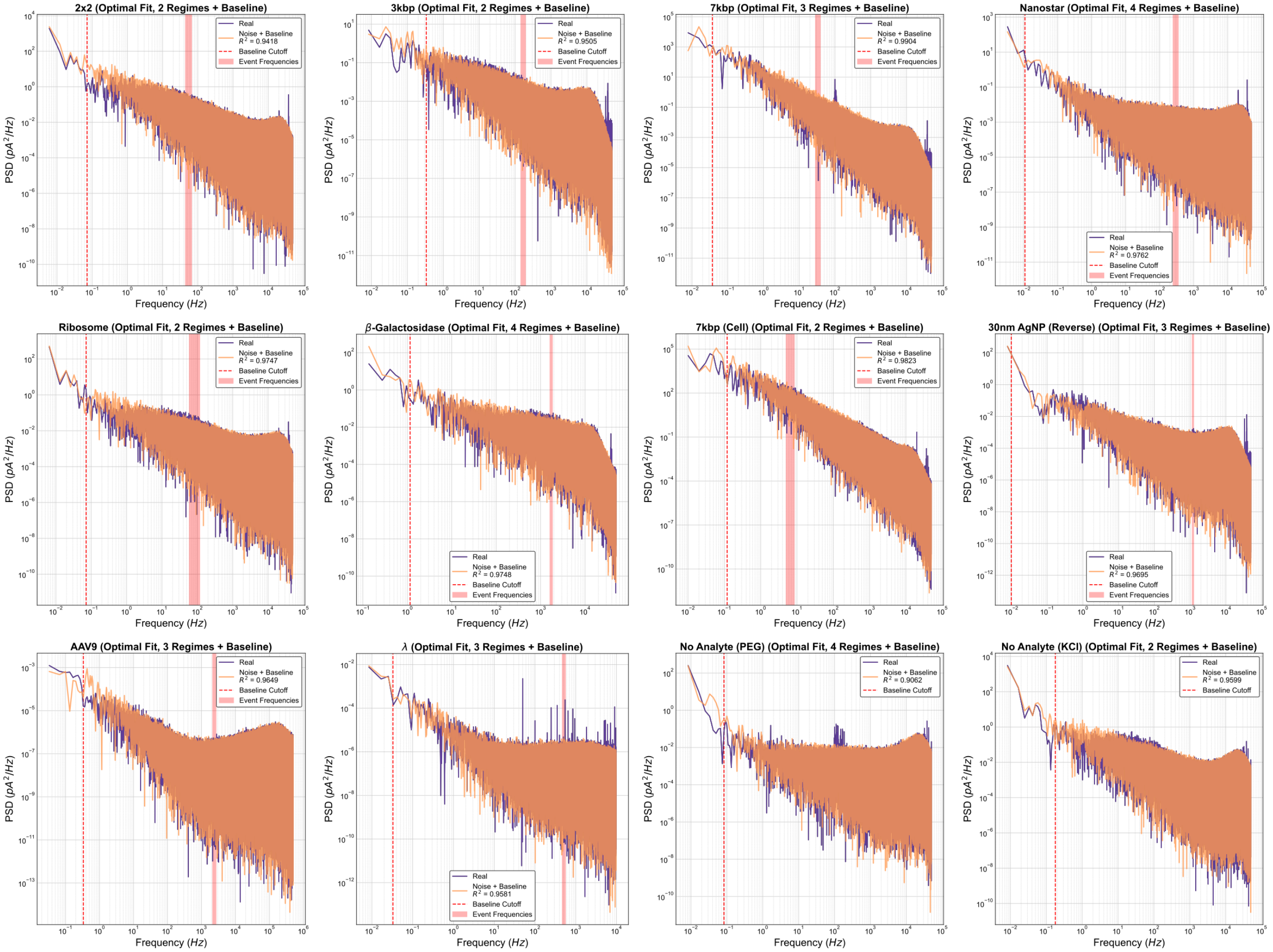


**Fig. S18. Full-support PSD for each trace with overlaid baseline assessment results. Methodology is provided in the Methods section of the supporting information.**

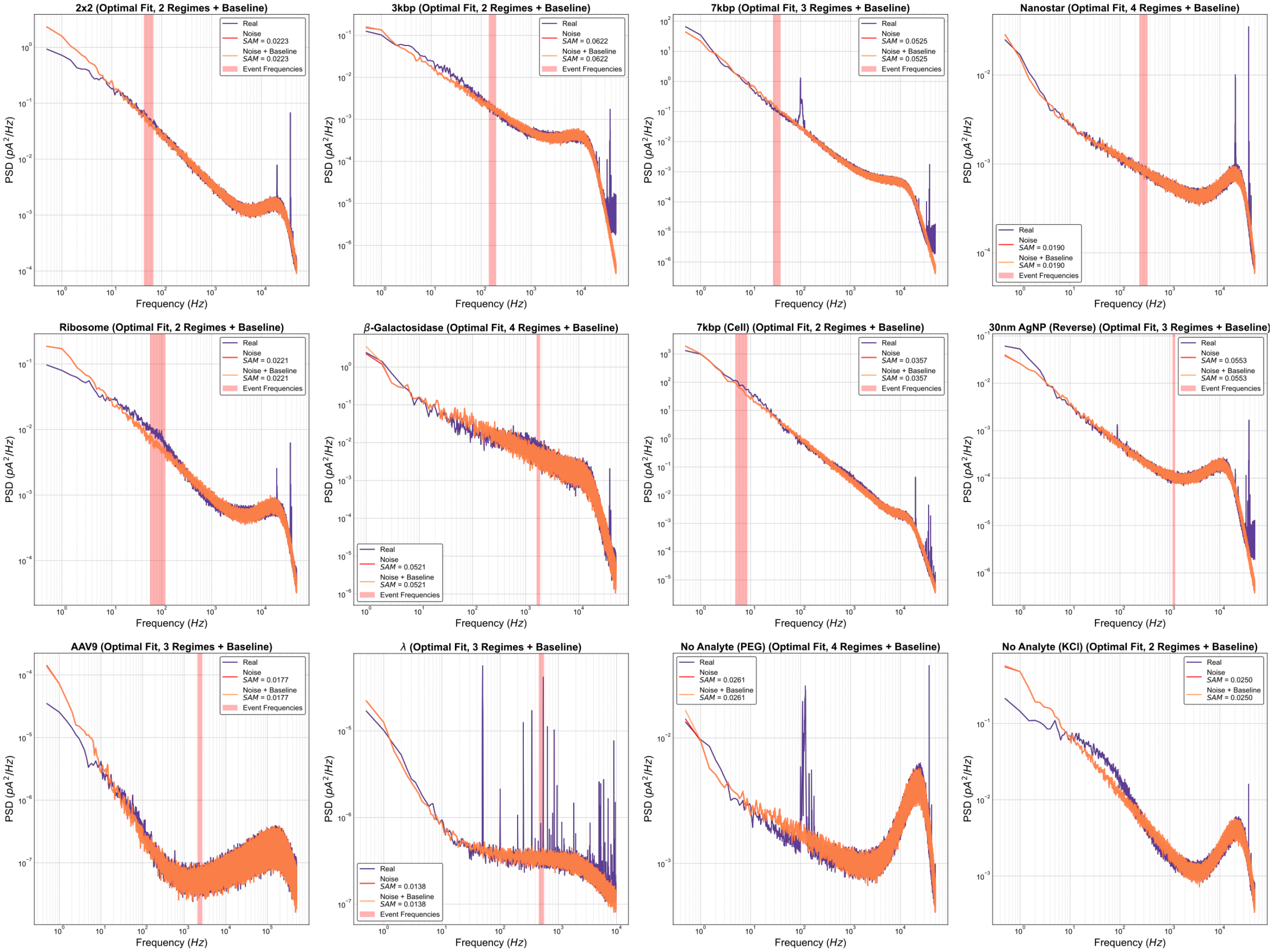


**Fig. S19. PSD for each trace with overlaid baseline assessment results. PSD estimation was performed as described for the evaluation of reconstructed noise in the Methods section of the supporting information.**

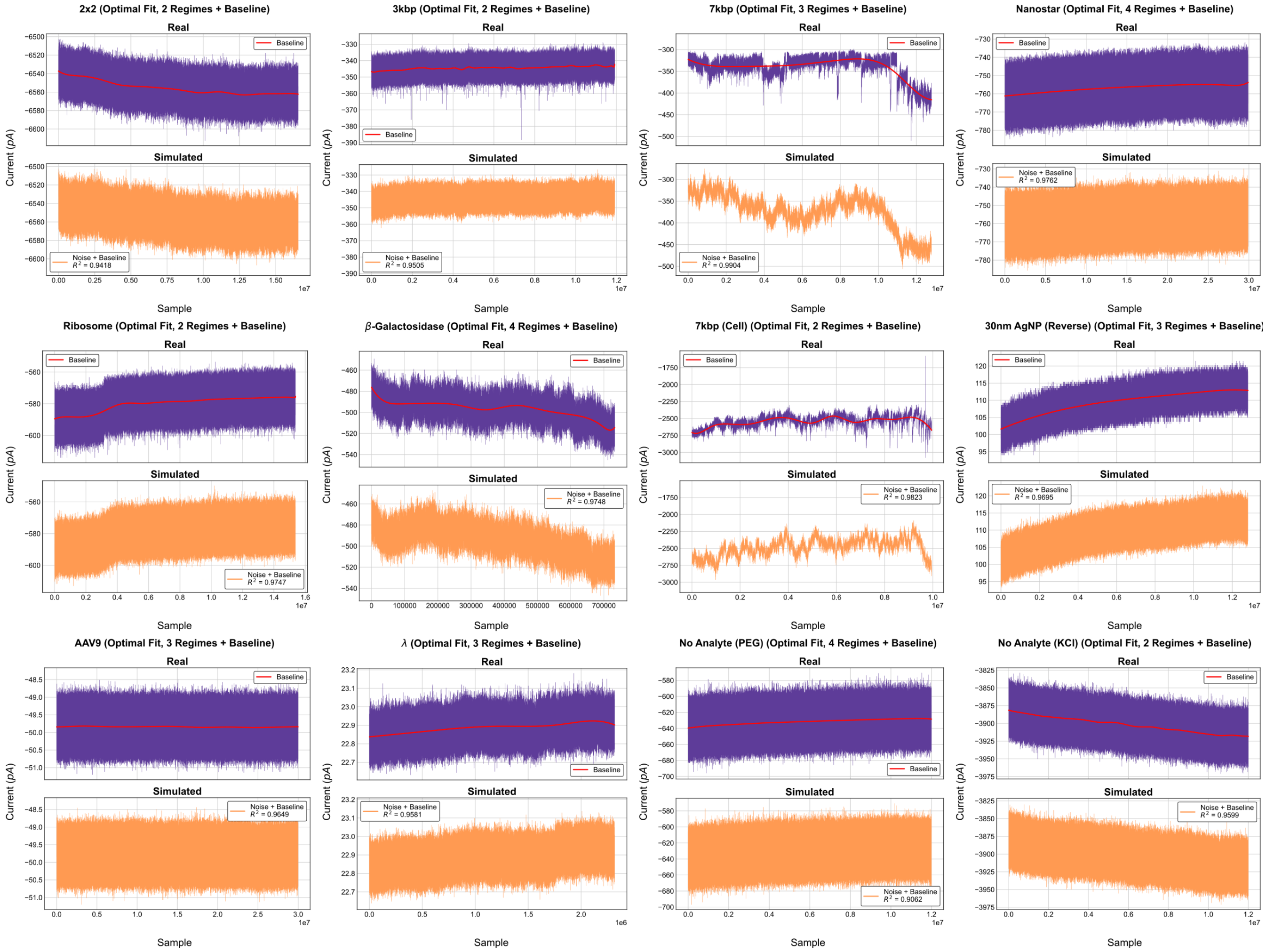


**Fig. S20. Time series for each trace and corresponding baseline assessment results. Methodology is provided in the Methods section of the supporting information.**

### III. Reconstructing Events

#### *III A. Establishing k Representative Vectors*

##### III A 1. Preliminary Design Considerations

Several preliminary comparisons and design decisions established numerous fixed components of the event reconstruction algorithm. First, prior to global normalisation and dimensionality reduction, event vectors must be transformed to be strictly monophasic. It was found that without this restriction, precise shape-based separation was inconsistent in the latent space, primarily due to zero-crossing boundary samples inherent to the canonical event extraction bounding criterion.

Comparisons of latent-space clustering algorithms led to the selection of Gaussian Mixture Models (GMMs) over k-means and agglomerative clustering. Although reconstruction losses were comparable between methods, GMMs provide improved interpretability through probabilistic cluster assignment and enable assignment probabilities to be incorporated into representative vector calculation. Additionally, cluster-specific vectors are renormalised locally prior to representative vector calculation to reduce the interpolation domain, as this was found to marginally improve reconstruction fidelity. During this local renormalisation, the strict monophasic constraint is not enforced at the event boundaries, as enforcing this constraint leads to a $\approx \sigma\sqrt{2/\pi}$ discontinuity at representative vector boundaries. Instead, the strict constraint is applied to the representative vectors themselves, which exhibit smoother transitions owing to the inclusion of zero-crossing samples.

During effective inverse normalisation of the representative vectors, duration scaling consistently yielded better performance when applied prior to area scaling, regardless of the order of the event vector normalisation steps. Before computing losses, reconstructed vectors are aligned to their corresponding real vectors by maximising cross-correlation, and losses are only evaluated over the overlap. This alignment was found to stabilise optimisation, and in practice the alignment lag decreases monotonically to a sub-sample value, in step with improving reconstruction performance across the four metrics. Finally, during selection of $k$, the geometric elbow of each reconstruction loss curve is used in preference to Bayesian Information Criterion (BIC), likelihood, and Silhouette score, as it directly reflects reconstruction fidelity.

##### III A 2. Component Selection and Evaluation

Using the method described in SI Sec. I G, component evaluations were conducted for the event reconstruction pipeline on the ten traces containing events. The goal was to establish a combination of event vector normalisation and dimensionality reduction methods that generalised across the traces according to reconstruction and distributional loss metrics. The combination selected through these evaluations was incorporated into the final event reconstruction method, as detailed in Main Text Sec. III B 1.

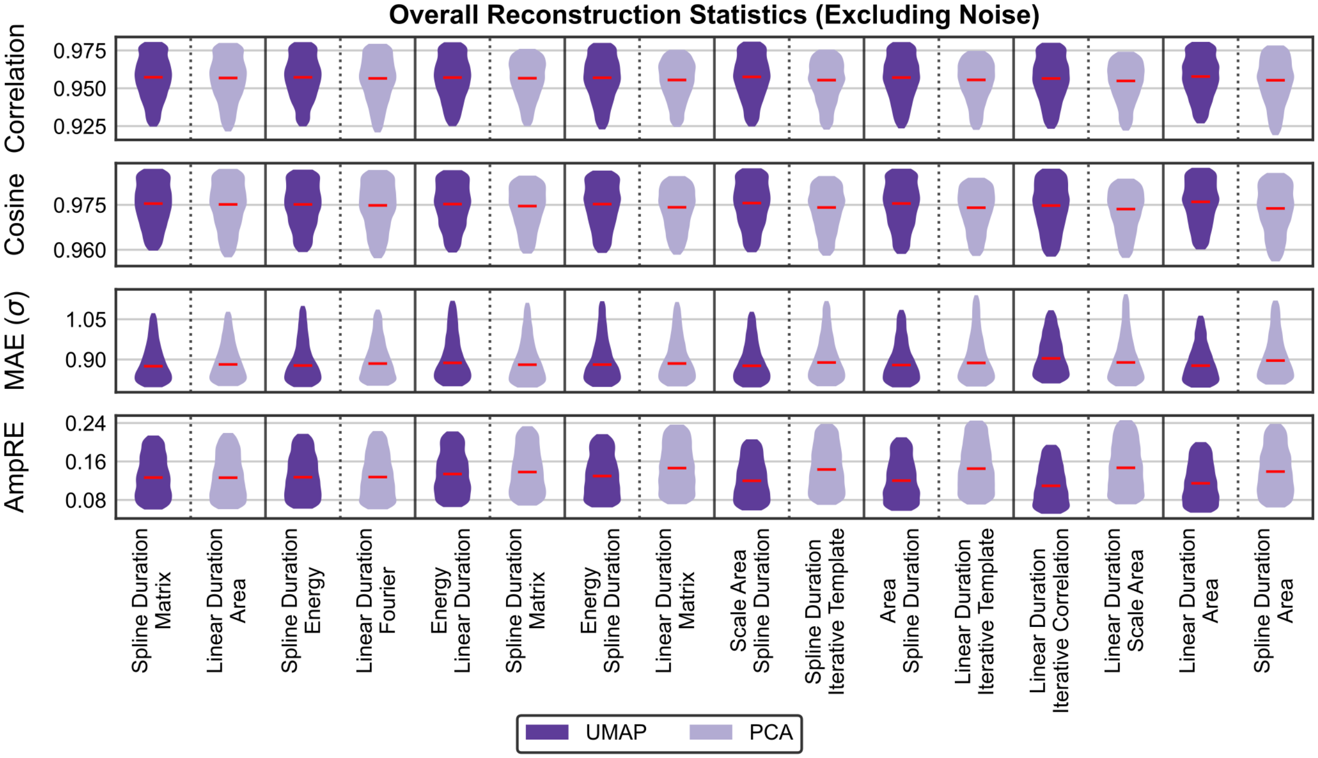


**Fig. S21. Results of the event reconstruction component evaluation for the eight best-performing configurations for both Uniform Manifold Approximation and Projection (UMAP) and Principal Component Analysis (PCA). Within each panel, each distribution represents the aggregated reconstruction loss across traces, with the median indicated by the red line. Distributions are ordered according to the composite statistic derived from the four reconstruction loss metrics, with UMAP and PCA configurations ranked independently and displayed adjacently by rank.**

As shown in Fig. S21, UMAP exhibited high consistency across the eight top-ranking normalisation configurations for all four metrics, in terms of both median performance and distributional shape. In contrast, PCA was more sensitive to the choice of normalisation and showed a clear reduction in performance across the top-ranking configurations. These trends extended to the 56 configurations not shown, among which only Min-Max normalisation combinations performed substantially worse with UMAP, while PCA exhibited a consistent progressive decline in performance. The high consistency across UMAP configurations is partly expected due to the use of cosine distance, which is invariant to changes in individual vector magnitudes. Consequently, differences between most area-related normalisations arise from their downstream influence on representative vector calculation and subsequent reconstruction.

In terms of duration normalisation, 5/8 UMAP combinations favoured Spline Duration, while normalisation ordering was split evenly. PCA favoured Linear Duration in 5/8 cases and consistently preferred duration normalisation before area-related normalisation. Overall, the Spline Duration and Matrix configuration ranked first for UMAP and third for PCA, making it the most consistently high-performing normalisation configuration across both embeddings.

Of the two embeddings, UMAP produced the highest-performing configuration and exhibited the greatest consistency across normalisation configurations, suggesting higher potential for generalisation beyond the ten traces evaluated. The increased sensitivity of PCA to normalisation configuration is consistent with its dependence on the global linear covariance structure of the normalised vectors.[19] In contrast, UMAP’s neighbourhood-based embedding appeared comparatively more robust to these transformations, partly due to the scale invariance of cosine distance. Together with UMAP’s ability to capture nonlinear structure, these results supported its selection as the final dimensionality reduction method. Accordingly, UMAP with Spline Duration and Matrix normalisation was selected as the generalised reconstruction configuration.

Subsequently, the performance of the selected configuration was compared against the independently best-performing UMAP and PCA configurations for each trace. This provided an upper-bound comparison within the evaluated configuration space, in which the normalisation configuration was optimised independently for each embedding and trace.

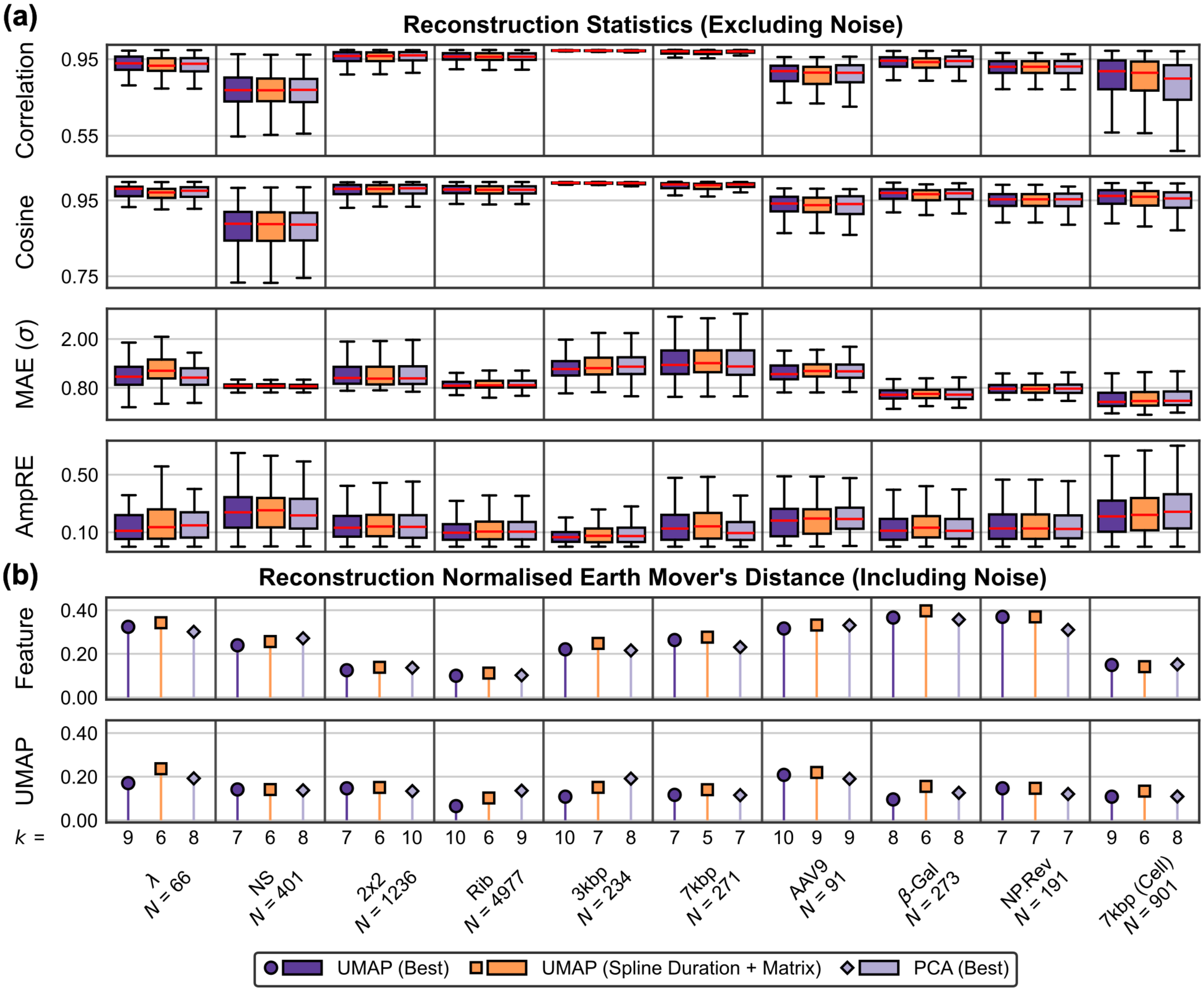



**Fig. S22. Results of the event reconstruction component evaluation for the selected generalised configuration and the independently best-performing UMAP and PCA configurations for each trace. (a) Event-wise reconstruction losses. (b) Distributional losses calculated with reconstructed**

**noise included. The corresponding optimised number of representative vectors ($k$) is shown beneath each configuration, and the number of events ($N$) is shown beneath each trace. Abbreviations follow Fig. 3.**

In terms of reconstruction loss, the selected configuration closely matched the best-performing configurations across metrics and traces (Fig. S22(a)). The only notable performance decrease was for the λ trace, which exhibited increased mean absolute error and amplitude relative error. However, this trace only contains 66 events, providing a comparatively limited population for optimisation and evaluation. Beyond this trace, no further notable performance decreases were evident in either median or spread, with the selected configuration additionally producing better individual results than the best-performing configurations in some trace and metric combinations. Interestingly, the best-performing UMAP and PCA configurations displayed comparable trace-specific performance, with neither consistently outperforming the other across these metrics, despite UMAP showing greater overall performance and consistency in the preceding analysis. This supports the greater dependence of PCA on normalisation configuration, demonstrating that trace-specific optimisation can enable PCA to achieve reconstruction losses comparable to UMAP.

Beyond direct reconstruction loss metrics, distributional loss provided additional insight (Fig. S22(b)). For the three-dimensional distributional alignment of the three discrete event features (amplitude, area, and duration), the selected configuration again displayed no substantial increase in EMD. Across traces, it produced lower EMD than the best-performing PCA configuration in 4/10 cases and the best-performing UMAP configuration in 2/10 cases. Similarly, the best-performing UMAP and PCA configurations each produced lower EMD than the other in an equal number of cases. This agreement also extended qualitatively, with little difference evident between the corresponding feature distributions for each trace.

Comparable results were also observed for two-dimensional embedded-space alignment. However, the best-performing UMAP configuration exhibited substantially lower EMD than the best-performing PCA configuration for the Ribosome, 3 kbp, and β-Galactosidase traces. Here, the selected configuration produced lower EMD than the best-performing PCA configuration in 2/10 cases but did not yield lower EMD than the best-performing UMAP configuration in any case. Despite this, no major performance disparities were observed for the selected configuration. Qualitative inspection of the corresponding embedded-space distributions indicated that the UMAP-based configurations covered more of the original population in embedded space, whereas the PCA configuration was more prone to aggregation.

Overall, these evaluations established Spline Duration and Matrix normalisation paired with UMAP dimensionality reduction as the most suitable generalised reconstruction configuration. Across both reconstruction and distributional loss metrics, this configuration retained performance close to the independently optimised trace-specific configurations, while requiring an equal or substantially lower number of representative vectors for all traces. Based on these results, the selected configuration was incorporated into the final event reconstruction method described in Main Text Sec. III B 1.

### *III B. Evaluation of Reconstructed Events*

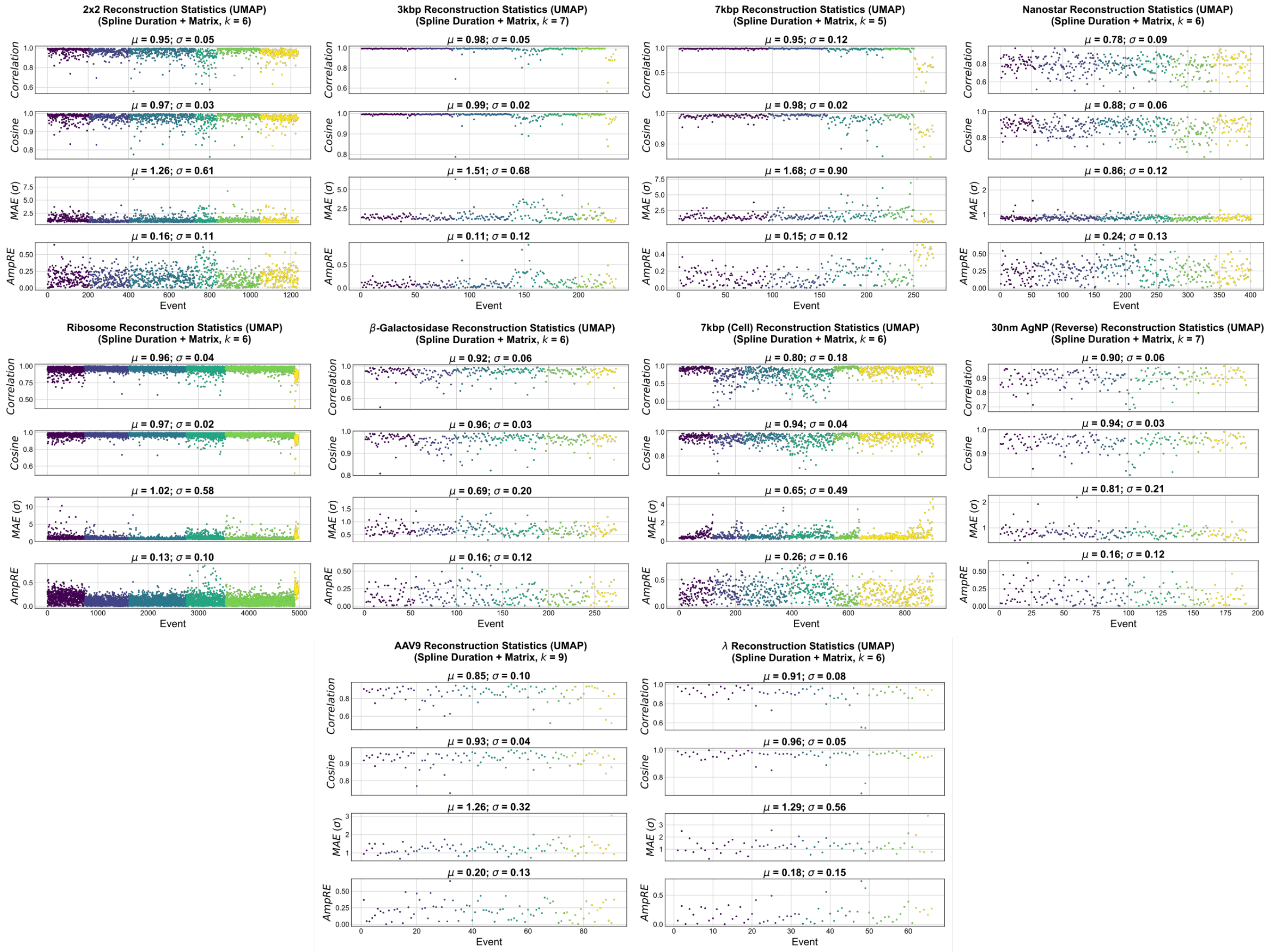


**Fig. S23. Event-specific reconstruction losses for each trace, stratified by assigned cluster. Cluster colours indicate the assigned cluster, while $\mu$ and $\sigma$ denote the mean and standard deviation of each reconstruction loss, respectively. Methodology is provided in the Methods section of the supporting information.**

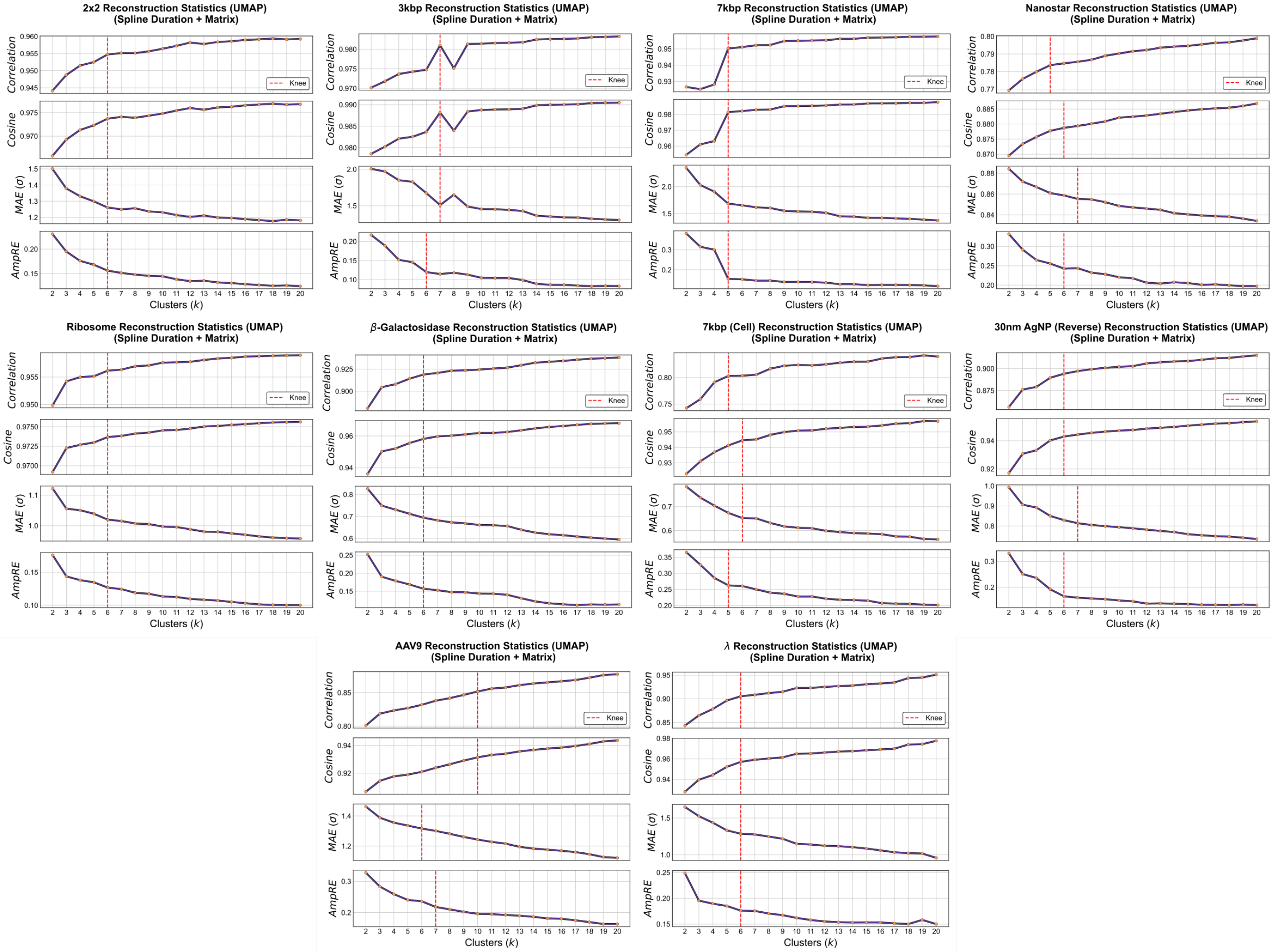


**Fig. S24. Aggregated event reconstruction loss curves for each trace. Red lines indicate the geometric elbow identified for each reconstruction loss metric. Methodology is provided in the Methods section of the supporting information.**

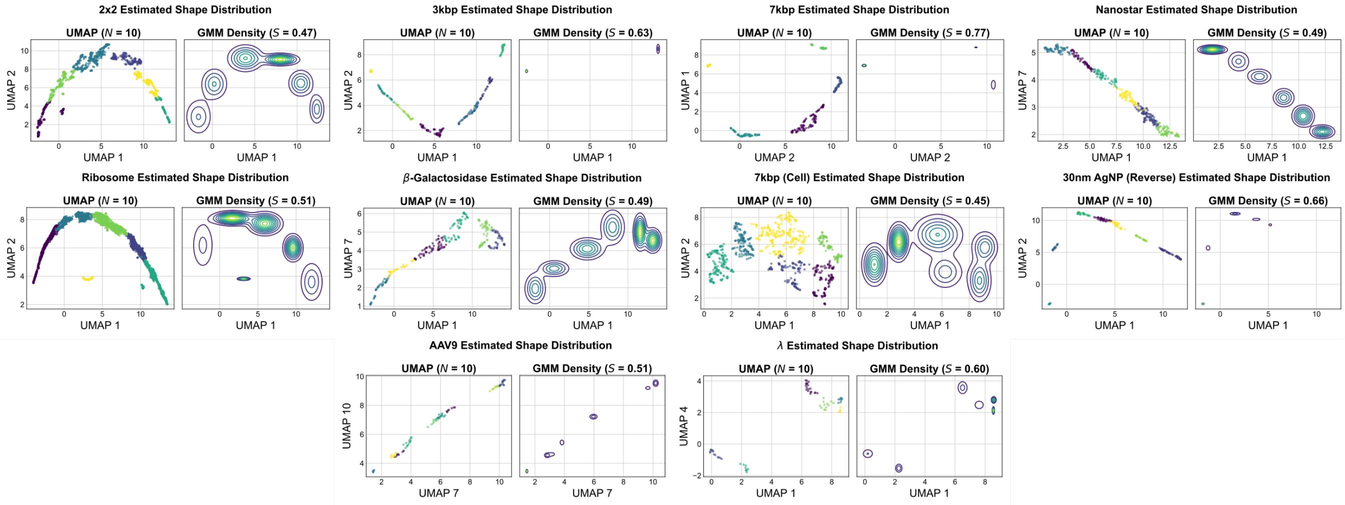


**Fig. S25. Latent-space projections in the two dimensions with the largest variance for each trace, alongside GMM density estimates. Cluster colours indicate the assigned cluster, while $N$ and $S$ denote the number of UMAP components and corresponding Silhouette score, respectively. Methodology is provided in the Methods section of the supporting information.**

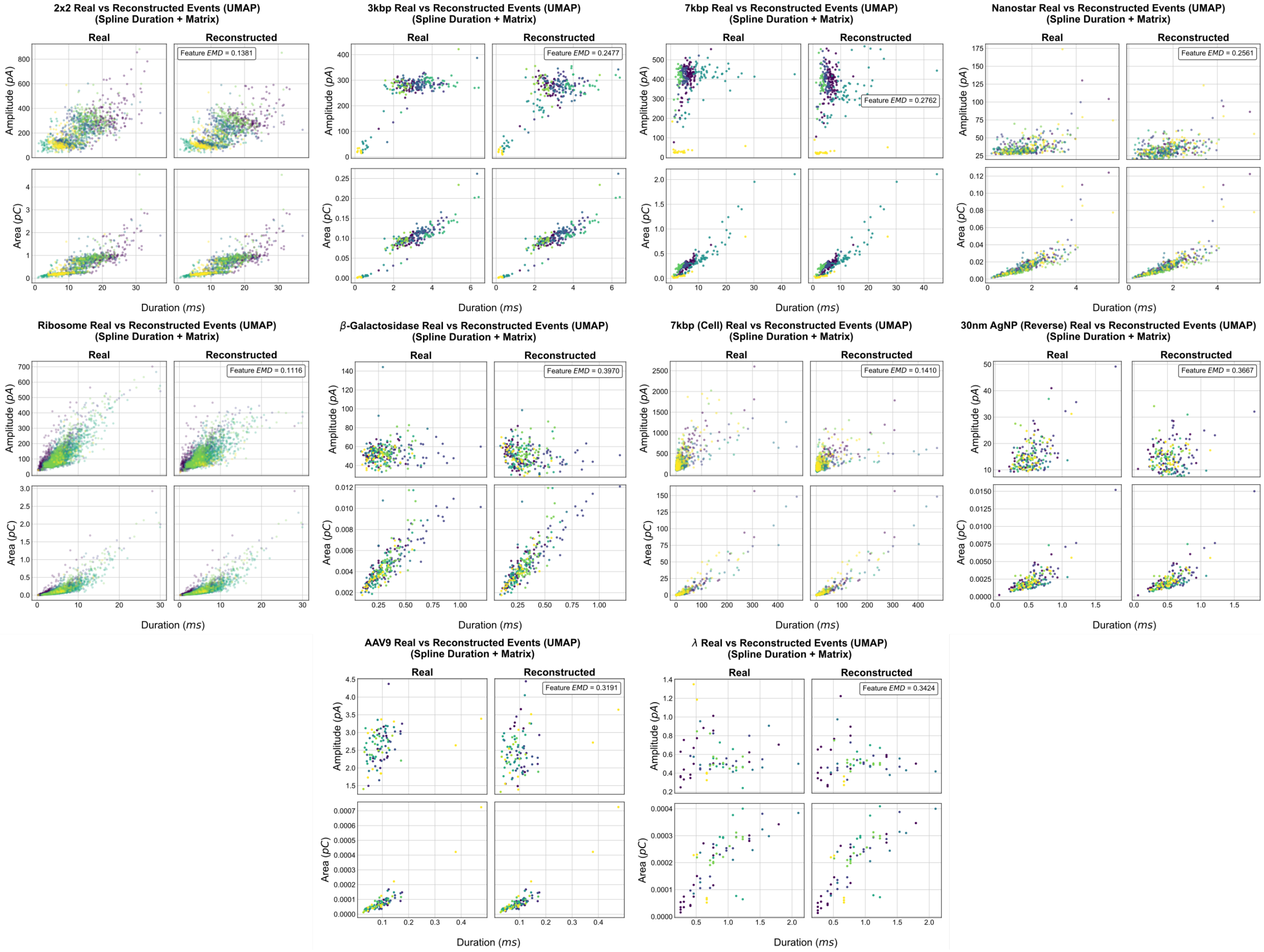



**Fig. S26. Amplitude-duration and area-duration distributions for the real and reconstructed event populations for each trace, stratified by assigned cluster. Methodology is provided in the Methods section of the supporting information.**

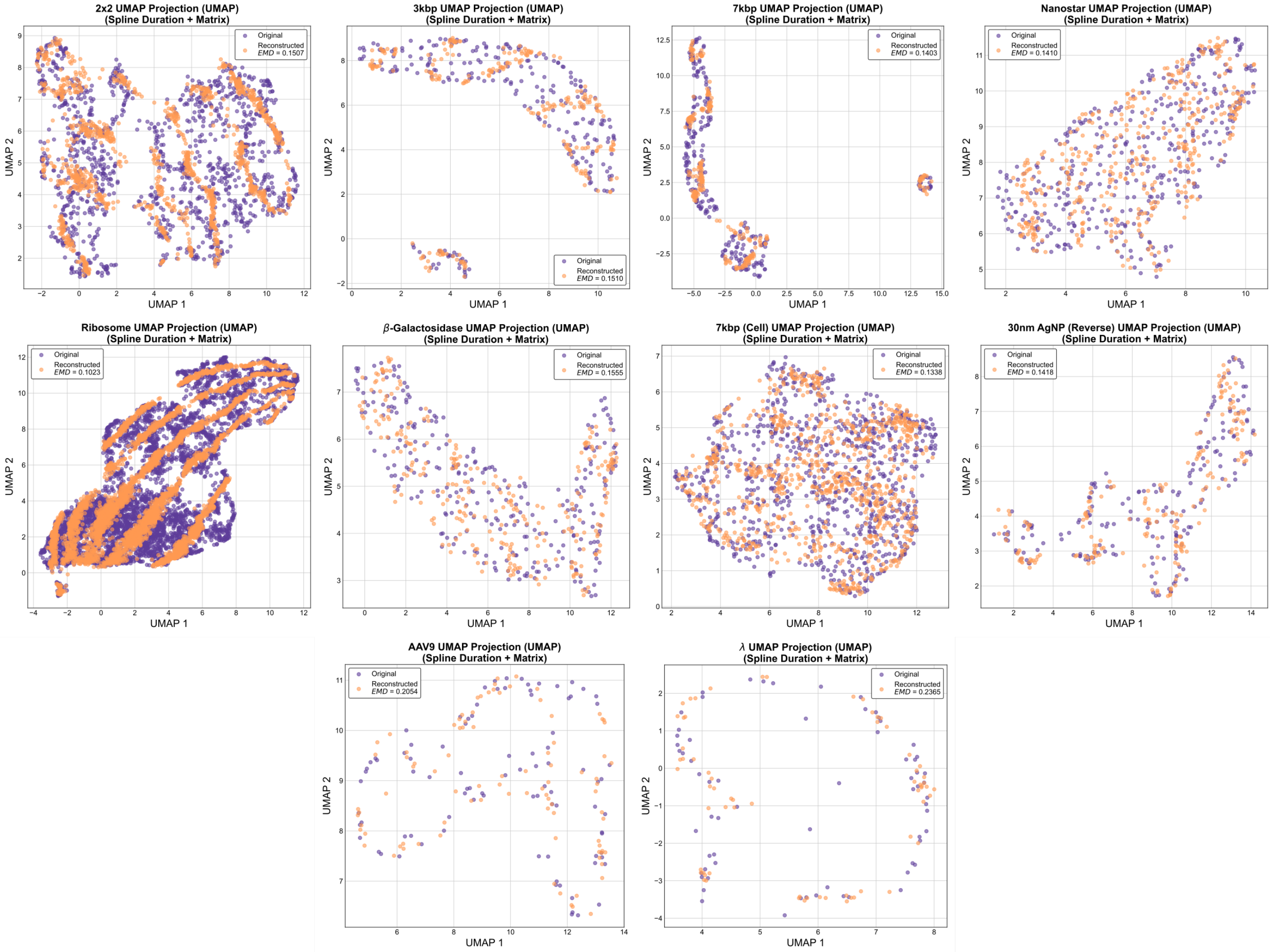


**Fig. S27. Two-dimensional UMAP projections of the real and reconstructed event populations for each trace. Methodology is provided in the Methods section of the supporting information.**

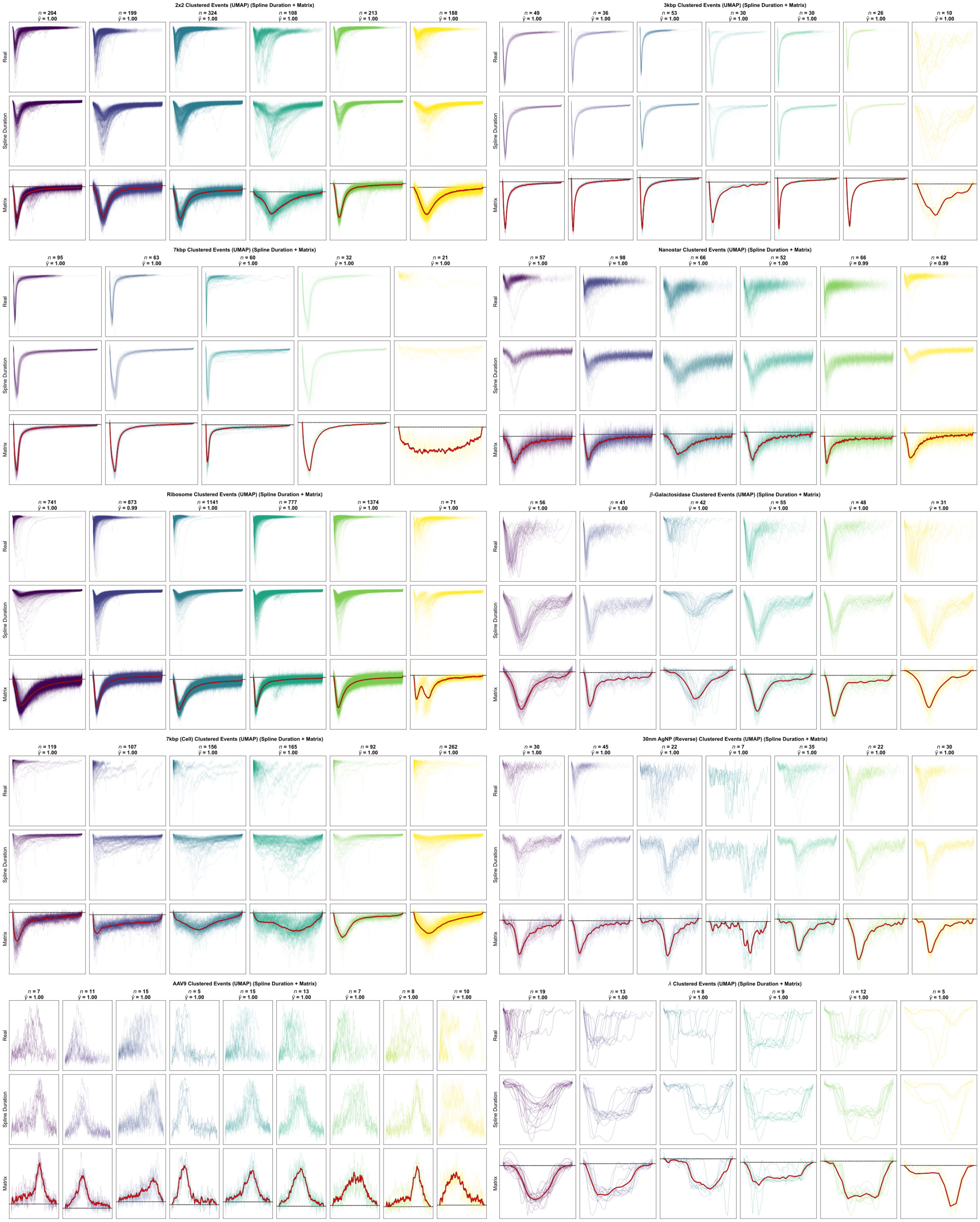

2x2 Clustered Events (UMAP) (Spline Duration + Matrix)
$n$ = 204, $\bar{\gamma}$ = 1.00
$n$ = 199, $\bar{\gamma}$ = 1.00
$n$ = 324, $\bar{\gamma}$ = 1.00
$n$ = 108, $\bar{\gamma}$ = 1.00
$n$ = 213, $\bar{\gamma}$ = 1.00
$n$ = 188, $\bar{\gamma}$ = 1.00
Real
Spline Duration
Matrix

3kbp Clustered Events (UMAP) (Spline Duration + Matrix)
$n$ = 49, $\bar{\gamma}$ = 1.00
$n$ = 36, $\bar{\gamma}$ = 1.00
$n$ = 53, $\bar{\gamma}$ = 1.00
$n$ = 30, $\bar{\gamma}$ = 1.00
$n$ = 30, $\bar{\gamma}$ = 1.00
$n$ = 26, $\bar{\gamma}$ = 1.00
$n$ = 10, $\bar{\gamma}$ = 1.00
Real
Spline Duration
Matrix

7kbp Clustered Events (UMAP) (Spline Duration + Matrix)
$n$ = 95, $\bar{\gamma}$ = 1.00
$n$ = 63, $\bar{\gamma}$ = 1.00
$n$ = 60, $\bar{\gamma}$ = 1.00
$n$ = 32, $\bar{\gamma}$ = 1.00
$n$ = 21, $\bar{\gamma}$ = 1.00
Real
Spline Duration
Matrix

Nanostar Clustered Events (UMAP) (Spline Duration + Matrix)
$n$ = 57, $\bar{\gamma}$ = 1.00
$n$ = 98, $\bar{\gamma}$ = 1.00
$n$ = 66, $\bar{\gamma}$ = 1.00
$n$ = 52, $\bar{\gamma}$ = 1.00
$n$ = 66, $\bar{\gamma}$ = 0.99
$n$ = 62, $\bar{\gamma}$ = 0.99
Real
Spline Duration
Matrix

Ribosome Clustered Events (UMAP) (Spline Duration + Matrix)
$n$ = 741, $\bar{\gamma}$ = 1.00
$n$ = 873, $\bar{\gamma}$ = 0.99
$n$ = 1141, $\bar{\gamma}$ = 1.00
$n$ = 777, $\bar{\gamma}$ = 1.00
$n$ = 1374, $\bar{\gamma}$ = 1.00
$n$ = 71, $\bar{\gamma}$ = 1.00
Real
Spline Duration
Matrix

$\beta$-Galactosidase Clustered Events (UMAP) (Spline Duration + Matrix)
$n$ = 56, $\bar{\gamma}$ = 1.00
$n$ = 41, $\bar{\gamma}$ = 1.00
$n$ = 42, $\bar{\gamma}$ = 1.00
$n$ = 55, $\bar{\gamma}$ = 1.00
$n$ = 48, $\bar{\gamma}$ = 1.00
$n$ = 31, $\bar{\gamma}$ = 1.00
Real
Spline Duration
Matrix

7kbp (Cell) Clustered Events (UMAP) (Spline Duration + Matrix)
$n$ = 119, $\bar{\gamma}$ = 1.00
$n$ = 107, $\bar{\gamma}$ = 1.00
$n$ = 156, $\bar{\gamma}$ = 1.00
$n$ = 165, $\bar{\gamma}$ = 1.00
$n$ = 92, $\bar{\gamma}$ = 1.00
$n$ = 262, $\bar{\gamma}$ = 1.00
Real
Spline Duration
Matrix

30nm AgNP (Reverse) Clustered Events (UMAP) (Spline Duration + Matrix)
$n$ = 30, $\bar{\gamma}$ = 1.00
$n$ = 45, $\bar{\gamma}$ = 1.00
$n$ = 22, $\bar{\gamma}$ = 1.00
$n$ = 7, $\bar{\gamma}$ = 1.00
$n$ = 35, $\bar{\gamma}$ = 1.00
$n$ = 22, $\bar{\gamma}$ = 1.00
$n$ = 30, $\bar{\gamma}$ = 1.00
Real
Spline Duration
Matrix

AAV9 Clustered Events (UMAP) (Spline Duration + Matrix)
$n$ = 7, $\bar{\gamma}$ = 1.00
$n$ = 11, $\bar{\gamma}$ = 1.00
$n$ = 15, $\bar{\gamma}$ = 1.00
$n$ = 5, $\bar{\gamma}$ = 1.00
$n$ = 15, $\bar{\gamma}$ = 1.00
$n$ = 13, $\bar{\gamma}$ = 1.00
$n$ = 7, $\bar{\gamma}$ = 1.00
$n$ = 8, $\bar{\gamma}$ = 1.00
$n$ = 10, $\bar{\gamma}$ = 1.00
Real
Spline Duration
Matrix

$\lambda$ Clustered Events (UMAP) (Spline Duration + Matrix)
$n$ = 19, $\bar{\gamma}$ = 1.00
$n$ = 13, $\bar{\gamma}$ = 1.00
$n$ = 8, $\bar{\gamma}$ = 1.00
$n$ = 9, $\bar{\gamma}$ = 1.00
$n$ = 12, $\bar{\gamma}$ = 1.00
$n$ = 5, $\bar{\gamma}$ = 1.00
Real
Spline Duration
Matrix

**Fig. S28. Cluster-stratified event vectors throughout the cluster-wise renormalisation procedure for each trace. Red lines indicate the resulting representative vectors, while $n$ and $\overline{\gamma}$ denote cluster population size and mean assignment probability, respectively. Methodology is provided in the Methods section of the supporting information.**

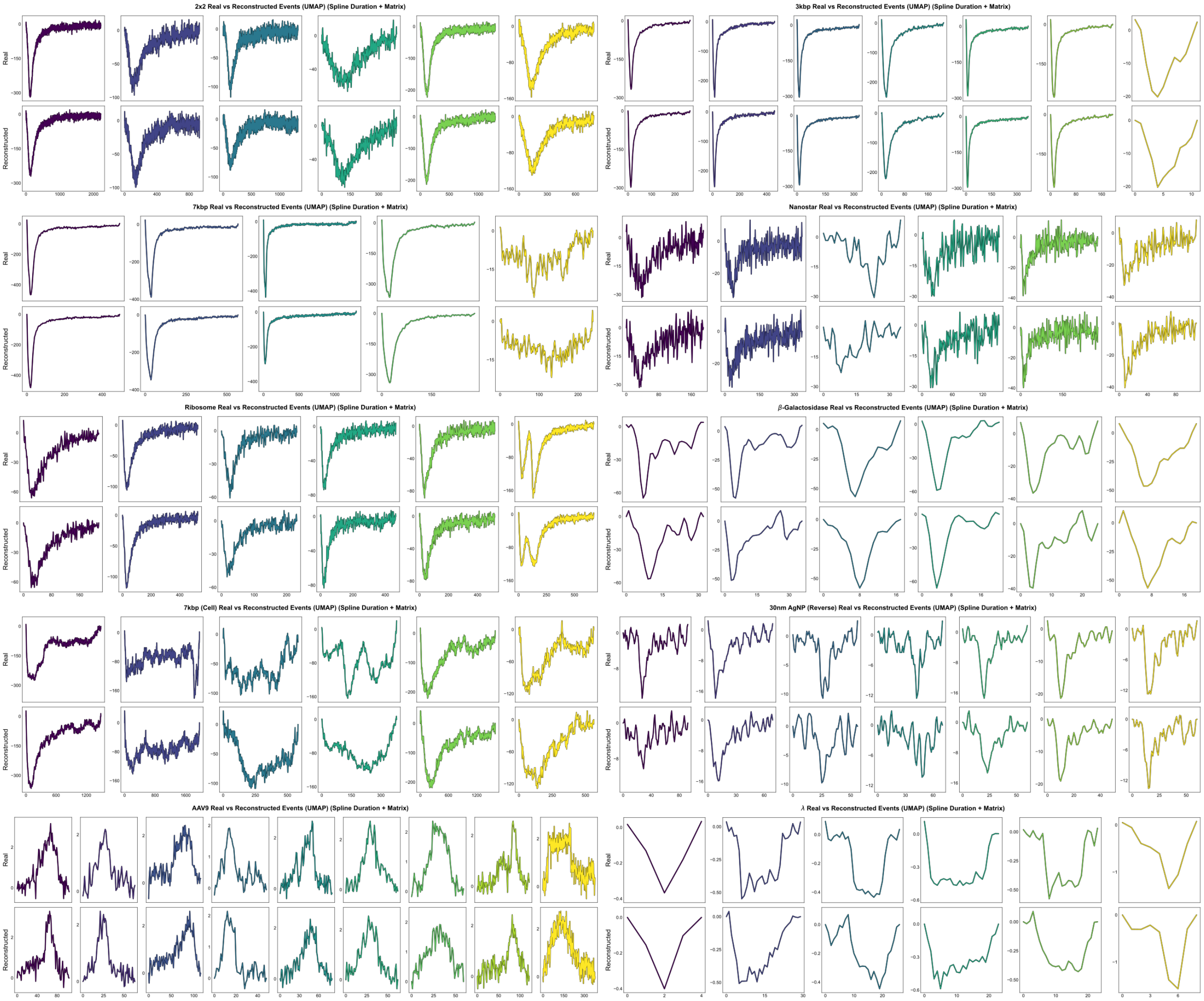


**Fig. S29. Randomly selected events and their reconstructed counterparts for each assigned cluster and trace, with reconstructed noise included. Methodology is provided in the Methods section of the supporting information.**

### IV. Augmenting Events

#### *IV A. Estimating Scaling-Feature Densities and Generating Events*

##### IV A 1. Component Selection and Evaluation

Following the evaluations detailed in SI Sec. I I, combinations of density estimation and rejection sampling methods were assessed for the augmentation pipeline across the ten traces containing events. The aim was to identify a combination that generalised across traces according to scaling-feature sampling and distributional loss metrics. The selected combination was incorporated into the final augmentation method, as detailed in Main Text Sec. III C 1.

Considering relative density dispersion, Blended sampling combinations exhibited substantially lower dispersion of the two-dimensional covariance ellipse, while all other candidates produced median values close to 1.0 (Fig. S30(a)). Here, 1.0 indicates identical density dispersion between the real and sampled populations. In contrast, Normal and Reverse sampling had little apparent influence on dispersion for individual density estimation methods. Among these variants, the Gaussian Mixture Model (GMM) results were less consistent, with very low dispersion observed in approximately 5% of cases. Dirichlet Process GMM (DP-GMM) variants yielded slightly lower dispersion than the real population, while Kernel Density Estimate (KDE) variants yielded slightly greater dispersion. For this metric, values slightly below 1.0 may be preferable for augmentation, as sampled features should respect the extent of the original distributions without assigning disproportionate weight to clear outliers.

Assessment of relative density condition, which compares covariance-ellipse elongation between the real and sampled populations, produced less distinct trends. Despite this, Blended sampling generally remained the worst-performing variant for individual density estimation methods. For the other sampling methods, GMM configurations exhibited the largest ranges but smallest interquartile ranges, while outliers typically corresponded to less elongated sampled covariance ellipses. Conversely, DP-GMM and KDE outliers were distributed on both sides of unity with a higher degree of symmetry, while DP-GMM variants exhibited the smallest overall ranges by a small margin. Interpretation of deviations in either direction is less straightforward, as greater or lower elongation may be more consequential depending on the underlying population structure. However, consistency and adherence to unity together are desirable properties.

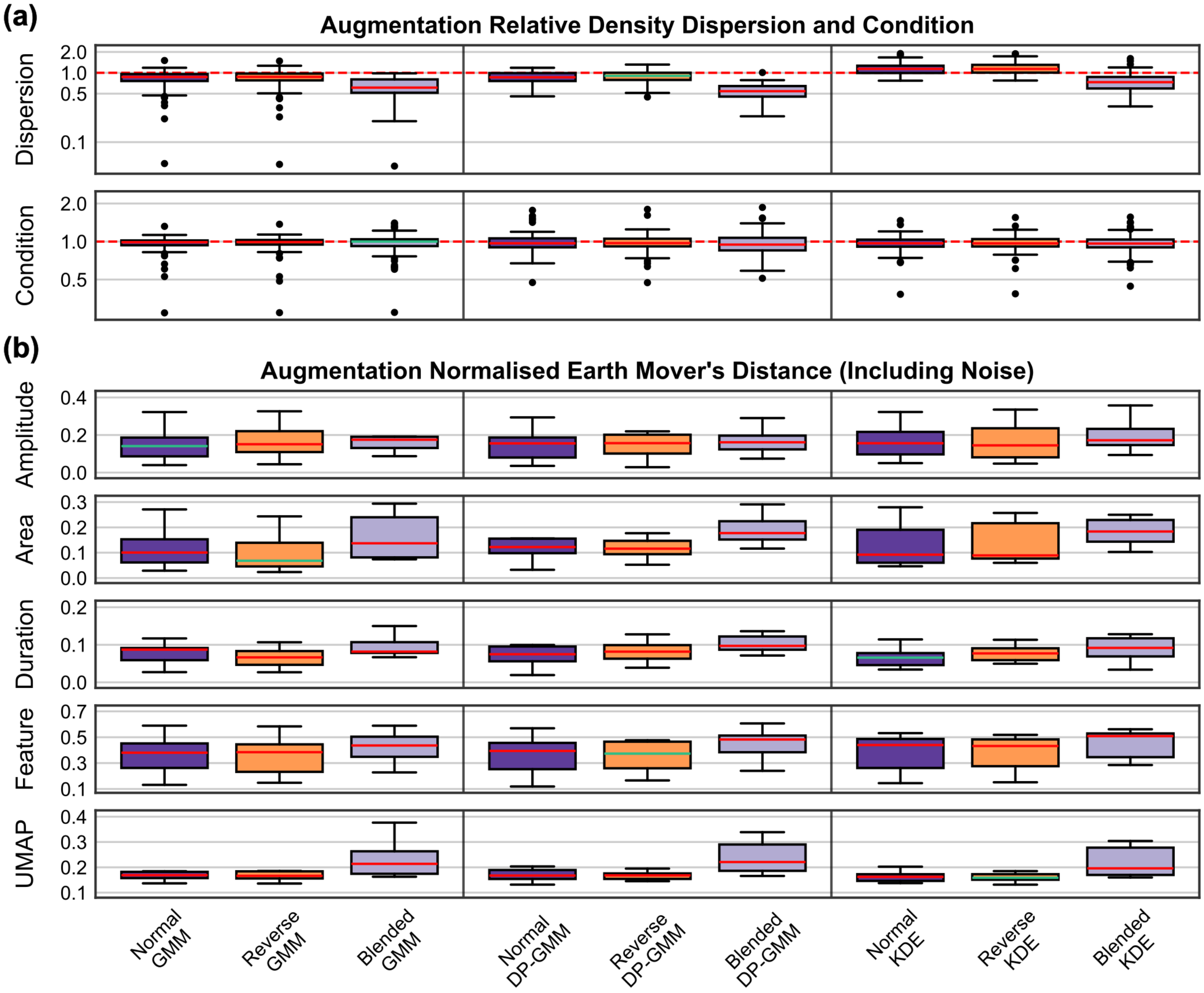


**Fig. S30. Results of the event augmentation component evaluation for the density estimation and rejection sampling combinations. Within each panel, each distribution represents the aggregated results across traces, with the median closest to the corresponding ideal value indicated by the green line. (a) Relative density dispersion and condition, with red dashed lines at unity indicating identical density dispersion or condition between the real and sampled populations. (b) Distributional losses calculated with reconstructed noise included.**

Beyond scaling-feature sampling fidelity, distributional loss comparisons provided an additional assessment of augmentation fidelity in the presence of reconstructed noise (Fig. S30(b)). Here, Blended sampling similarly exhibited the highest losses across metrics and density estimation methods, supporting its exclusion from further consideration. Although GMM combinations produced competitive distributional losses, their outlier behaviour in density dispersion and density condition also supported their exclusion from the remaining candidates. Qualitative inspection of the resulting feature distributions and sampling behaviour further indicated that these inconsistencies produced substantial distortions in some populations. These included overly constrained sampling and artefacts consistent with numerical instability.

Among the four remaining DP-GMM and KDE configurations, one-dimensional discrete-feature losses were broadly comparable. For amplitude, median EMDs were similar, while DP-GMM variants exhibited smaller interquartile ranges. KDE combinations yielded substantially lower median area EMDs, although with considerably larger interquartile ranges. Similarly, median duration EMDs were lower for KDE, but with comparable interquartile ranges to those of DP-GMM. However, when the three features were considered jointly, DP-GMM combinations produced both the lowest median EMDs and smallest interquartile ranges, indicating more consistent preservation of the combined discrete-feature distribution. Conversely, KDE variants yielded the lowest median EMDs and smallest interquartile ranges for two-dimensional embedded-space alignment, although the separation between the density estimation methods was smaller than for three-dimensional feature alignment. Thus, neither density estimation method was uniformly superior across distributional domains. Given this comparable performance, the sampling fidelity results provided the clearer distinction between the two methods. DP-GMM variants showed slightly lower density dispersion than the real population, which was preferable to the corresponding over-dispersion observed for KDE, and exhibited the smallest overall density condition ranges. These combined results supported exclusion of KDE and selection of DP-GMM as the density estimation method.

With DP-GMM selected as the density estimation method, Normal and Reverse sampling produced closely comparable results across quantitative evaluations, with Reverse sampling yielding marginally better performance overall. However, the small EMD differences warrant cautious interpretation, as plausible interpolation across sparsely sampled regions is desirable during augmentation but can increase loss. Accordingly, qualitative inspection of the sampling behaviour, feature distributions, and embedded-space alignments favoured Normal sampling, which produced more interpretable population structure and plausible interpolation across sparsely sampled regions. This choice was further supported by its sampling mechanism, whereby candidates are drawn from the global density estimate before being constrained by the corresponding cluster-specific model. This reduces direct dependence on potentially sparse cluster-specific estimates while retaining local scaling behaviour. Taken together, these considerations supported selection of DP-GMM density estimation with Normal rejection sampling for the final augmentation method described in Main Text Sec. III C 1.

### IV B. *Evaluation of Augmented Events*

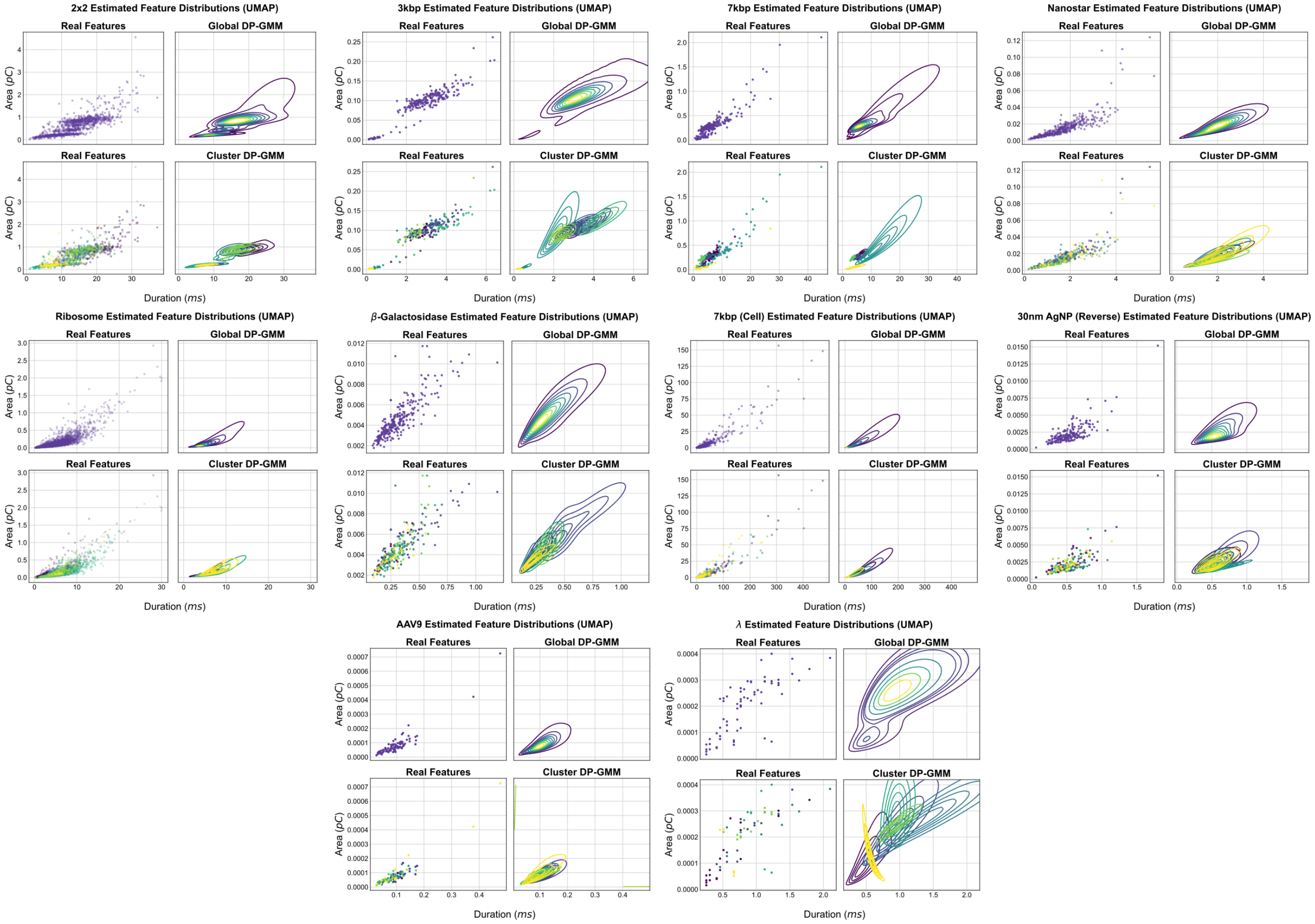



**Fig. S31. Global and cluster-specific DP-GMM scaling-feature density estimates for each trace. For the global estimates, contours are shown at cumulative probability levels from 0.1 to 0.9, while the cluster-specific estimates are shown using five contour levels. Methodology is provided in the Methods section of the supporting information.**

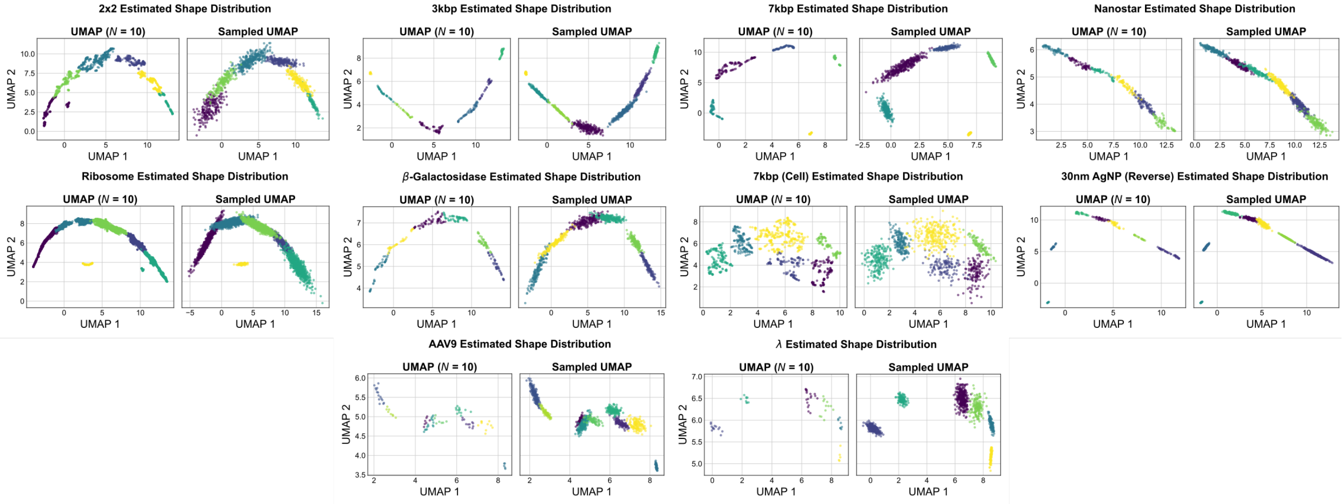


**Fig. S32. Latent-space projections in the first two dimensions for each trace, alongside samples drawn from the GMM. Cluster colours indicate the assigned cluster, while $N$ denotes the number of Uniform Manifold Approximation and Projection (UMAP) components. Methodology is provided in the Methods section of the supporting information.**

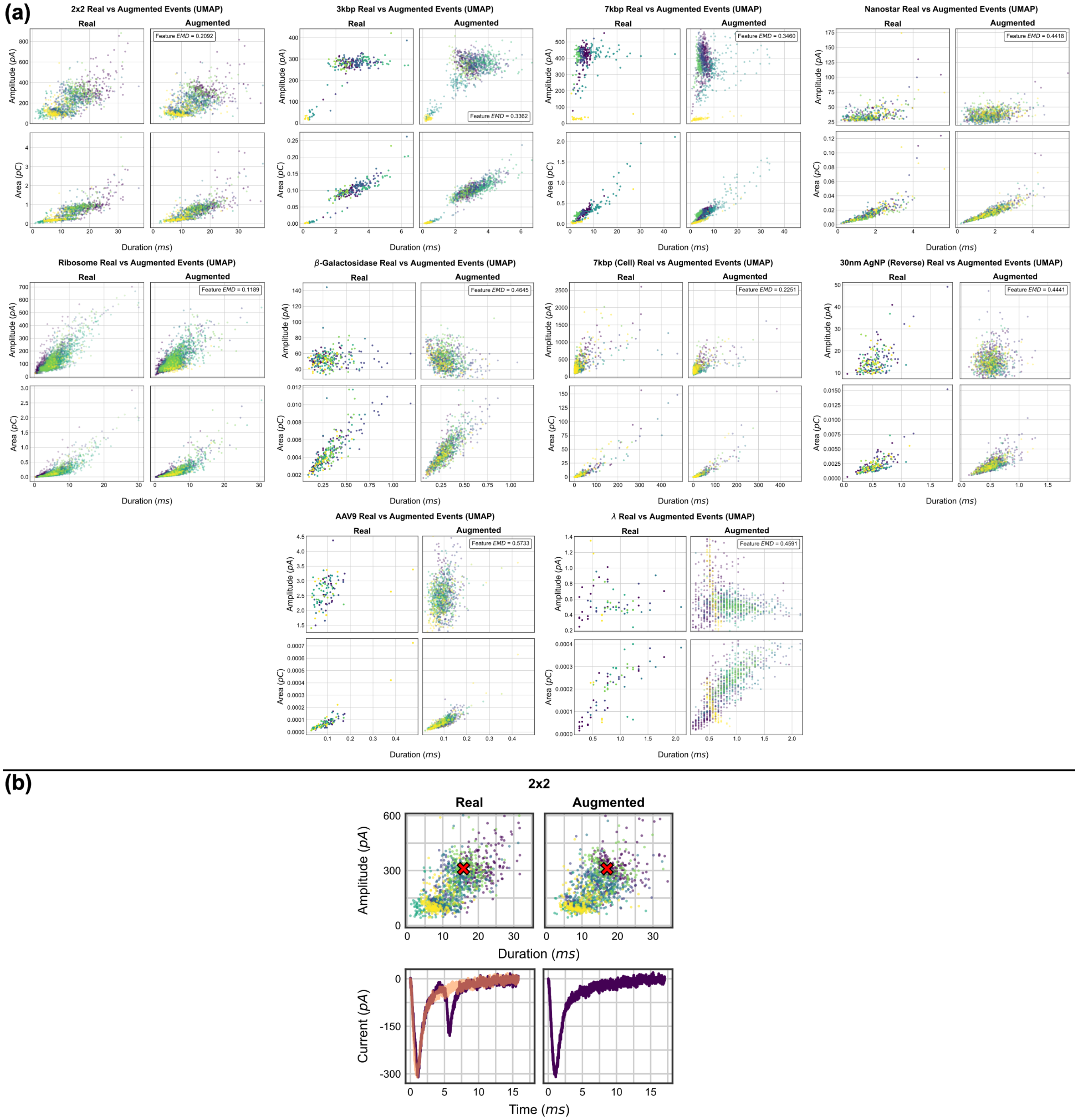


**Fig. S33. (a) Amplitude-duration and area-duration distributions for the real and augmented event populations for each trace, stratified by assigned cluster. (b) Example amplitude-duration distributions for the real and augmented 2x2 events, with a selected atypical real event and closest same-cluster augmented event in feature space indicated by red crosses and shown below. The orange overlay in the real event panel corresponds to the duration- and amplitude-matched augmented event. Methodology is provided in the Methods section of the supporting information.**

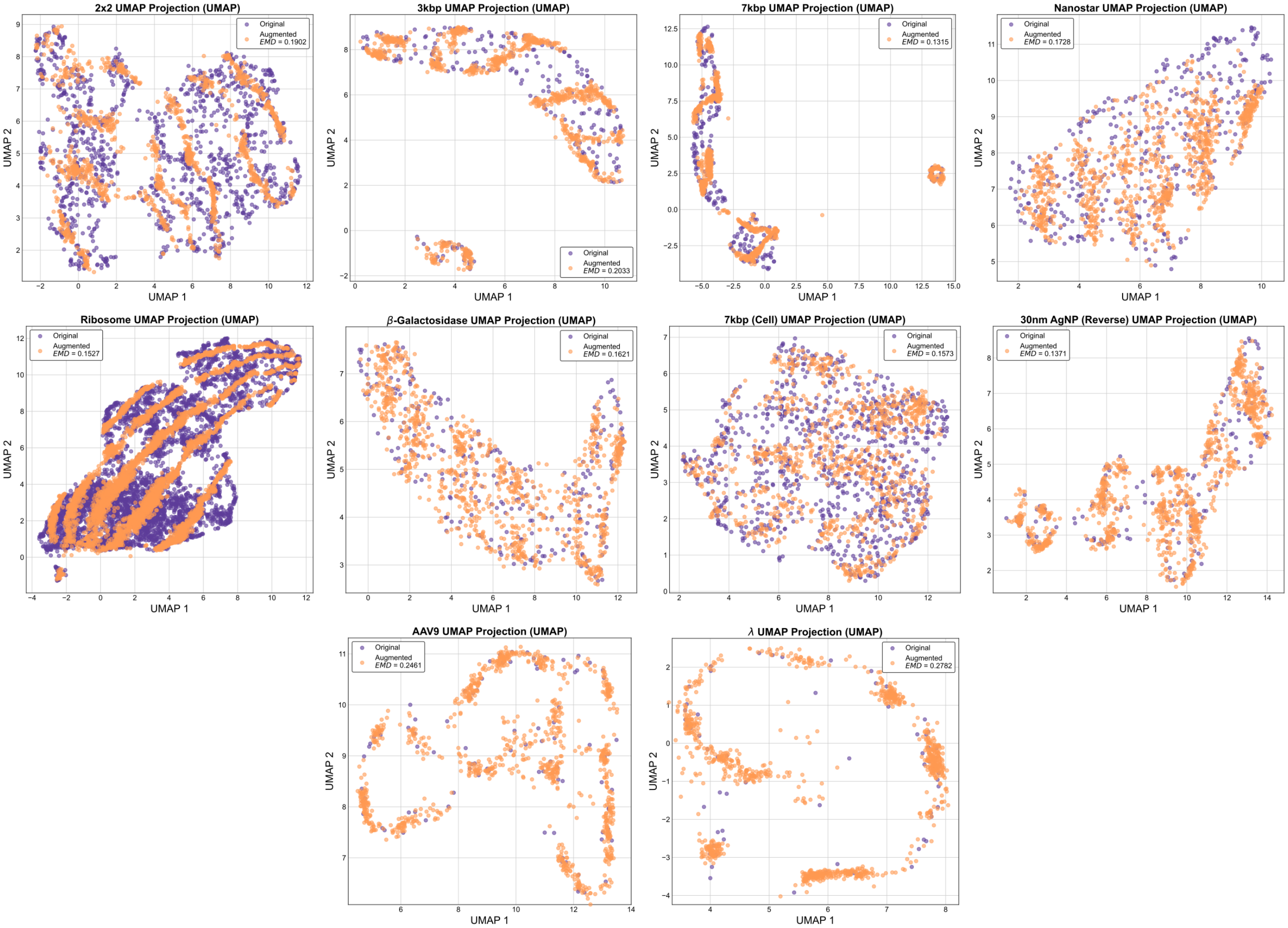


**Fig. S34. Two-dimensional UMAP projections of the real and augmented event populations for each trace. Methodology is provided in the Methods section of the supporting information.**

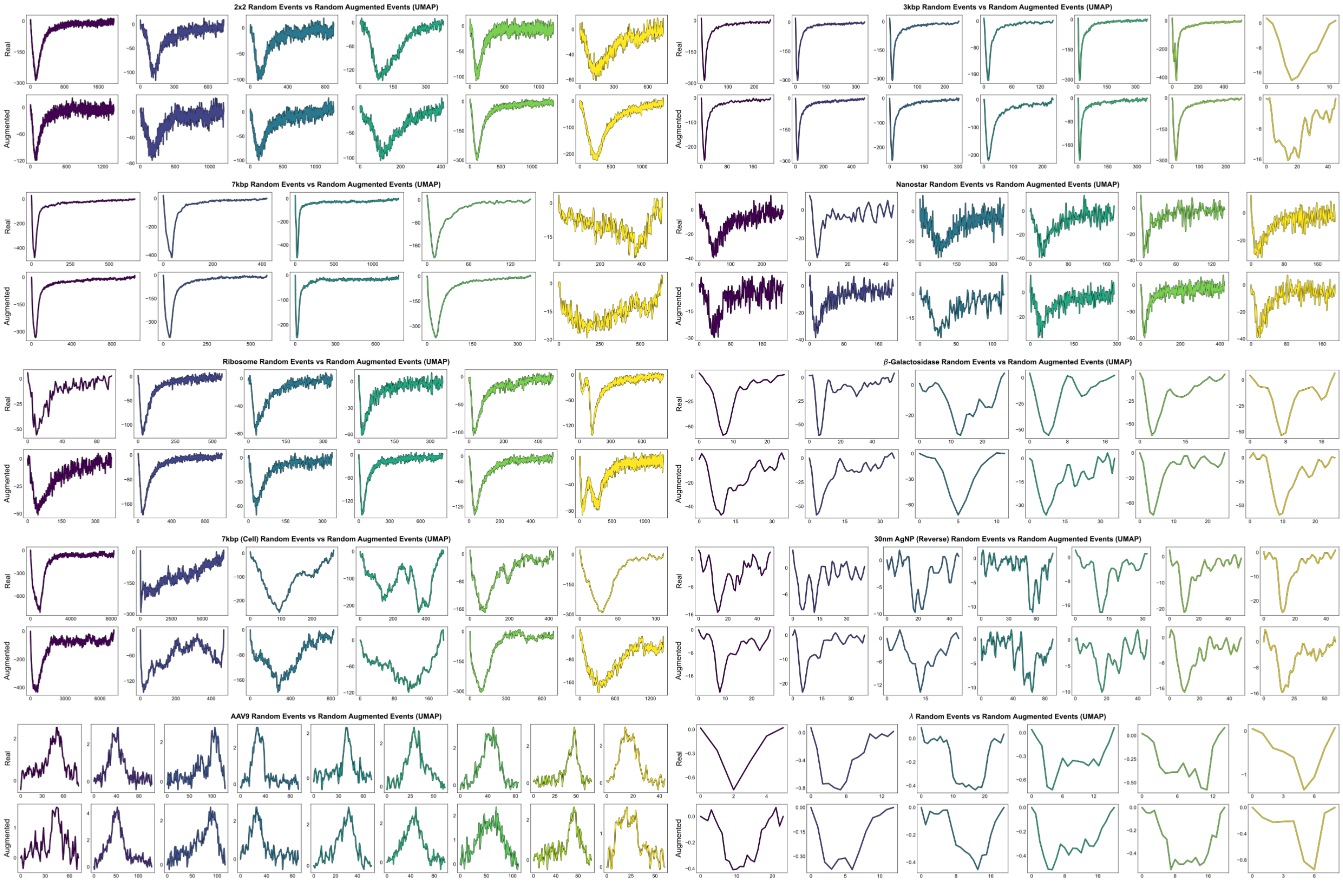


**Fig. S35. Randomly selected real and augmented events for each assigned cluster and trace, with reconstructed noise included. Methodology is provided in the Methods section of the supporting information.**

### V. Full-Trace Reconstruction and Augmentation

#### *V A. Evaluation of Reconstructed and Augmented Traces*

##### V A 1. Reconstruction and Augmentation Fidelity

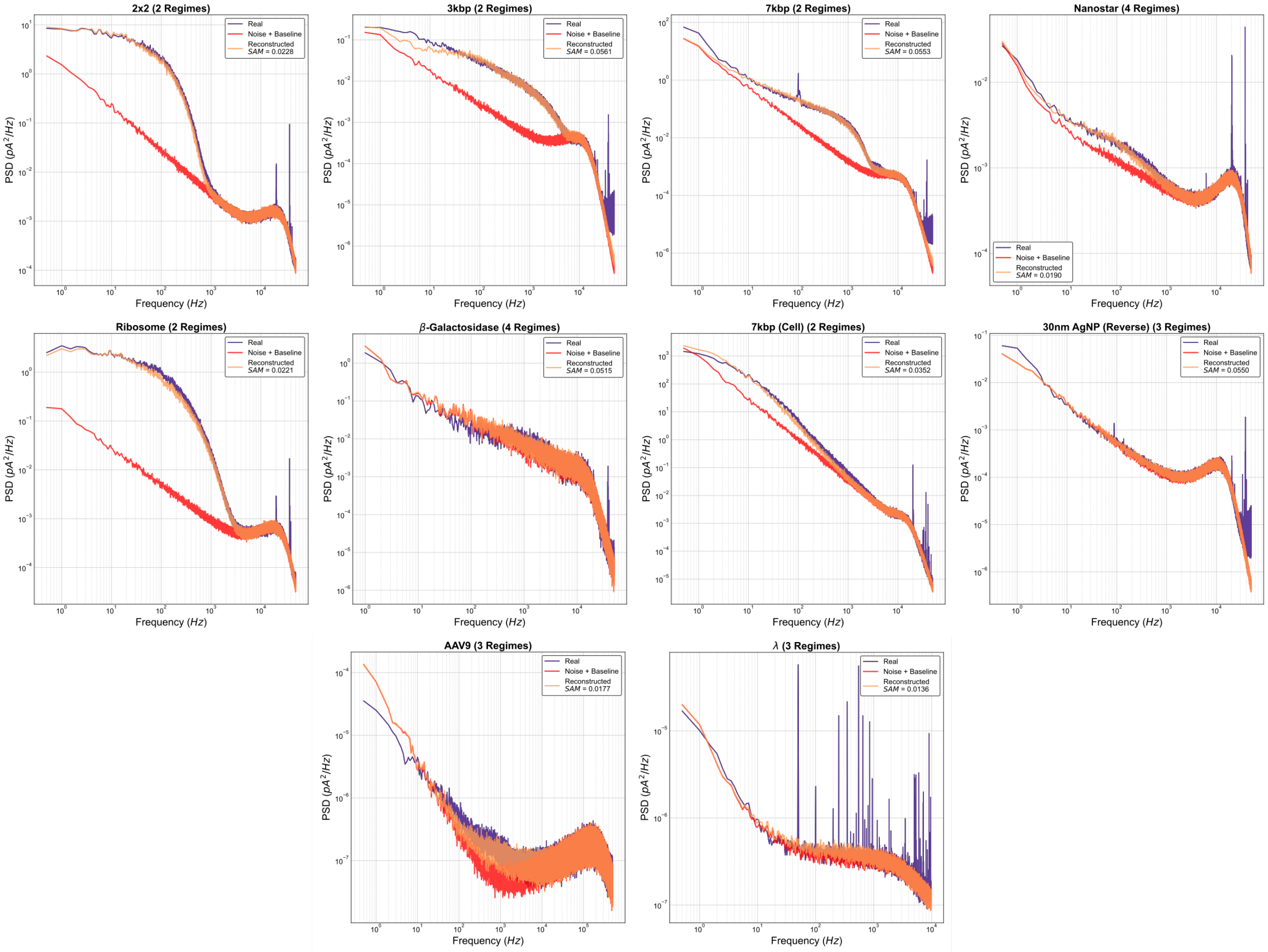


**Fig. S36. Power spectral density (PSD) for each trace with overlaid full-trace and event-free reconstruction results. Methodology is provided in the Methods section of the supporting information.**

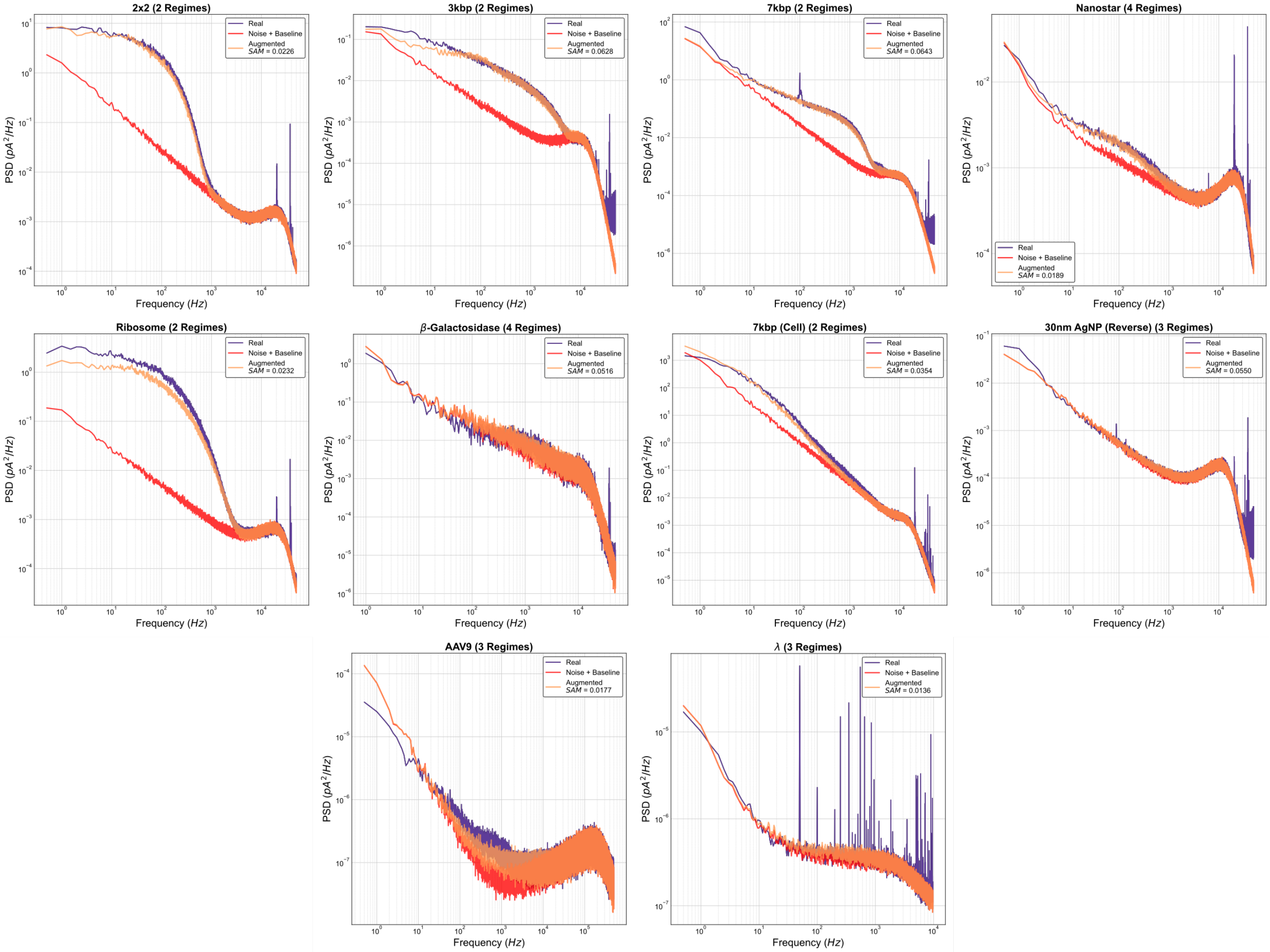


**Fig. S37. PSD for each trace with overlaid full-trace augmentation and event-free reconstruction results. Methodology is provided in the Methods section of the supporting information.**

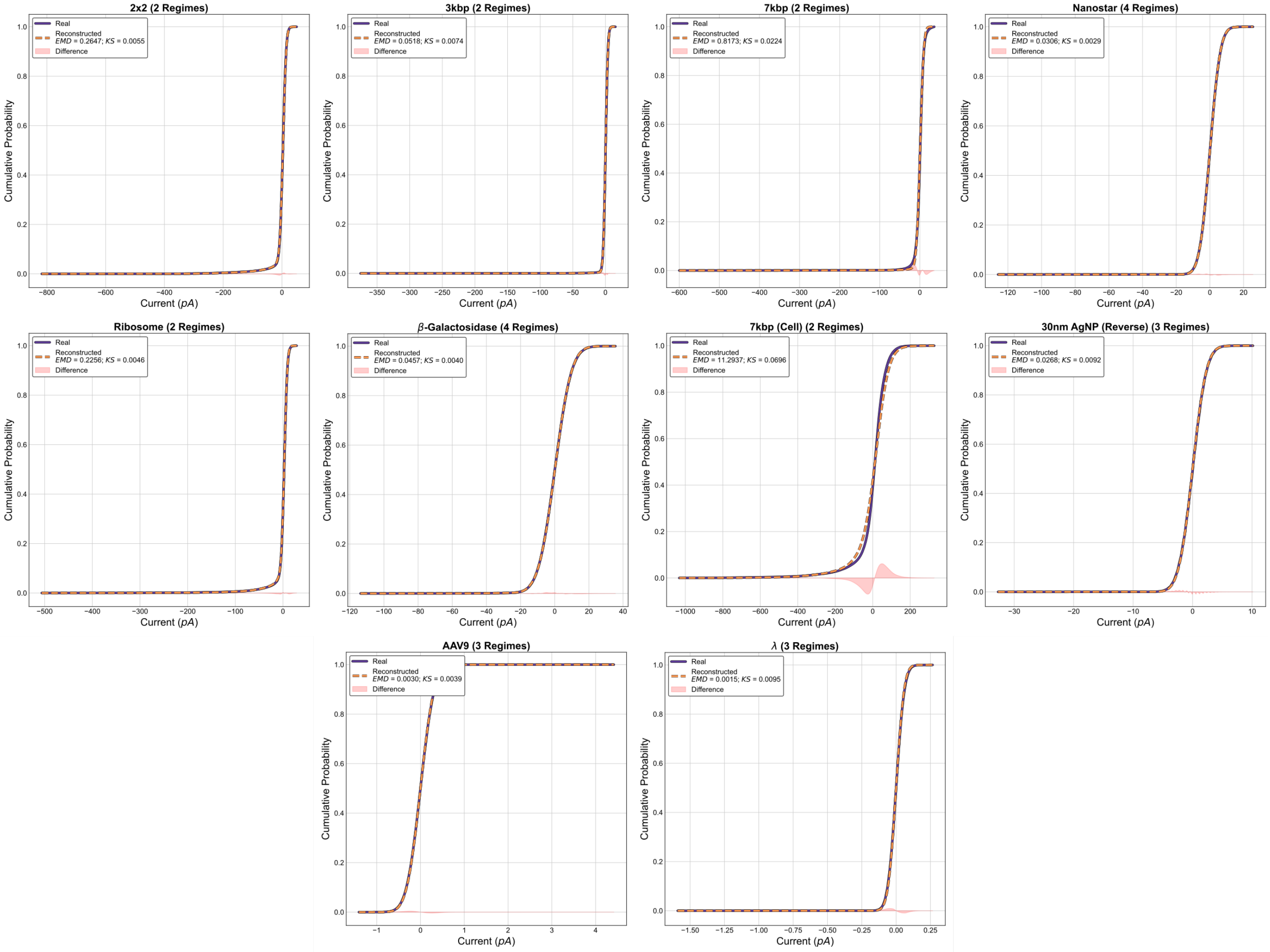



**Fig. S38. Cumulative distribution function (CDF) for each trace with overlaid full-trace reconstruction results. Methodology is provided in the Methods section of the supporting information.**

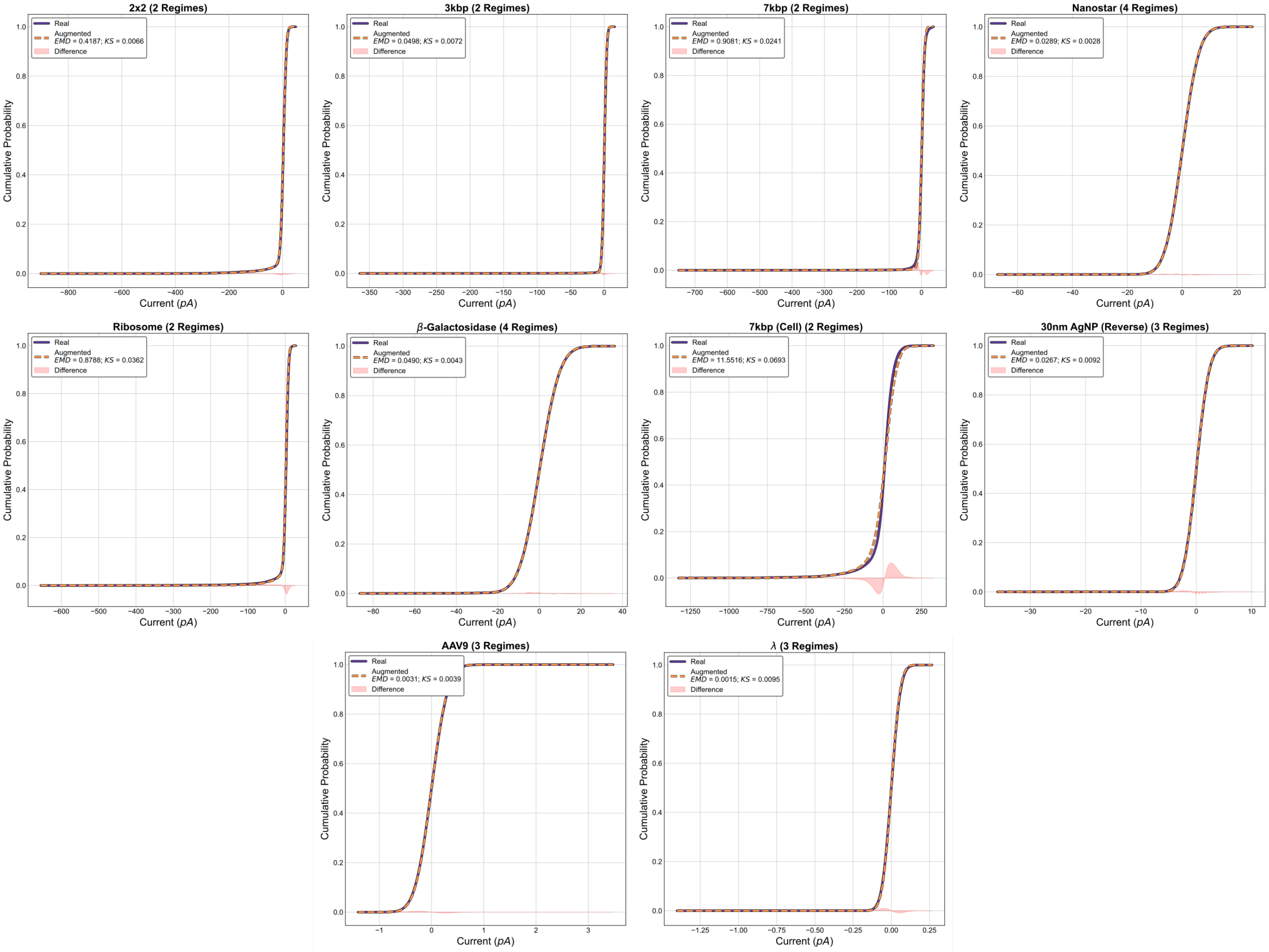


**Fig. S39. CDF for each trace with overlaid full-trace augmentation results. Methodology is provided in the Methods section of the supporting information.**

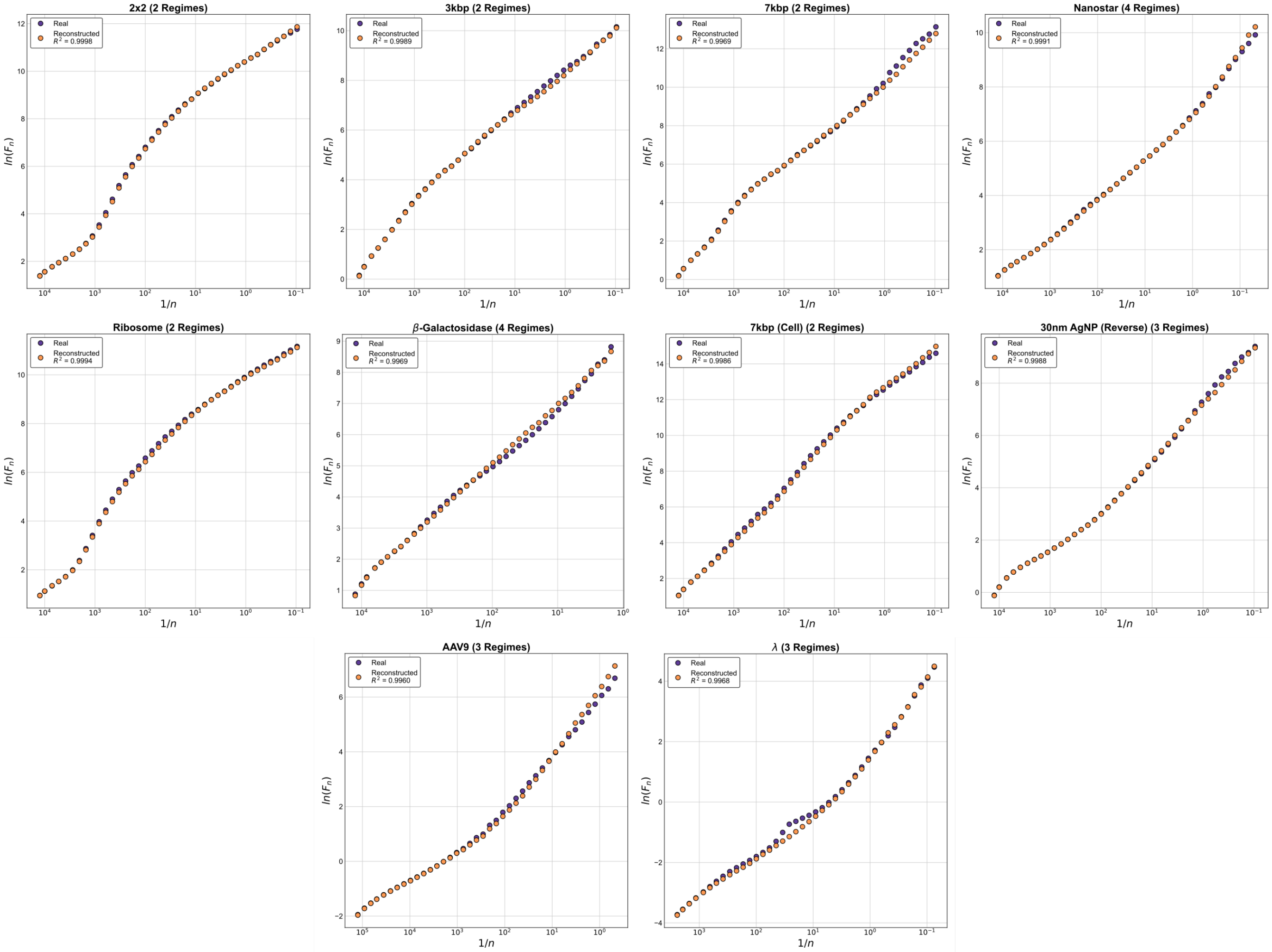


**Fig. S40. Detrended Fluctuation Analysis (DFA) for each trace with overlaid full-trace reconstruction results. Methodology is provided in the Methods section of the supporting information.**

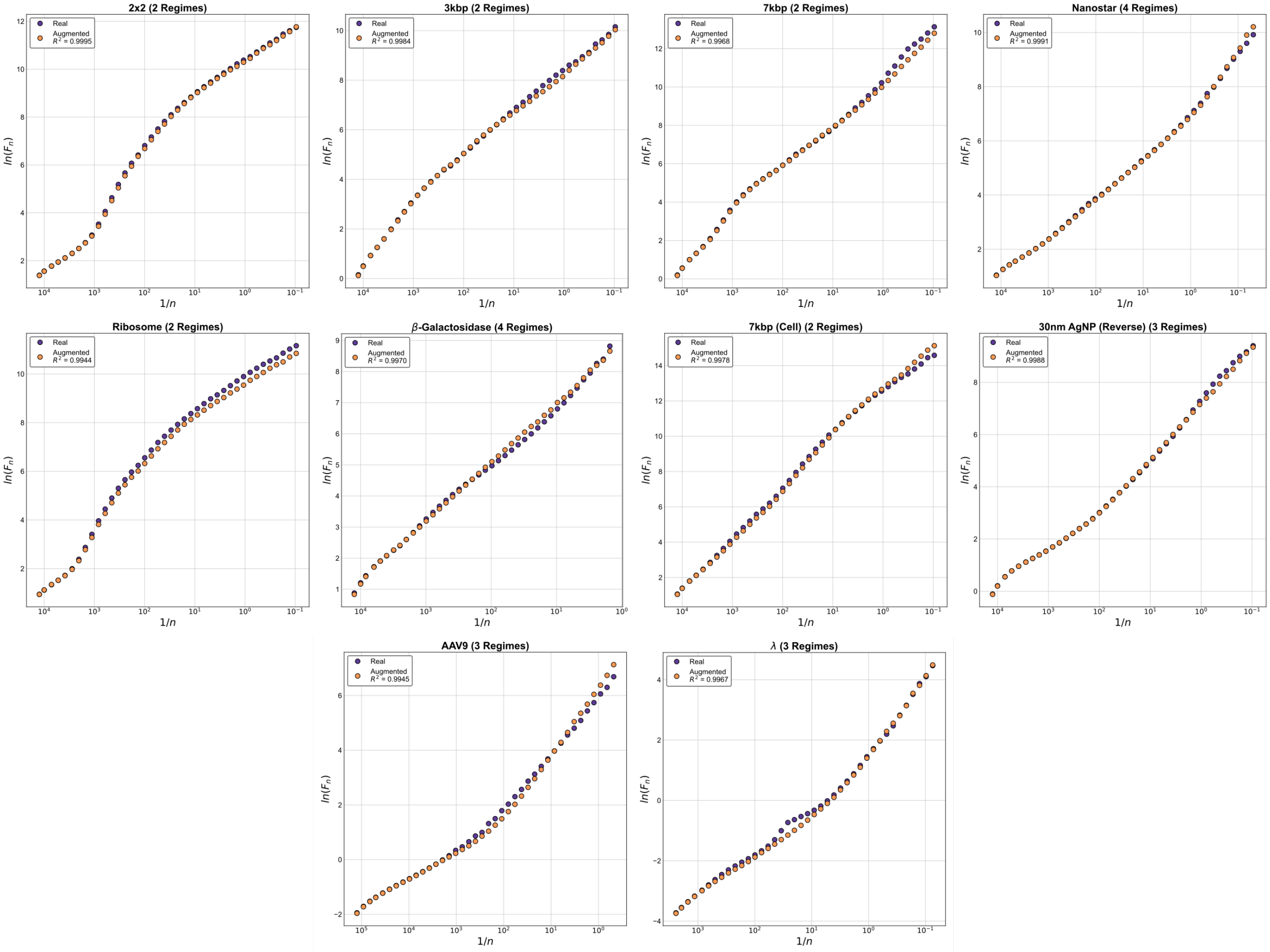


**Fig. S41. DFA for each trace with overlaid full-trace augmentation results. Methodology is provided in the Methods section of the supporting information.**

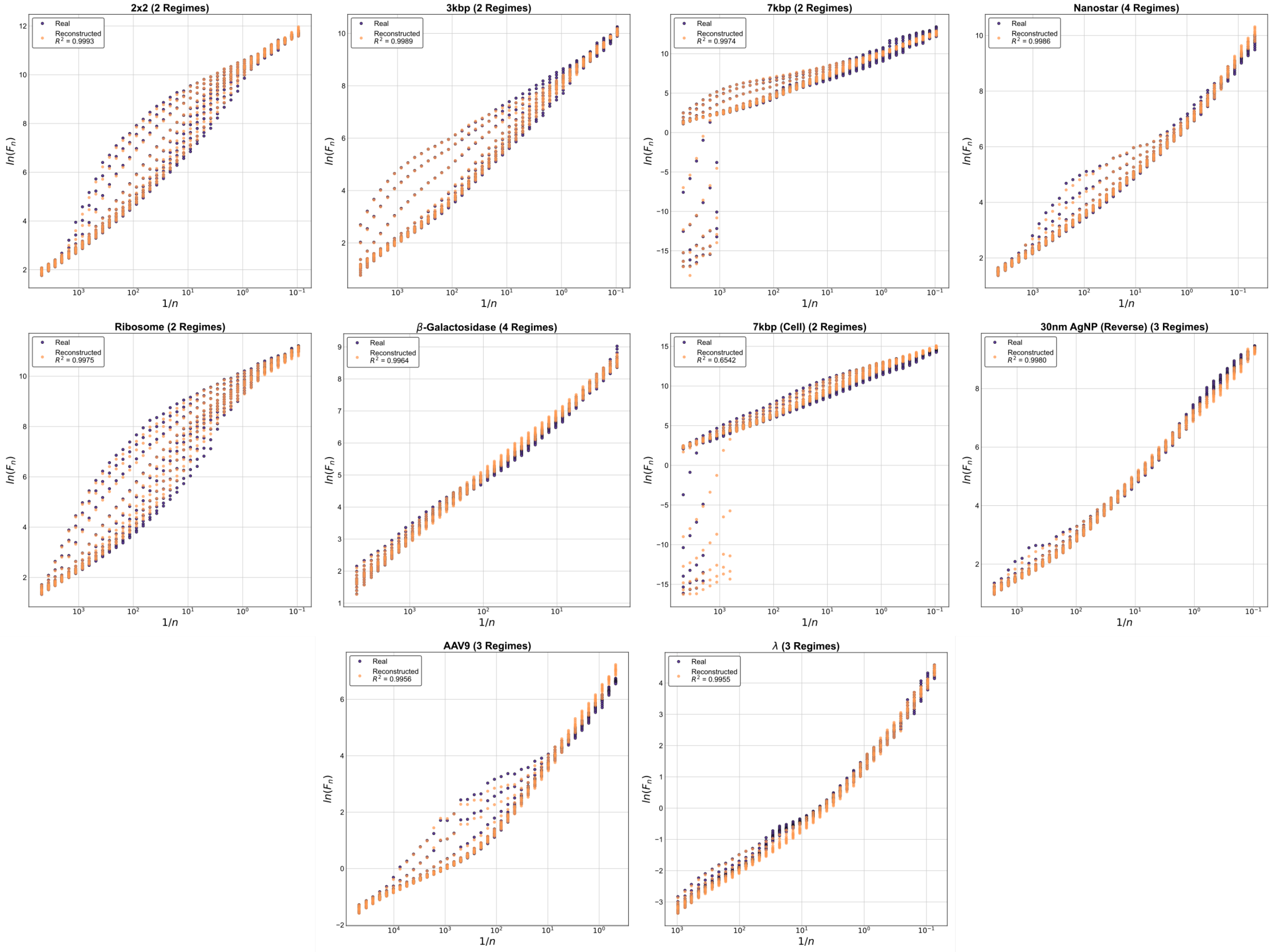


**Fig. S42. Multifractal Detrended Fluctuation Analysis (MF-DFA) for each trace with overlaid full-trace reconstruction results. Methodology is provided in the Methods section of the supporting information.**

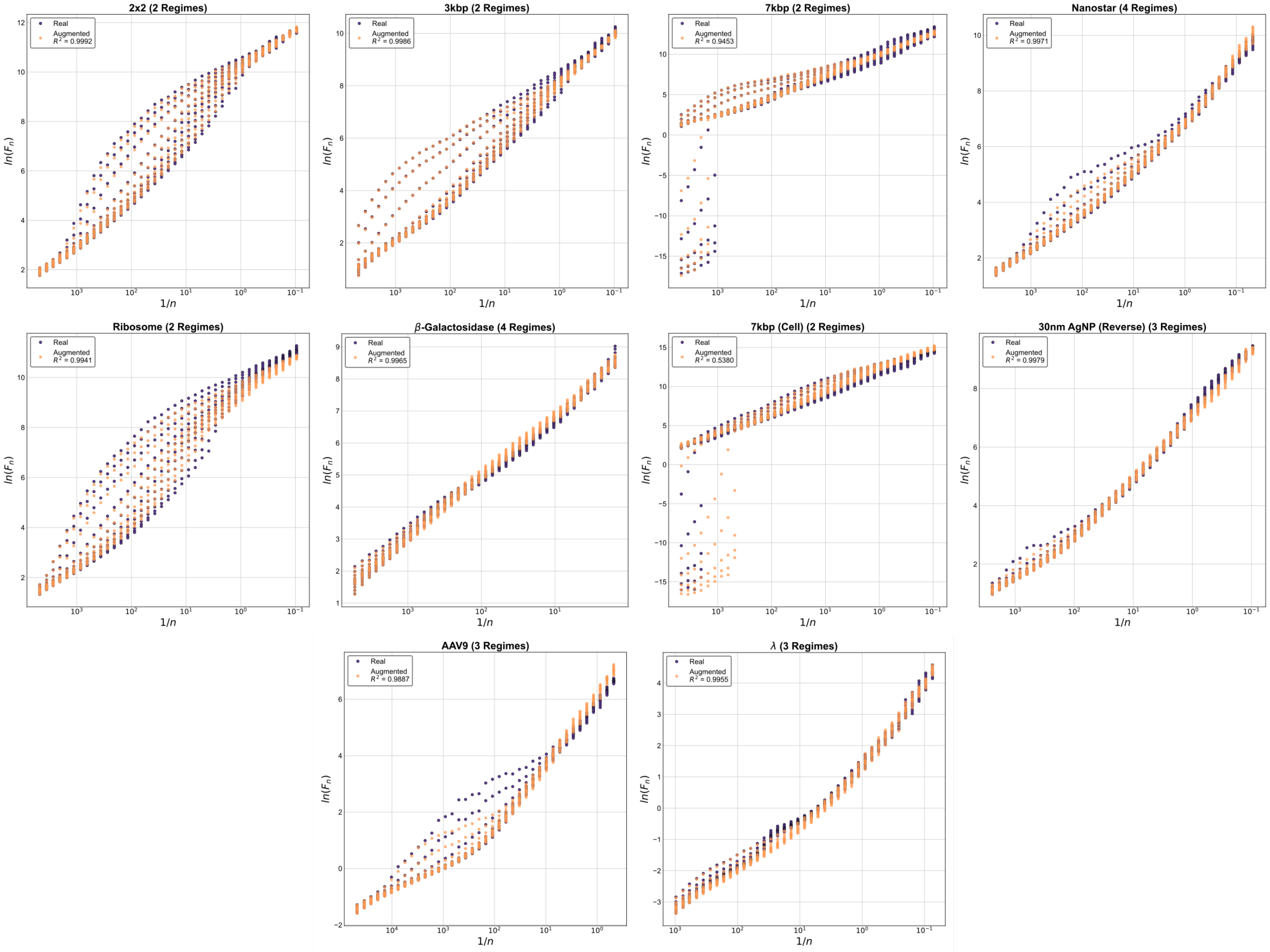


**Fig. S43. MF-DFA for each trace with overlaid full-trace augmentation results. Methodology is provided in the Methods section of the supporting information.**

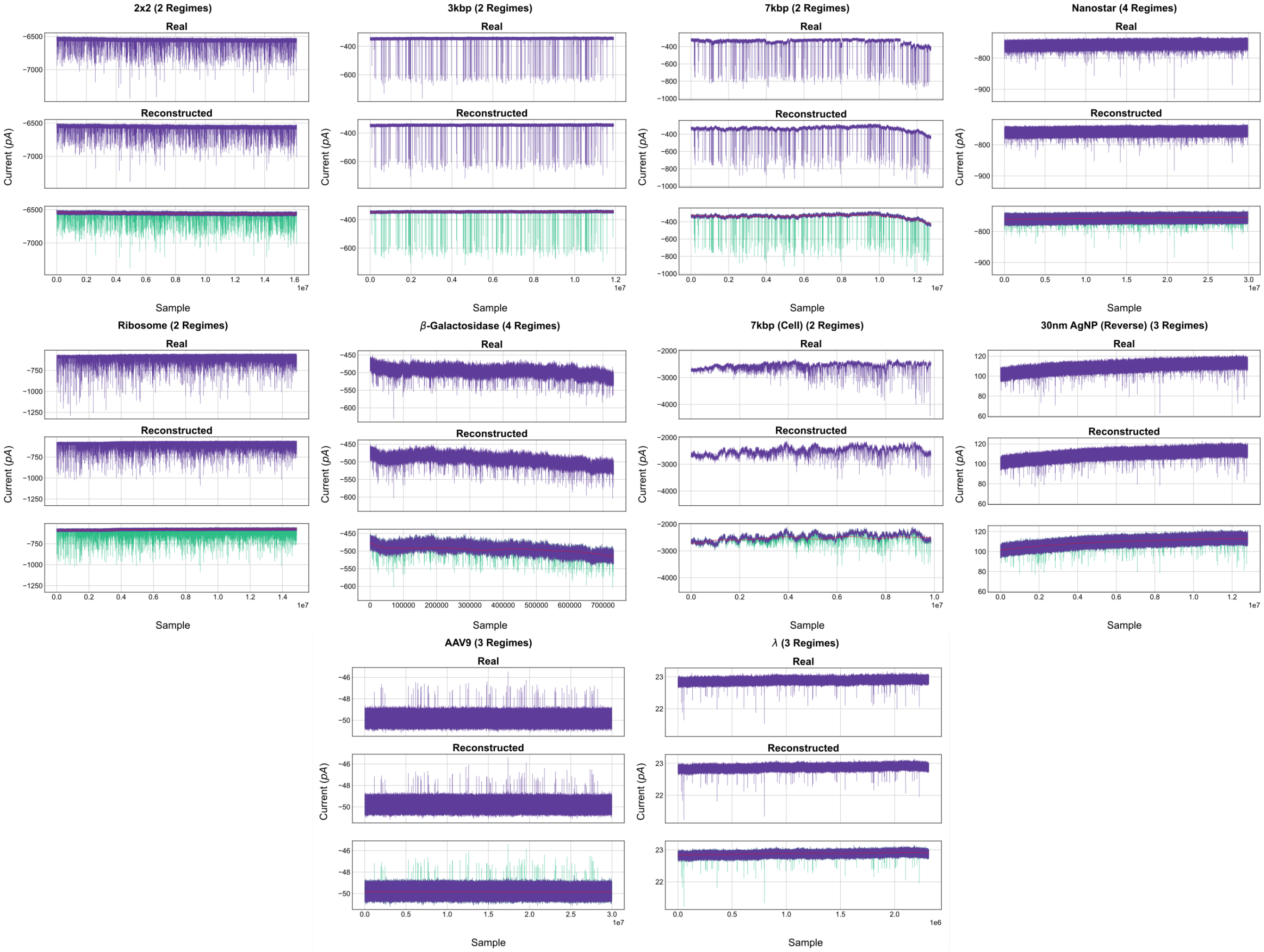


**Fig. S44. Time series for each trace and corresponding full-trace reconstruction results. For each trace, the third panel illustrates the separation of events, noise, and fitted baseline shown in the second panel. Methodology is provided in the Methods section of the supporting information.**

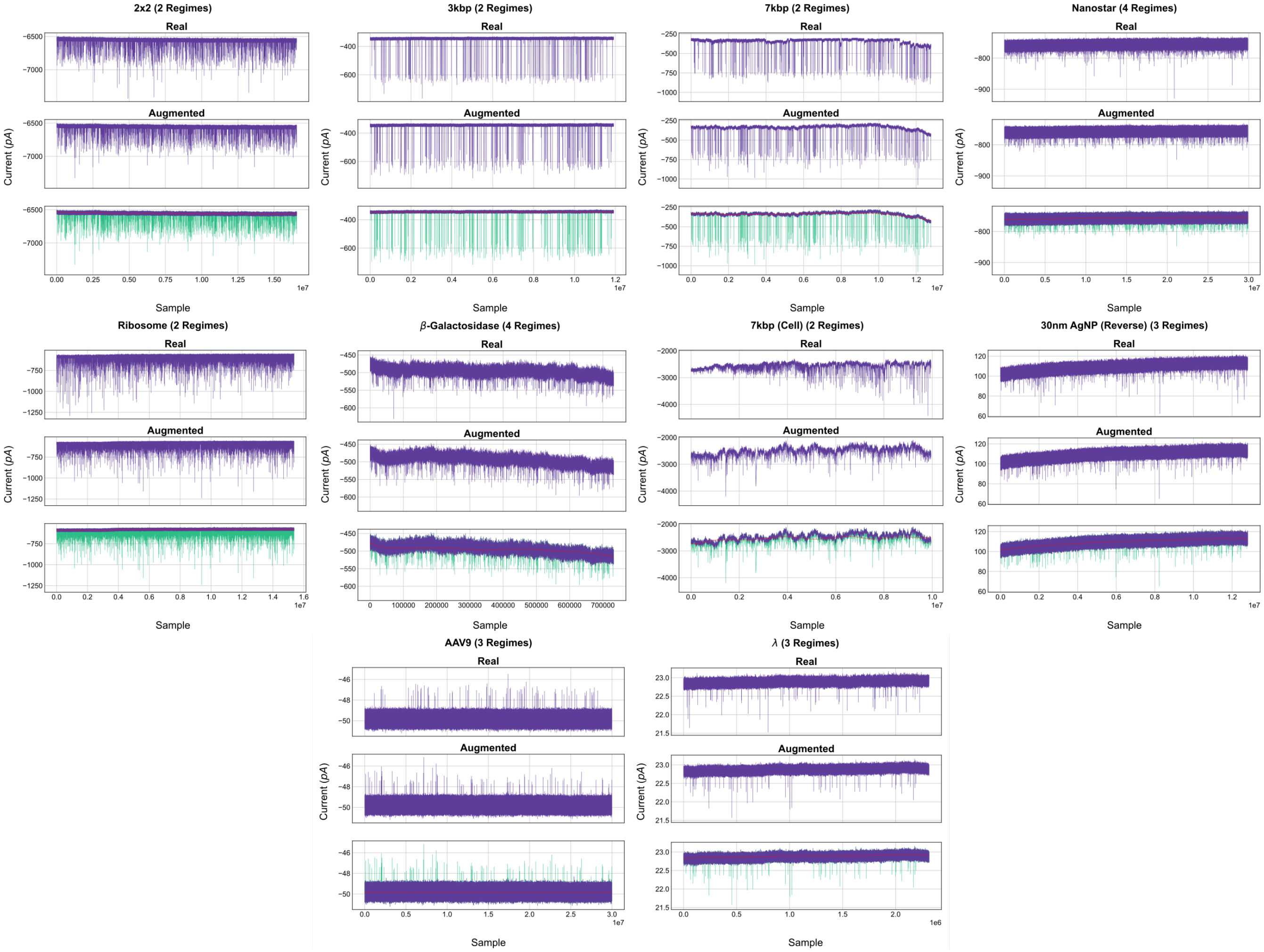



**Fig. S45. Time series for each trace and corresponding full-trace augmentation results. For each trace, the third panel illustrates the separation of events, noise, and fitted baseline shown in the second panel. Methodology is provided in the Methods section of the supporting information.**

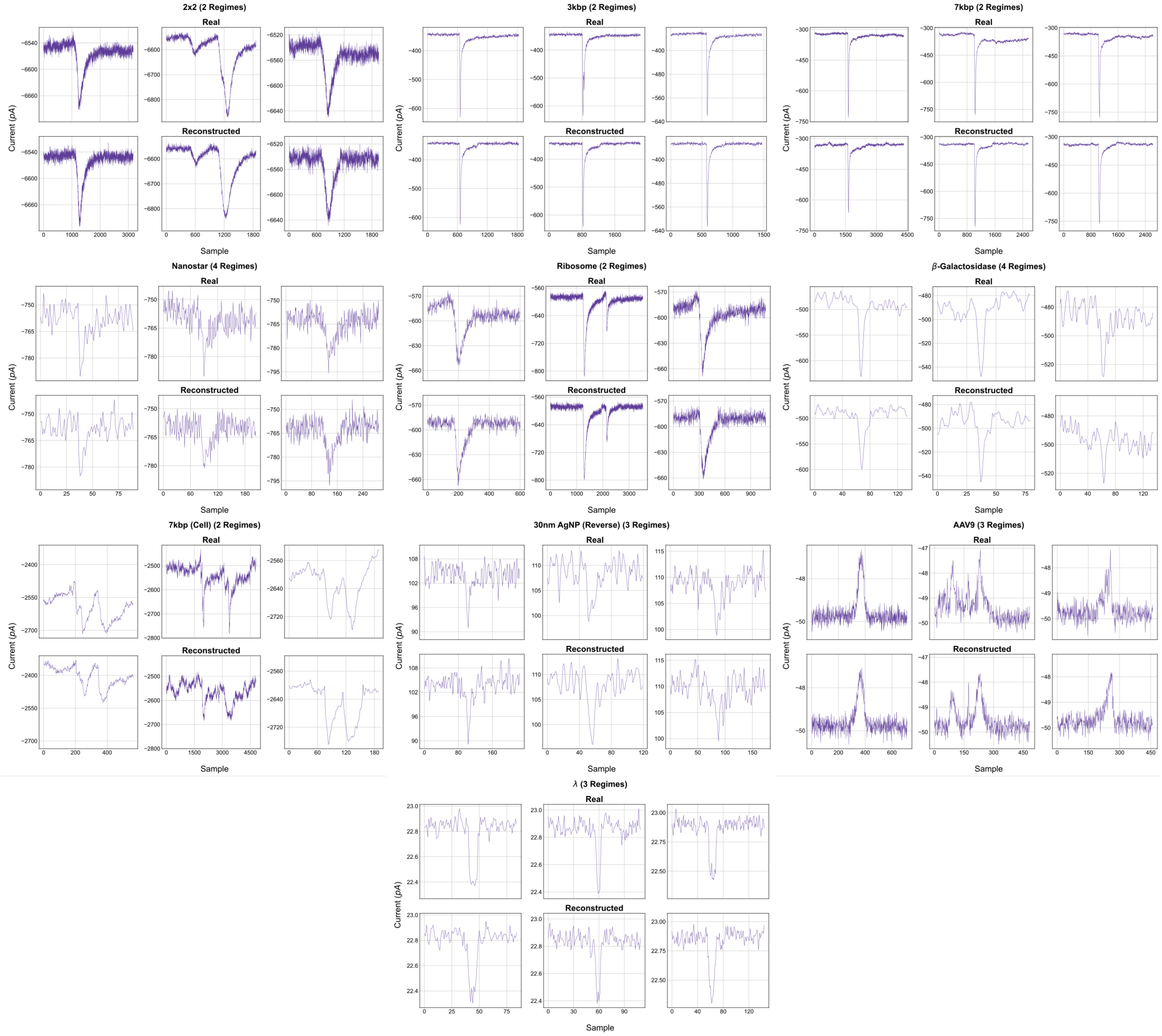


**Fig. S46. Time series for each trace and corresponding full-trace reconstruction results at random event locations. Methodology is provided in the Methods section of the supporting information.**

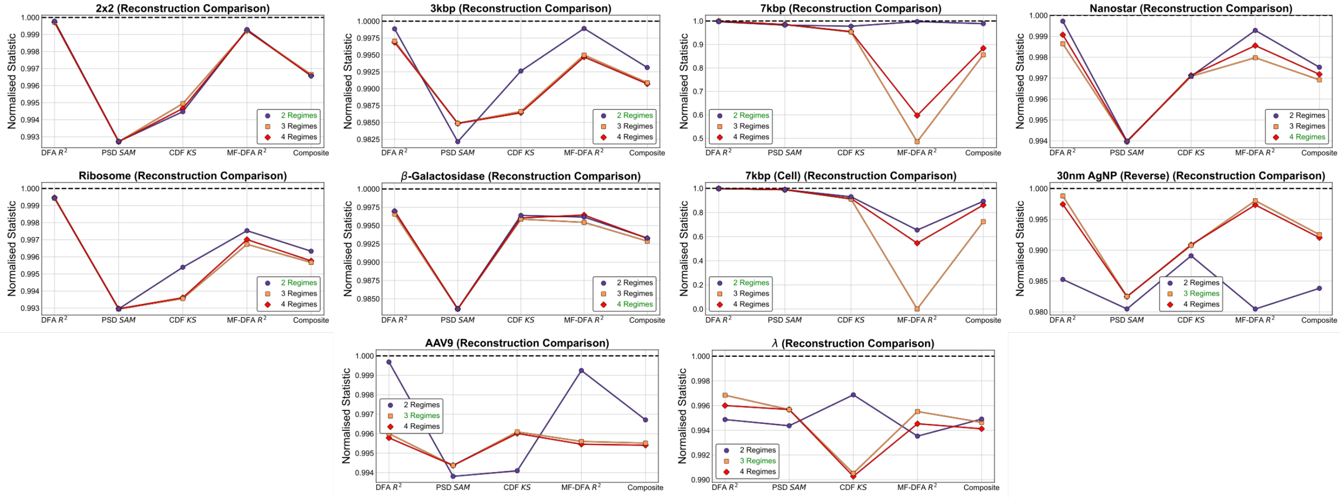


**Fig. S47. Normalised full-trace reconstruction statistics for the two, three, and four regime models for each trace. Methodology is provided in the Methods section of the supporting information.**

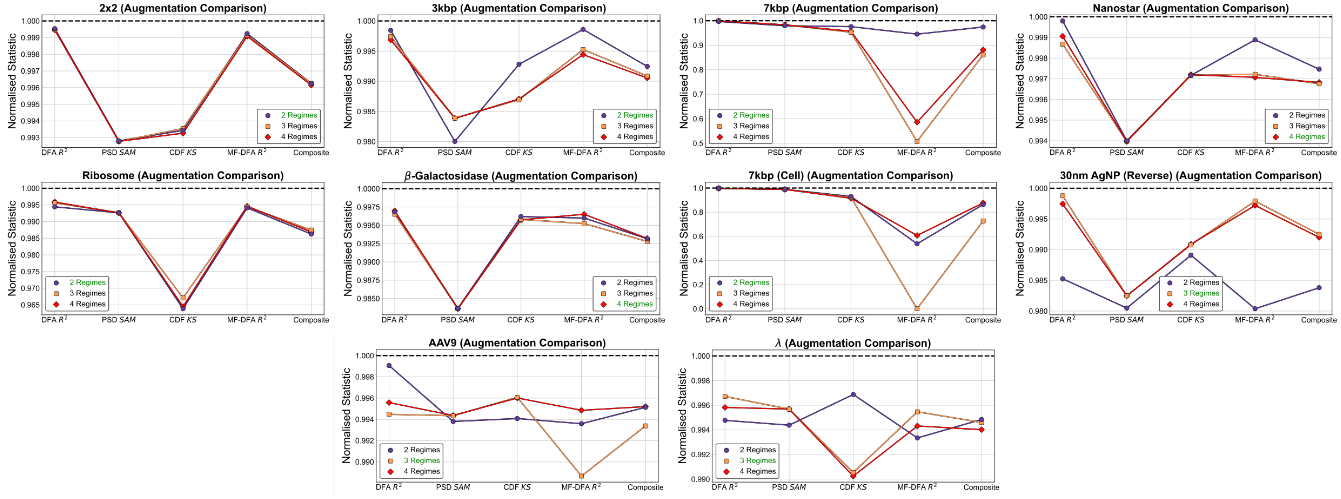


**Fig. S48. Normalised full-trace augmentation statistics for the two, three, and four regime models for each trace. Methodology is provided in the Methods section of the supporting information.**

### V A 2. Representation Efficiency

| Stage | Component | Parameters Stored | Data Type | Example | Storage (bits) |
|---|---|---|---|---|---|
| Trace and Acquisition | Trace length | 1 | uint32 | 12,000,000 samples | 32 |
| | Sampling rate | 1 | uint32 | 100 kHz | 32 |
| | Anti-aliasing (AA) filter order | 1 | uint8 | 4 | 8 |
| | AA filter cutoff | 1 | float64 | 20 kHz | 64 |
| | Event locations | $n_e$ | uint32 | 5,000 events | 160,000 |
| | Event areas | $n_e$ | float64 | 5,000 events | 320,000 |
| | Event durations | $n_e$ | uint32 | 5,000 events | 160,000 |
| Noise Reconstruction | Regime scaling exponents | $N$ | float64 | $N = 4$ | 256 |
| | Regime variances | $N$ | float64 | $N = 4$ | 256 |
| Event Reconstruction | Representative vectors | $kL$ | float64 | $k = 9, L = 2{,}000$ | 1,152,000 |
| | Latent-space Gaussian Mixture Model | $k + kD_U + kD_U^2$ | float64 | $k = 9, D_U = 10$ | 63,936 |
| | Event labels | $n_e$ | uint8 | 5,000 events | 40,000 |
| Event Augmentation | Global scaling-feature Dirichlet Process Gaussian Mixture Model (DP-GMM) | $K + KD_S + KD_S^2$ | float64 | $K = 50, D_S = 2$ | 22,400 |
| | Cluster-specific DP-GMMs | $k(K + KD_S + KD_S^2)$ | float64 | $k = 9, K = 50, D_S = 2$ | 201,600 |
| | | | | Total | 2,120,584 |
| | | | | Original Trace | 768,000,000 |
| | | | | Storage Reduction | 99.72% |

**Table SII. Storage reduction example for full-trace reconstruction and augmentation of a 12,000,000-sample trace with 5,000 events ($n_e$). Storage requirements are shown for a conservative worst-case: four fitted noise regimes ($N$), nine representative vectors ($k$), and maximum representative vector lengths of 2,000 samples ($L$). Here, $D_U$ denotes the ten Uniform Manifold Approximation and Projection components, $K$ denotes the number of Dirichlet Process Gaussian Mixture Model components, while $D_S$ denotes the two scaling-feature dimensions.**

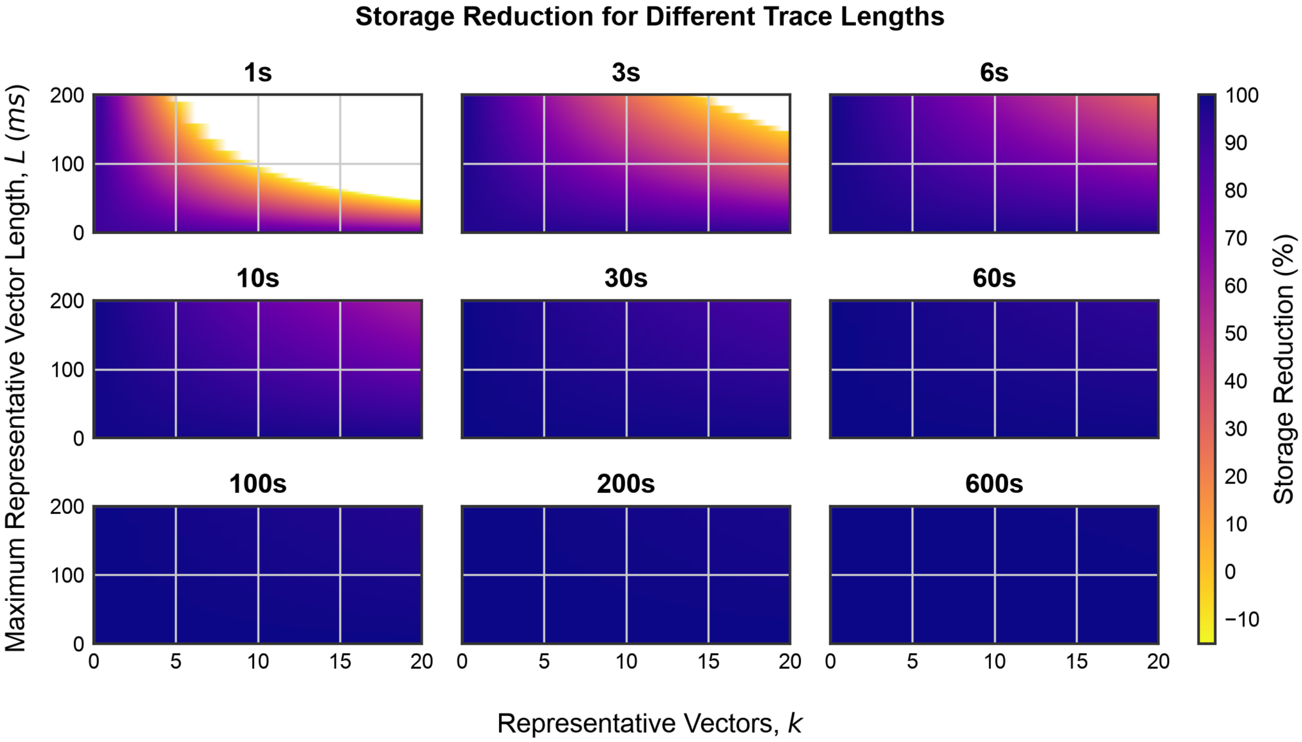


**Fig. S49. Storage reduction example for full-trace reconstruction and augmentation of traces with varying lengths, representative vector counts ($k$), and maximum representative vector lengths ($L$). Storage calculations and symbols follow those in Table SII, with 5,000 events assumed for each trace and temporal units calculated using a sampling rate of 100 kHz. Here, white denotes an invalid configuration.**
